# Virtual in-situ sequencing for 3D whole-tissue RNA mapping

**DOI:** 10.64898/2026.12.10.772882

**Authors:** Tianyi Chang, Minglu Sun, Yao Zhou, Yan Guan, Peng Fei, Chunhong Zheng, Yanyi Huang

## Abstract

Highly multiplexed RNA imaging in thick tissues typically requires repeated reagent exchange and reacquisition of the entire imaging volume, creating a major practical bottleneck for three-dimensional whole-tissue RNA mapping. Here we introduce VISMORE (virtual in situ sequencing multiplexed by optically triggered recoding), a strategy that decouples exponentially scalable molecular encoding from cyclic reagent exchange during readout. A single photocleavage step expands the per-channel encoding alphabet from two binary states to four signal states across two imaging acquisitions, yielding a theoretical capacity of 255 detectable barcodes with four fluorescence channels. By combining this fluidics-free readout and structure-preserving optical clearing, we reconstructed a three-dimensional atlas of the entire mouse hypothalamus. Spanning 3.5 × 2.3 × 2.4 mm, the atlas integrates spatial expression maps for 110 genes, three-dimensional soma morphology and microvascular architecture across approximately 1.6 million annotated cells. These measurements revealed regional differences in soma size and microvascular proximity within molecularly defined neuronal populations. In the lateral hypothalamus, melanin-concentrating hormone (MCH) neurons with and without detectable *Cartpt* transcripts were spatially intermingled but occupied distinct neuronal and glial neighborhoods. MCH neurons without detectable *Cartpt* showed greater proximity to oligodendrocytes and several neuronal populations including orexin neurons. VISMORE thus links molecular identity to local cellular and vascular organization within a three-dimensional whole-tissue context.

## Introduction

Biological function emerges from the three-dimensional organization of molecularly diverse cells within tissues. Understanding this organization requires mapping cellular identities while preserving the continuity of tissue architecture, from local cellular neighborhoods to intact structures. 3D whole-tissue molecular profiling provides this essential biological context, revealing how individual cells and their identities are organized within the whole tissue.

Despite rapid advances in spatial transcriptomics, mapping molecular identities across large three-dimensional tissue volumes remains challenging. Capture-based approaches^1–6^ generally rely on serial sectioning and computational reconstruction to recover the 3D relationship^7–10^, whereas probe-based imaging approaches can directly resolve molecular distributions within thick tissues^11–17^. Conventional fluidics-free fluorescence imaging approaches often have limited multiplexing capacity, even when fluorescence intensity is used alongside spectral information to distinguish targets^16,18–21^. Many highly multiplexed methods, including in situ sequencing (ISS)^22–33^ and multiplexed fluorescence in situ hybridization (FISH)^34–39^, expand this capacity through repeated rounds of reagent exchange and imaging. In thick tissues, however, each round requires slow reagent penetration and reacquisition of the entire imaging volume. Besides, repeated fluidic processing introduces tissue deformations that compromise molecular signal alignment across rounds. These burdens accumulate over prolonged experiments, making cyclic fluidic readout a practical bottleneck for highly multiplexed molecular profiling of large tissue volumes.

Here we developed VISMORE (Virtual In-situ Sequencing Multiplexed by Optically triggered REcoding), a strategy that decouples exponentially scalable molecular encoding from cyclic reagent exchange. Drawing on the combinatorial coding logic of ISS, VISMORE uses light-triggered fluorescence switching to encode molecular identities across two imaging acquisitions separated by a single photocleavage step. The signal in each fluorescence channel can remain dark, turn on, turn off or remain bright, providing four distinguishable states across the two images. The coding capacity therefore scales exponentially with the number of fluorescence channels, yielding a theoretical capacity of 255 detectable barcodes with four channels. No reagent exchange is required between the two acquisitions, enabling highly multiplexed, fluidics-free volumetric readout in thick tissues using conventional fluorescence microscopes.

We applied VISMORE to construct a three-dimensional atlas of the entire mouse hypothalamus. Reconstructed from 20 consecutive 120-µm coronal slices, the atlas spans approximately 3.5 × 2.3 × 2.4 mm and integrates spatial expression maps for 110 genes, three-dimensional soma morphology and high-resolution microvascular architecture. These measurements revealed differences in soma size and microvascular proximity among molecularly defined neuronal populations. Three-dimensional spatial neighborhood analysis further resolved 228 cellular niches across 65 hypothalamic subregions. In the lateral hypothalamus, melanin-concentrating hormone neurons with and without detectable *Cartpt* transcripts were largely intermingled but differed in the neuronal and glial composition of their local neighborhoods.

## Results

### Light-triggered fluorescence switching enables four-state encoding

VISMORE images the same fluorescence channels before (Image 1) and after (Image 2) a single photocleavage step (Fig. 1A). In each image, the signal in a channel is scored as dark (0) or bright (1). The paired measurements yield four states per channel (00, 01, 10, and 11). These states are embedded through different chemical modifications of the decoding probes.

**Figure 1.**
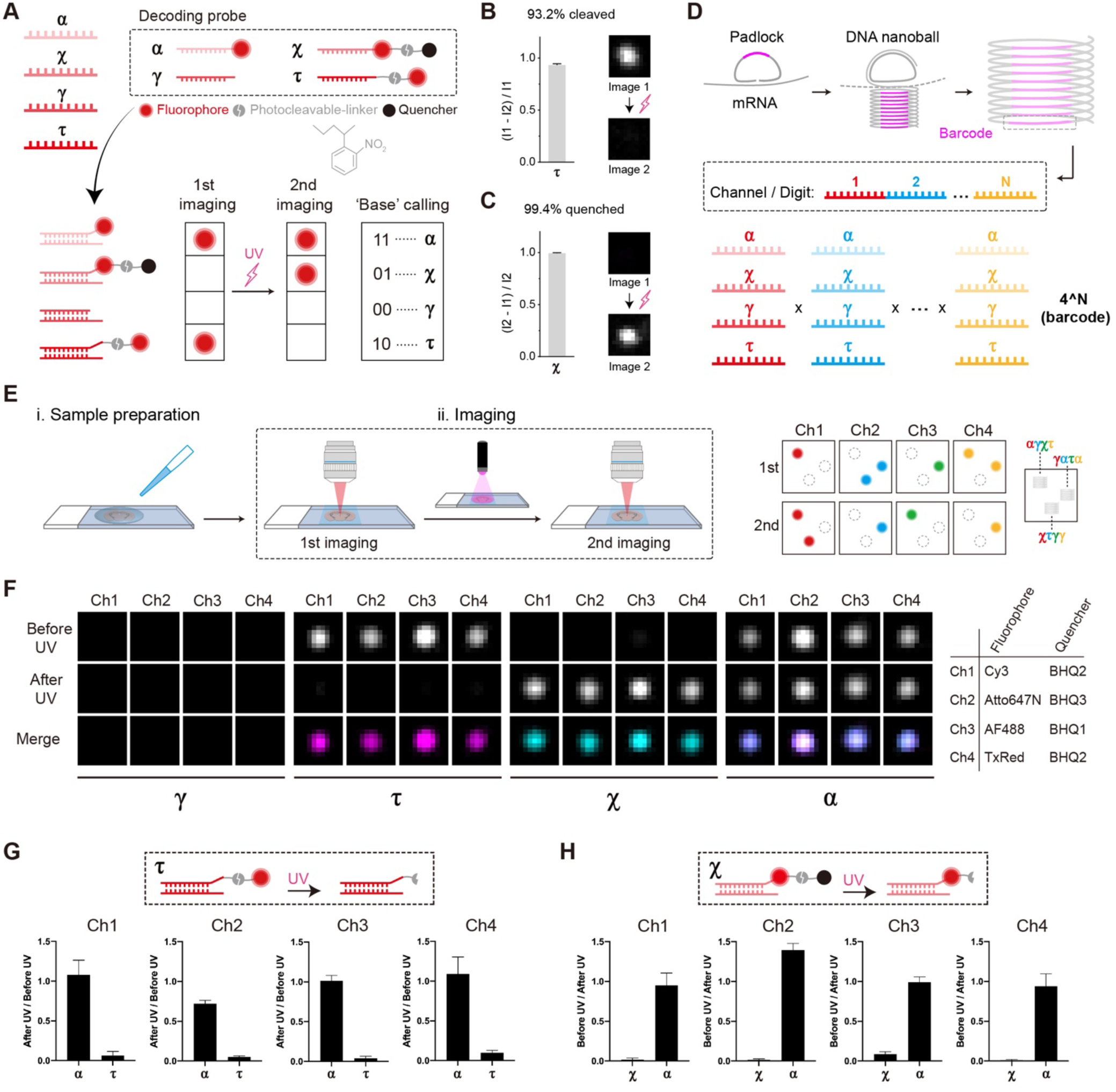
VISMORE encoding principle. **(A)** Four-state discrimination in one channel. Each decoding probe type corresponds to one encoding state: α (fluorophore directly attached; fluorescent before and after Photo-cleavage, 11), χ (fluorophore quenched via a photocleavable linker; fluorescent only after Photo-cleavage, 01), γ (unmodified; non-fluorescent, 00) and τ (fluorophore attached via a photocleavable linker; fluorescent only before Photo-cleavage, 10). (**B, C**) Quantification of *τ* photocleavage (**B**) and *χ* quenching efficiency (**C**, normalized to the post-cleavage state). Photocleavage removed 93.2% of the *τ* signal (*n* = 3,431 puncta), and *χ* was quenched to background before cleavage (99.4%; *n* = 7,668 puncta). Data are shown as median with interquartile range (*I*_1_, pre-cleavage; *I*_2_, post-cleavage). **(D)** Rolling circle amplification (RCA) of padlock probes generates DNA nanoballs. The barcode region comprises N segments, one per channel, each encoding one of four states (α, χ, γ or τ), yielding up to 4^N-1 barcodes. **(E)** VISMORE workflow. i. Sample preparation: padlock hybridization, ligation and RCA. ii. Imaging: Image 1 is acquired, followed by photocleavage and acquisition of Image 2. Right, example two-acquisition images of different barcodes, decoded into state strings (e.g., αγχτ). **(F)** Images of single state on amplicons (γ, τ, χ, α) in four channels before and after photocleavage, with merged images. Fluorophore/quencher pairs are listed on the right. **(G, H)** Quantification of photocleavage for τ (**G**, After/Before) and χ (**H**, Before/After) probes in each channel, with α as control. Bars show the mean ± s.d. of fluorescence intensity ratios across individual puncta within a single field of view for each channel.

A stably attached fluorophore produces signal at the target in both images (11). A fluorophore attached through a photocleavable linker produces signal in Image 1 but is released upon photocleavage, removing the localized signal in Image 2 (10). A probe with a stably attached fluorophore and a quencher attached through a photocleavable linker is initially dark; photocleavage releases the quencher and restores fluorescence in Image 2 (01). An unlabeled decoding probe produces no signal in either image (00). We denoted these states as **α** (11), **τ** (10), **χ** (01) and **γ** (00). Quantitative measurement showed that photocleavage removed 93.2% of the τ signal (near-background after cleavage), and that χ probes were quenched to background before cleavage (99.4% quenching relative to the post-cleavage state) (Fig. 1, B-C). Suitable fluorophore–quencher combinations enable each fluorescence channel to encode all four states.

Padlock probe-mediated rolling circle amplification (RCA) generated DNA amplicons carrying barcodes associated with the target RNA molecules (Fig. 1D). This approach converts the identity of each RNA molecule into high-copy-number barcode information. We decoded each barcode from the combination of states across fluorescence channels, written as a string of **α-χ-γ-τ** states (analogous to sequencing the DNA barcodes ‘A-C-G-T’ in situ, Fig. S1). By distinguishing four states per fluorescence channel, VISMORE expands the theoretical barcode capacity to 4*^n^* − 1 across *n* independently encoded channels, compared with 2*^n^* − 1 for single-acquisition binary barcoding. Both counts exclude the all-dark pattern (**γγγγ**). With four channels, this increases the theoretical capacity from 15 to 255 (Fig. 1, D-E).

We experimentally verified all four fluorescence states in each of the four channels in paired images acquired before and after photocleavage (Fig. 1F-H, Fig. S2-3). Under the four-channel configuration, we used Cy3-BHQ2, Atto647N-BHQ3, AF488-BHQ1 and TxRed-BHQ2 as fluorophore–quencher pairs, matching the commonly used fluorescence excitation/emission wavelength pairs 540/575, 647/680, 488/525, and 594/625 nm. We achieved uniform photocleavage with short-term UV irradiation (365nm, 1000 mW/cm^2^, 20 s) across the entire tissue section (Fig. S4). The encoded states in different channels within amplified products were orthogonal, with negligible cross-talk or interference between adjacent channels (Fig. S5).

### Fluidics-free spatial RNA profiling of over 100 genes in mouse brain sections

To evaluate its performance in tissue, we applied VISMORE to coronal sections of fresh-frozen mouse brain using a 119-gene panel targeting major cell types and their subtypes (Fig. 2A). The two dimensional submicron-resolution images were acquired through a standard four-channel widefield fluorescence microscope without reagent handling during readout. Fluorescence spots in all 4-channel images, before and after photocleavage, were extracted and decoded to match against the predefined codebook for gene calling (Fig. 2A, Fig. S6). In total, we detected 9,116,080 transcripts across the section (Fig 2B, Fig. S7). Decoding accuracy was validated by low false-detection levels for regionally absent hypothalamic genes used as internal negative controls (0.26%–0.37% of total transcripts; Fig. S8) and single-cell mutual exclusivity between abundant neuronal and glial markers at the minimum Hamming distance (Fig. S9). Profiling shared genes with shuffled barcodes across different panels further confirmed high concordance without barcode-specific bias (Pearson’s r = 0.91; Fig. S10). Relative detection sensitivity was 22.5% in the comparison with the single-molecule detection method RNAscope (Fig. S11). The spatial expression patterns of the genes examined were consistent with the reference maps from Allen Brain Atlas (ABA) (Fig. S12) and other existing spatial RNA-detection methods^16,30^.

**Figure 2.**
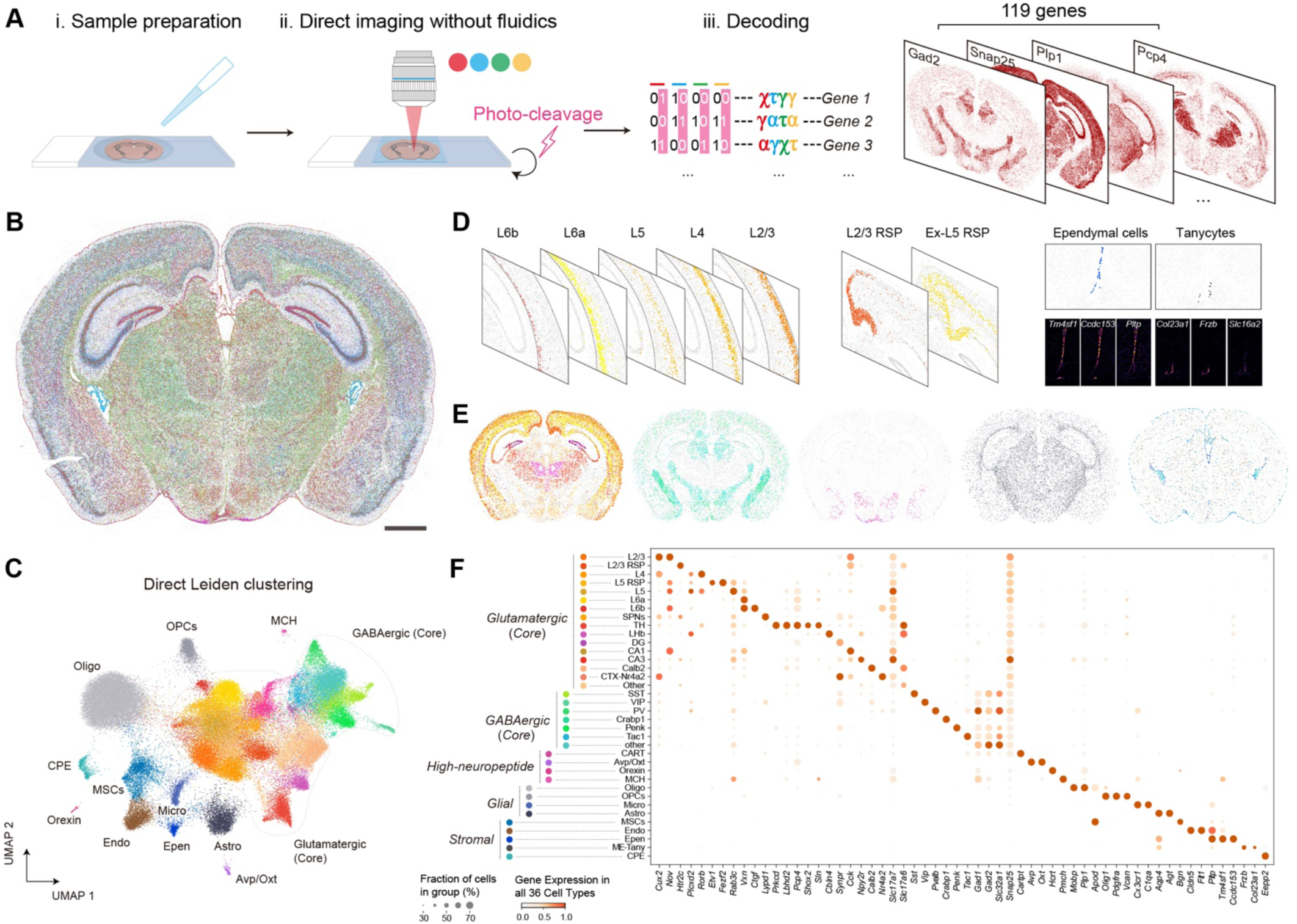
Fluidics-free, 119-plex spatial profiling of a mouse brain section using VISMORE. **(A)** Workflow and decoding. A fresh-frozen coronal mouse brain section is imaged on a four-channel widefield fluorescence microscope before and after photocleavage, without fluidics. Two-acquisition, four-channel signals of each spot are converted into a state string and matched to the codebook to call genes. **(B)** Spatial map of all decoded transcripts, colored by gene. Scale bar, 1 mm. **(C)** UMAP of cells after a single round of Leiden clustering, annotated by cell type. Colors correspond to those from (D) to (F). **(D)** Spatial distributions of selected cell types. Left, excitatory neurons of cortical layers L2/3 to L6b. Middle, retrosplenial cortex (RSP) neurons (L2/3 RSP and Ex-L5 RSP). Right, ependymal cells and tanycytes lining the third ventricle, with raw images of their marker genes expression(*Tm4sf1*, *Ccdc153*, *Pltp* for ependymal cells; *Col23a1*, *Frzb*, *Slc16a2* for tanycytes). **(E)** Spatial distributions of the five major cell classes: glutamatergic neurons, GABAergic neurons, high-neuropeptide neurons, glial cells and stromal cells. Colors correspond to those in (C) and (F). **(F)** Dot plot of marker gene expression across the 36 cell types. Dot size indicates the fraction of cells expressing the gene within each group, and color indicates expression level.

We next assessed whether VISMORE could resolve cell types and their spatial organization. After cell segmentation with Cellpose (Fig. S13), we assigned RNA spots to individual cells to construct a cell-by-gene expression matrix and performed a single round of Leiden clustering, without hierarchical sub-clustering (Fig. 2C). We annotated 94,381 cells across 36 cell types spanning five major classes: glutamatergic neurons, GABAergic neurons, high-neuropeptide neurons, glial cells, and stromal cells (Fig. 2C-E, Fig. S14-15). The annotated populations corresponded to previously described single-cell populations (Fig S16). Their locations recapitulated known anatomical features, including the cortical lamination (L2/3 to L6b), the retrosplenial cortex (RSP), and the sparse ependymal cells and tanycytes lining the ventricle (Fig 2D). Each cell type was defined by specific marker genes (Fig 2F), indicating the high quality of the data. Together, these results validate the VISMORE encoding strategy for highly multiplexed, fluidics-free RNA readout and spatial cell-type mapping in tissue.

### 3D whole-tissue spatial atlas reconstruction pipeline

In situ gene profiling of intact whole-mount tissues has long been a goal of spatial biology. Because of limited penetration depth of reagents and working distance of microscope objective, a single assay typically covers only ∼100–200 μm of tissue depth^12,16,17^. Unlike cyclic imaging methods, which typically use hydrogel embedding to enable repeated diffusion, VISMORE reads over a hundred genes without cyclic reagent exchange, allowing it to work with all optical clearing approaches, especially CUBIC-based hydrogel-free delipidation and refractive index matching^40,41^. Omitting hydrogel infiltration and polymerization can preserve the structural features in tissue, and these features can facilitate the alignment of adjacent thick slices^42,43^.

Importantly, the cleared tissue retained open vascular lumens. The DAPI channel provided nuclear contrast and revealed low-signal regions with vascular morphology. We used these regions to delineate putative microvessel lumens without additional labeling (Fig. 3A; Fig. S17). We combined this natural negative contrast with the positive DAPI signal of nuclei in a “positive-negative staining” scheme, obtaining cellular landmarks and high-resolution microvascular information from the same channel alongside the VISMORE RNA readout.

**Figure 3.**
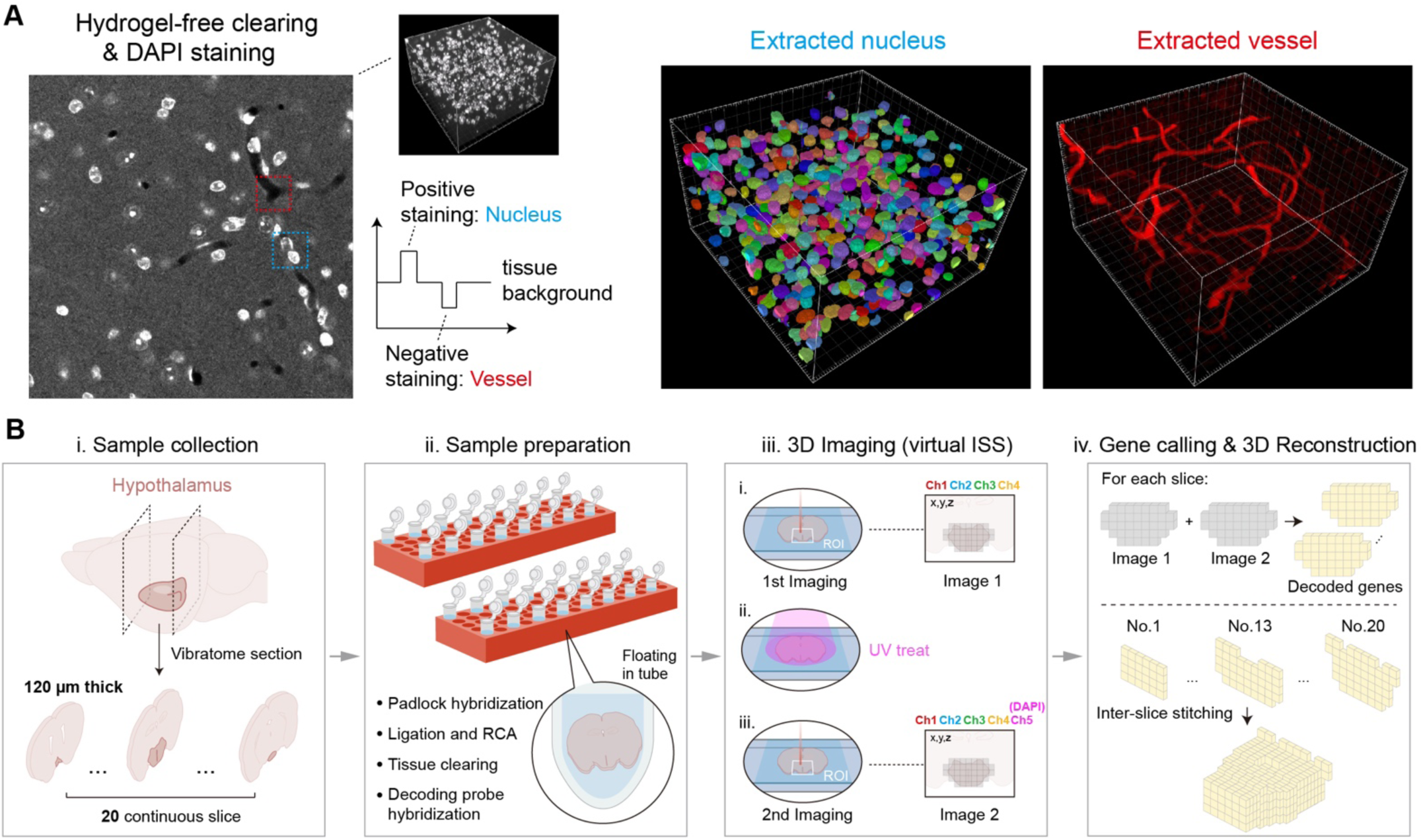
Pipeline for whole-mount 3D spatial profiling with VISMORE and hydrogel-free, structure-preserving clearing. **(A)** Positive-and-negative staining in the DAPI channel. After hydrogel-free, structure-preserving clearing (CUBIC and refractive index matching), nuclei appear as positive signals (blue box) and vessel lumens as negative signals (red box) against a uniform tissue background (left, optical section; middle, schematic intensity profile). Right, 3D renderings of nuclei and vessels extracted from the same DAPI volume. **(B)** Whole-mount 3D pipeline. (i) Sample collection: the hypothalamic region is cut into 120-μm coronal slices with a vibratome, yielding 20 consecutive slices. (ii) Sample preparation: free-floating slices are processed in parallel in tubes (padlock hybridization, ligation and RCA, tissue clearing, and decoding probe hybridization). (iii) 3D imaging (virtual in situ sequencing): Image 1 is acquired in channels 1–4, followed by photo-cleavage and Image 2 in channels 1–4 plus the DAPI channel. (iv) Gene calling and 3D reconstruction: Image 1 and Image 2 are decoded for each slice, and adjacent slices are stitched into a continuous volume.

We applied VISMORE to map molecularly distinct cell populations across the entire mouse hypothalamus and examine how they are organized in relation to the surrounding three-dimensional tissue architecture. To capture this organization along the rostrocaudal axis, we collected 20 consecutive coronal slices, each 120 μm thick, spanning the hypothalamic region for volumetric imaging and subsequent reconstruction (Fig 3B, Fig. S18). Samples were processed in parallel in tubes, after which each slice was mounted on glass slides in a consistent orientation and position. For each slice, the hypothalamic region was imaged using a conventional confocal microscope in two acquisitions. We acquired the same four RNA readout channels in both acquisitions and collected DAPI images in the second acquisition, generating 8.92 TB of raw data in total (Fig. S19). We registered adjacent slices using a B-spline transformation guided by DAPI-derived anatomical landmarks (Fig. S20-21). RNA transcript detections, soma masks, and vascular structures decoded in each slice were then mapped into a common 3D coordinate system to build a whole-mount hypothalamus dataset.

### A 3D atlas of cells and microvessels across entire mouse hypothalamus

We reconstructed an atlas of a tissue block of 3.5 × 2.3 × 2.4 mm (∼19.3 mm^3^ in volume), from Bregma +0.2 mm to -2.2 mm, to cover the entire mouse hypothalamus. It integrated spatial expression maps for 110 targeted genes, three-dimensional soma masks, and microvascular networks at submicron resolution (voxel size: x-y: 0.177 µm, z: 0.700 µm, Fig. 4A-C, Fig. S22-23). Following decoding, the spatial distribution of 110 targeted genes was successfully mapped, encompassing canonical markers for stromal cells, glial cells, and diverse neuropeptidergic neuronal populations. While these spatial gene distributions exhibited strong concordance with existing section-based 2D databases in the ABA, our 3D data uniquely uncovered complex, spatially continuous structural topographies that are otherwise absent or fragmented in 2D slices (Fig. 4B, Fig. S22-23).

**Figure 4.**
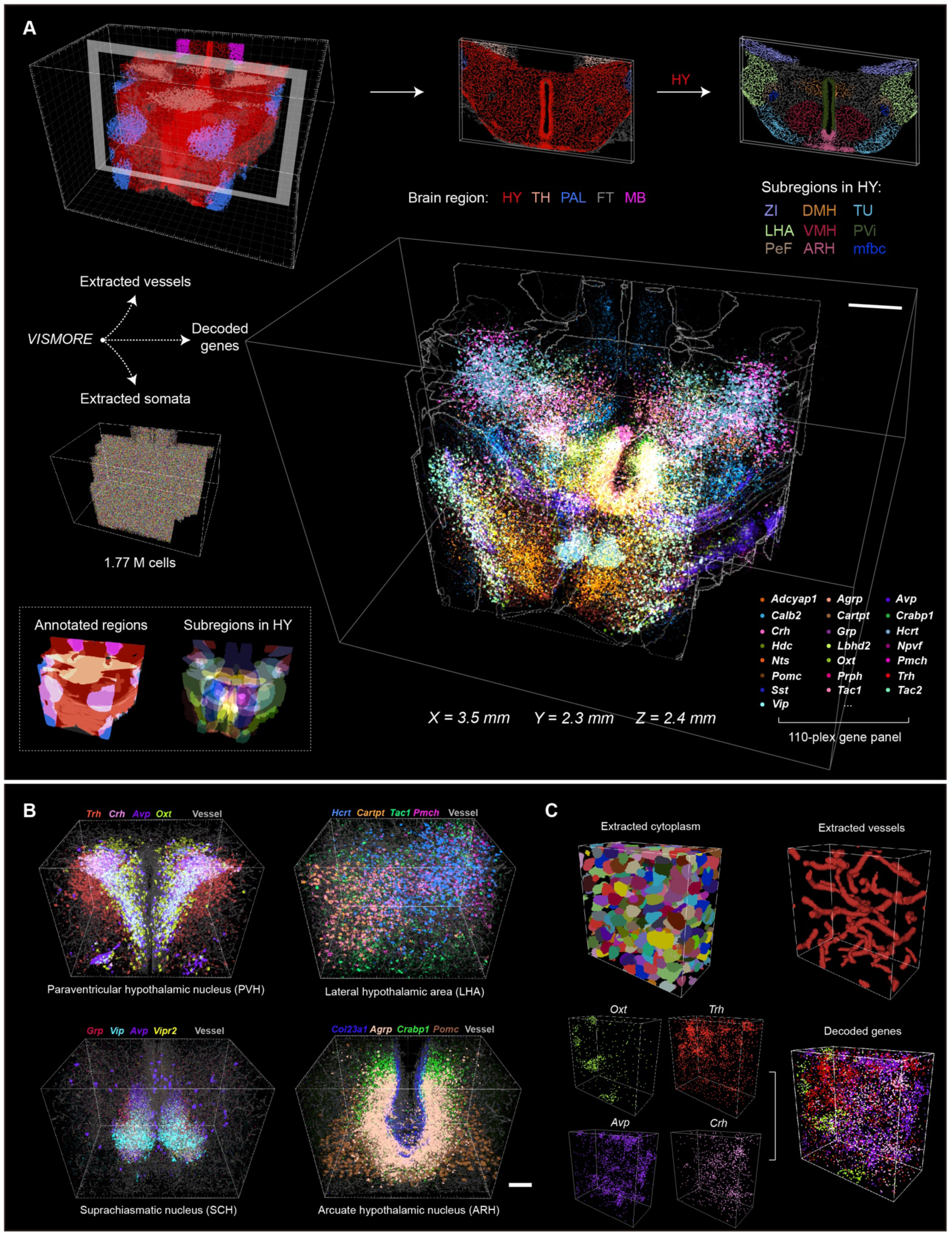
Whole-tissue 3D in situ neurovascular atlas of the mouse hypothalamus. **(A)** Overview of the whole-mount dataset. VISMORE simultaneously yields decoded genes, extracted somata (1.77 million cells) and extracted vessels from a hypothalamic tissue block of 3.5 × 2.3 × 2.4 mm (X × Y × Z), assembled from 20 consecutive 120-μm slices without gaps. Top, a coronal plane of the volume registered to the Allen Mouse Brain CCFv3, with brain regions (HY, TH, PAL, FT and MB) and subregions within the hypothalamus (HY) annotated. Bottom left, 3D annotation of the regions and of the HY subregions (nucleus), all subregion abbreviations are listed in Table S2. Center, 3D spatial distribution of the 110 decoded genes of the hypothalamus-targeted panel, which differs from the whole-brain panel in Fig 2 (selected genes listed on the right). Scale bar, 1 mm. **(B)** Zoom-in 3D distributions of marker genes and vessels in four hypothalamic nuclei: the paraventricular hypothalamic nucleus (PVH; *Trh*, *Crh*, *Avp*, *Oxt*), the lateral hypothalamic area (LHA; *Hcrt*, *Cartpt*, *Tac1*, *Pmch*), the suprachiasmatic nucleus (SCH; *Grp*, *Vip*, *Avp*, *Vipr2*) and the arcuate hypothalamic nucleus (ARH; *Col23a1*, *Agrp*, *Crabp1*, *Pomc*). Scale bar, 150 μm. **(C)** The three modalities in a representative further zoom-in volume. Top, 3D segmented cytoplasm (left) and vessels (right). Bottom, individual neuropeptide genes (*Oxt*, *Trh*, *Avp*, *Crh*) and their overlay (decoded genes).

3D Cellpose segmentation yielded approximately 2.2 million initial soma candidates. Morphological and RNA-count filters retained approximately 1.77 million cells (Fig. S24). Concurrently, the microvascular network was reconstructed: after identifying all continuous luminal structures from the “negative-staining” background, large-volume cavities, specifically the third ventricle (V3) and large-caliber vessels, were removed via connected-component analysis (Fig. S17). This retained the fine microvessels, which are more closely associated with the cellular microenvironment. We registered the reconstructed volume to the Allen Mouse Brain Common Coordinate Framework v3 (CCFv3) using DAPI-derived anatomical features and spatial gene expression patterns (Fig. S25). The resulting annotation covered 65 hypothalamus-related subregions (e.g. PVH, LHA, SCH, ARH) spanning continuously from the preoptic region to the mammillary region, alongside adjacent territories including the striatum (STR), pallidum (PAL), and thalamus (TH).

### Cell-type composition and spatial organization of the whole-mount hypothalamus

To resolve cell identities, we performed multistep clustering and annotation of the 1.77 million segmented cells (Fig. S26-27). 1,595,361 high-confidence cells were classified into three major categories (glial cells, stromal populations and neurons), which were further resolved into 41 types (Fig 5A-B). The left and right hemispheres had similar population counts. In total, glial cells (414,244 cells, 26.0%) comprised oligodendrocytes (*Mobp*^+^, *Plp*1^+^, *Olig1*^+^), oligodendrocyte progenitor cells (OPCs; *Olig1*^+^, *Pdgfra*^+^), microglia (*Cx3cr1*^+^), and astrocytes (*Agt*^+^). Stromal populations (148,904 cells, 9.3%) comprised mural cells (*Myh11*^+^), endothelial cells (*Flt1*^+^), two fibroblast populations (*Igf2*^+^ and *Ctgf*^+^), ependymal cells (*Ccdc153*^+^), and tanycytes (*Col23a1*^+^). Of the remaining 1,032,213 neurons (64.7%), 448,020 (28.1%) were resolved into 28 molecularly defined types, mainly using neuropeptide and classical markers, whereas 584,193 cells (36.6%) were assigned to broad glutamatergic, GABAergic, or mixed classes, as the panel prioritizes neuropeptidergic populations^44^. The annotated types matched the corresponding clusters in the HypoMap^45^ single-cell atlas of the hypothalamus (Fig 5C).

**Figure 5.**
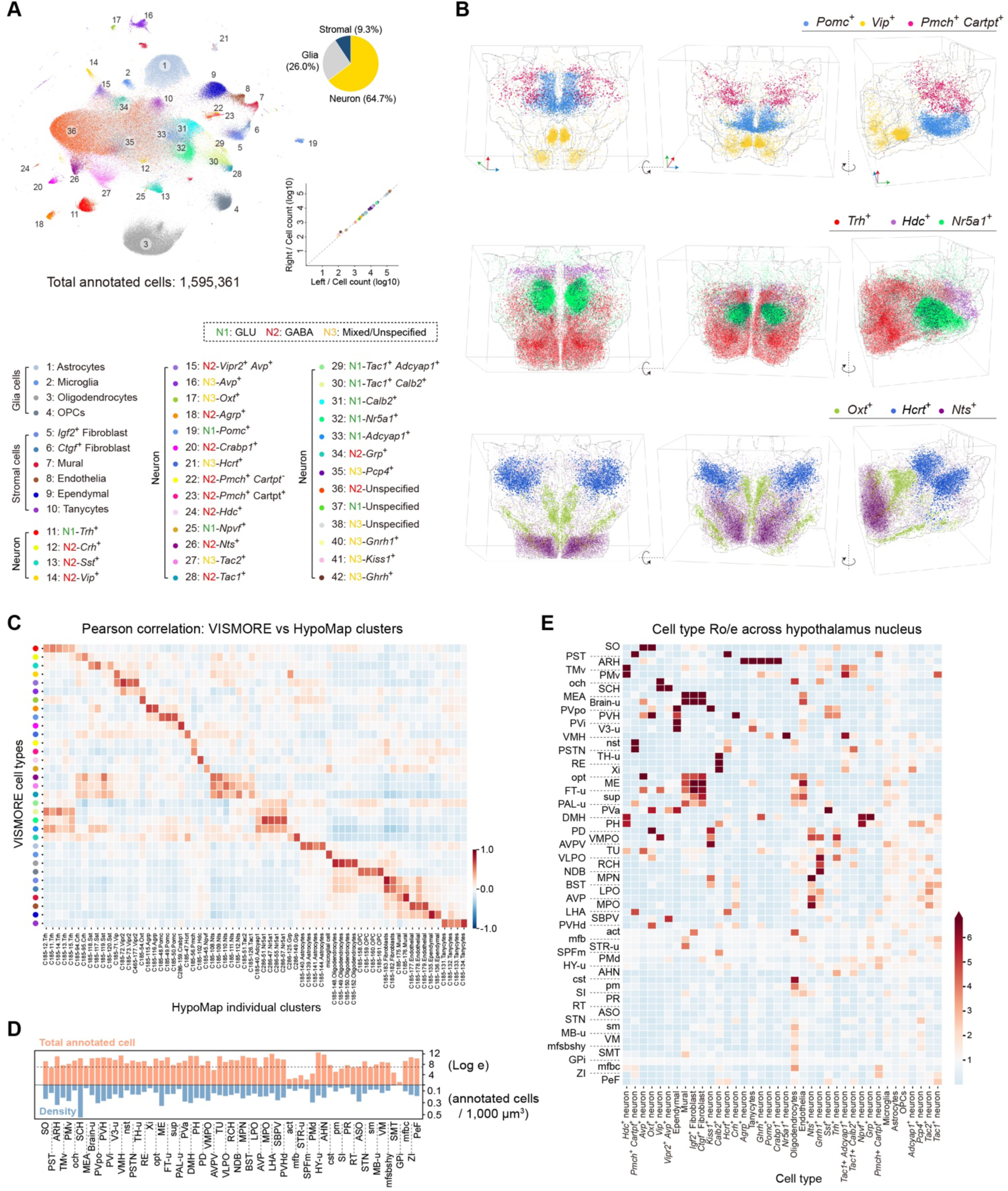
Cell-type composition and spatial organization of the entire 3D hypothalamus. **(A)** UMAP of 1,595,361 annotated cells, colored by 41 cell types (numbered; glutamatergic, GABAergic and mixed/unspecified neuronal types are indicated by the color of the label). Top right, proportions of neurons (64.7%), glial cells (26.0%) and stromal cells (9.3%). Middle right, cell counts of each type in the left versus right hemisphere (log10). **(B)** 3D spatial distributions of nine representative neuronal populations in the reconstructed hypothalamus. Each row shows three populations from three viewing angles. The top row shows *Pomc*⁺, *Vip*⁺, and *Pmch*⁺ *Cartpt*⁺ neurons, the middle row shows *Trh*⁺, *Hdc*⁺, and *Nr5a1*⁺ neurons, and the bottom row shows *Oxt*⁺, *Hcrt*⁺, and *Nts*⁺ neurons. Each colored point represents one neuron. Gray outlines indicate the boundaries of hypothalamic nuclei. **(C)** Pearson correlation between VISMORE cell types (rows, colored as in A) and HypoMap clusters (columns). calculated for the shared cell groups using the 104 genes shared between the two datasets. **(D)** Number of annotated cells (top, log e) and cell density (bottom, cells per 1,000 μm³) in each hypothalamic nucleus. The dashed line indicates 1,000 cells. **(E)** Enrichment of cell types across hypothalamic nuclei, shown as the observed-to-expected ratio (Ro/e).

The reconstructed maps recovered characteristic neuronal distributions matching the nuclear architecture of the hypothalamus^46^, with both localized and broadly distributed populations (Fig 5B, D, E, Fig. S28). Several types were concentrated in specific nuclei: AVP and OXT neurons in the paraventricular (PVH), tuberal nucleus (TU) and supraoptic (SO) nuclei; CRH neurons in the PVH, VIP and *Vipr2*^+^ AVP neurons in the suprachiasmatic nucleus (SCH); AgRP, POMC, *Crabp1*^+^ and GHRH neurons in the arcuate nucleus (ARH); and SF1 (*Nr5a1*^+^) neurons almost exclusively in the ventromedial nucleus (VMH); orexin (*Hcrt*^+^) and MCH (*Pmch*^+^) neurons occupied the lateral hypothalamic area (LHA); and *Npvf*^+^ and *Hdc*^+^ neurons concentrated in the dorsomedial nucleus (DMH) and the ventral part of tuberomammillary nucleus (TMv), respectively. In contrast, other populations such as *Tac1*^+^, *Tac2*^+^, SST, NTS and GnRH neurons spanned multiple subregions (hypothalamic nuclei).

### High-resolution 3D histological profiling of soma morphometry and neurovascular topology

We calculated the equivalent spherical diameter (ESD) from each segmented soma volume. ESD varied across cell types and within molecularly defined neuronal populations (Fig. 6A–B). Majority of neurons, oligodendrocytes and astrocytes showed unimodal distribution, whereas AVP and OXT neurons showed apparent bimodality in ESD (Fig 6B). Within the AVP population, the two fitted soma-size components were centered at ESDs of 8.8 and 12.3 µm, and their relative proportions varied across hypothalamic subregions. Larger neurons were more prevalent in the supraoptic nucleus (SO), tuberal nucleus (TU) and paraventricular hypothalamic nucleus (PVH), consistent with the known regional enrichment of classical magnocellular neurosecretory cells (MNCs). By contrast, AVP neurons in the suprachiasmatic nucleus (SCH), mostly *Vipr2*^+^, belonged almost exclusively to the smaller component, consistent with their parvocellular morphology (Fig. 6C). We further identified two soma-size components among orexin neurons (*Hcrt*^+^), centered at ESDs of 10.9 and 15.7 µm. Their relative proportions also varied across regions: smaller neurons were more prevalent in TU than in the lateral hypothalamic area (LHA) and perifornical area (PeF), where larger neurons had greater representation (Fig. 6B–C).

**Figure 6.**
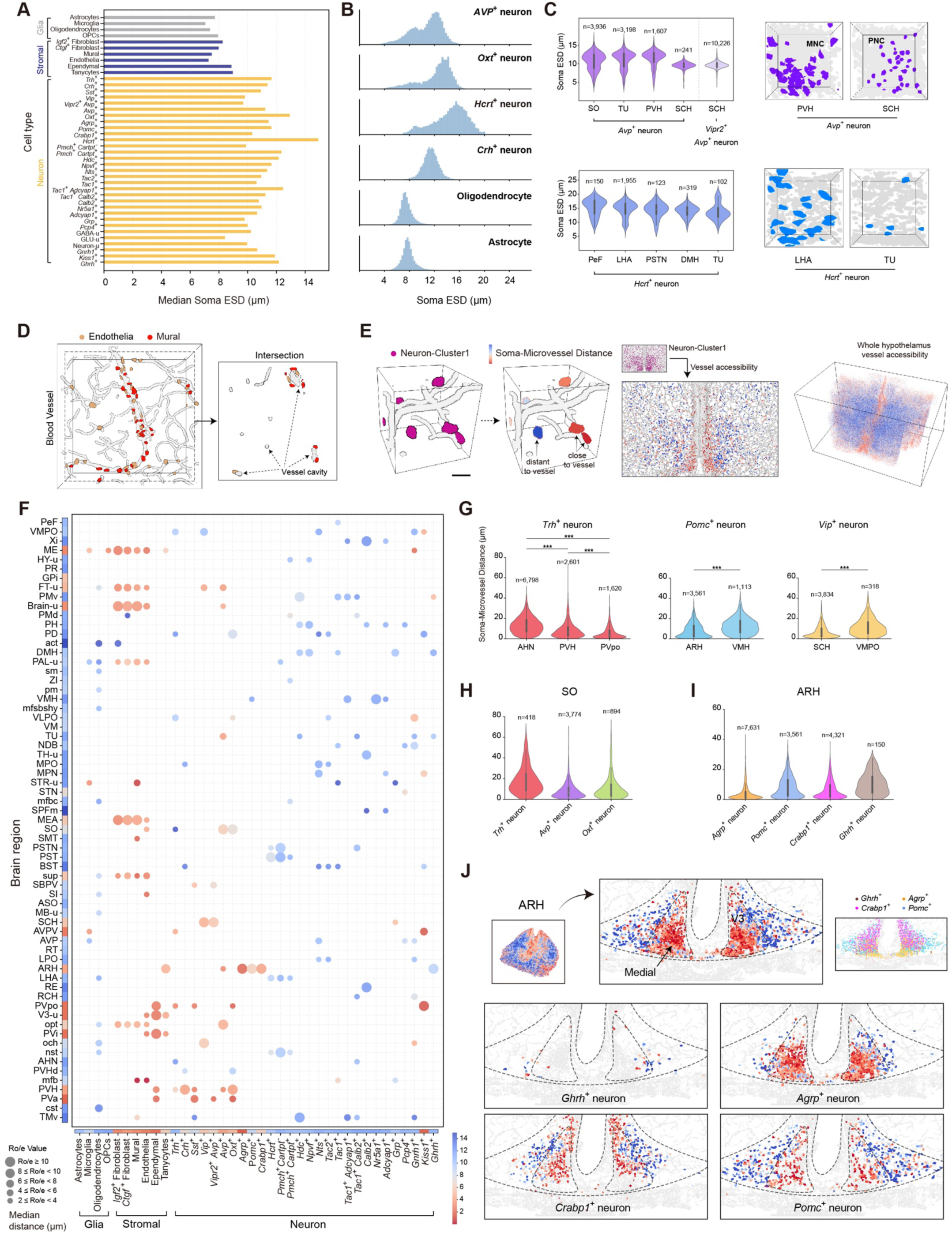
3D histological profiling of soma morphology and neurovascular topology. **(A)** Median soma equivalent spherical diameter (ESD) of each cell type. Glial cells, gray; stromal cells, dark blue; neurons, yellow. **(B)** Soma ESD distributions of selected cell types. AVP, OXT and orexin neurons show bimodal distributions, whereas other populations such as CRH neurons, oligodendrocytes and astrocytes are unimodal. **(C)** Soma size of the same neuronal type across subregions. Top, AVP neurons: large somata (the first/top peak) in the SO, TU and PVH, corresponding to magnocellular neurosecretory cells (MNCs), and smaller somata in the SCH, corresponding to parvocellular neurons (PNCs), shown for *Vipr2*-negative and *Vipr2*-expressing cells. Bottom, *Hcrt* neurons across the PeF, LHA, PSTN, DMH and TU. Right, 3D renderings of representative somata in the indicated subregions (gray, other cells). Violin plots show the distribution, with the median and interquartile range; n, number of cells. **(D)** Schematic of the vessel reconstruction. Endothelial cells (brown) and mural cells (red) decoded in situ are located along the extracted vessels (gray). Right, a cross-section at the position indicated by the dashed box in the 3D view, showing the vessel lumens (cavities). **(E)** Calculation of soma–vessel distance. For each cell, the distance is defined as that from the soma centroid to the nearest vessel node minus half of the soma ESD. A group of neurons (NTS neurons, purple) is colored by soma–vessel distance (red, close; blue, distant) as an example. Middle, a section through the V3 with all cells colored by distance. Right, soma–vessel distance across the whole hypothalamus. Scale bar, 20 μm. **(F)** Soma–vessel distance of each cell type in each subregion. Dot size indicates the enrichment (Ro/e) of the cell type in the subregion, as in Fig 5E; dot color indicates the median soma–vessel distance (red, close). The color bars along the axes show the median distance of all cells in each subregion (left) and of each cell type (bottom). **(G)** Soma–vessel distance of the same neuronal type in different subregions: TRH neurons in the AHN, PVH and PVpo; POMC neurons in the ARH and VMH; and VIP neurons in the SCH and VMPO. Regional differences in soma–vessel distance were assessed using two-sided Mann–Whitney U tests with Bonferroni correction across the five pairwise comparisons shown. ***, adjusted P < 0.001. Numbers above the violins indicate cell counts. **(H)** Soma–vessel distance of different neuronal types within the SO: TRH, AVP and OXT neurons. **(I)** Soma–vessel distance of different neuronal types within the ARH: AgRP, POMC, *Crabp1^+^* and GHRH neurons. **(J)** Spatial organization of neurons relative to vessels in the ARH. Top left, all cells in the ARH colored by soma–vessel distance. Top middle, a coronal section of the ARH with the four neuronal types shown in (I), colored by soma–vessel distance. Top right, the same section with the four types colored by cell type. Bottom, each neuronal type (GHRH, AgRP, *Crabp1+* and POMC) shown separately, colored by soma–vessel distance. The outer dashed line marks the ARH boundary, and the inner dashed line marks the medial region and the third ventricle (V3), drawn manually according to the vessel distribution. Gray, vessels.

We next used the reconstructed microvasculature to characterize neurovascular topology. Identified endothelial and mural cells were distributed along the extracted vessels and surrounded the vessel lumen (Fig. 6D). Because vascular proximity is important for metabolic supply and for sensing circulating signals^47^, we measured the distance from each soma to the nearest segmented microvessel in 3D to accurately capture true proximity without the overestimation seen in simulated 2D sections (Fig. 6E, Fig. S29). As expected, stromal populations such as endothelial and mural cells were closest to the vessels, whereas soma–vessel distances differed widely among the other cell types (Fig. 6F).

Among neuronal populations, soma-to-microvessel distance varied by cell type and subregion. Even within the same molecularly defined population, neurons in different subregions differed in their proximity to microvessels. TRH neurons in the anterior hypothalamic nucleus (AHN) were farther from microvessels than those in either the PVH or the preoptic part of the periventricular hypothalamic nucleus (PVpo) (Fig. 6G). Similarly, POMC neurons were farther from microvessels in the ventromedial hypothalamic nucleus (VMH) than in the arcuate nucleus (ARH), and VIP neurons were farther from microvessels in the ventromedial preoptic nucleus (VMPO) than in the SCH. Regional differences in microvascular density may contribute to these patterns. For example, microvascular density was higher in the PVH, ARH, and median eminence (ME) than in the LHA and VMH (Fig. 6F).

Soma-to-microvessel distances also differed among neuronal types within the same subregion. In the SO, TRH neurons were farther from microvessels than AVP and OXT neurons (Fig 6H), consistent with the close apposition of neurosecretory cells to capillaries for release into the circulation^48^. We examined these differences in greater detail in the ARH, a primary site for sensing circulating metabolic cues, including glucose and peripheral hormones^49^. Among the ARH populations examined, AgRP neurons were closest to microvessels, followed by *Crabp*1^+^, POMC, and GHRH neurons, in order of increasing distance (Fig 6I). Microvascular density varied along the mediolateral axis, with a densely vascularized medial zone adjacent to the third ventricle (V3) and lower density laterally (Fig 6J).

AgRP neurons were enriched in the medial zone, *Crabp*1^+^ neurons were located slightly more dorsally, and many POMC and GHRH neurons extended into the less densely vascularized lateral zone. The shorter distances observed for AgRP neurons were therefore consistent with their concentration in the medial ARH. Given the role of these neurons in coordinating feeding behavior^50^, this spatial arrangement reflects that the vascular proximity may influence how quickly they respond to circulating metabolic cues.

### Three-dimensional cellular neighborhoods in the mouse hypothalamus

Histological measurements through VISMORE data relate cellular state and function to spatial position, at a scale finer than conventional hypothalamic subregions. To resolve these functional units, we performed 3D spatial niche analysis using the reconstructed hypothalamic atlas^51,52^. We examined neighborhoods spanning tens of micrometers, a scale relevant to local neuropeptidergic signalling and interactions among neurons, glia, and microvessels^53^. For each cell, we counted neighbors of each annotated cell type within a defined radius to construct a neighborhood matrix (Fig. 7A). To capture the hierarchical organization of the tissue, we used a two-tier strategy. We first clustered approximately 1.54 million cells with sufficient neighbors based on the composition of their 60-µm-radius neighborhoods, yielding 15 modules. We then reclustered the cells within each module using a smaller radius of 40 µm, identifying 228 niches across the atlas.

**Figure 7.**
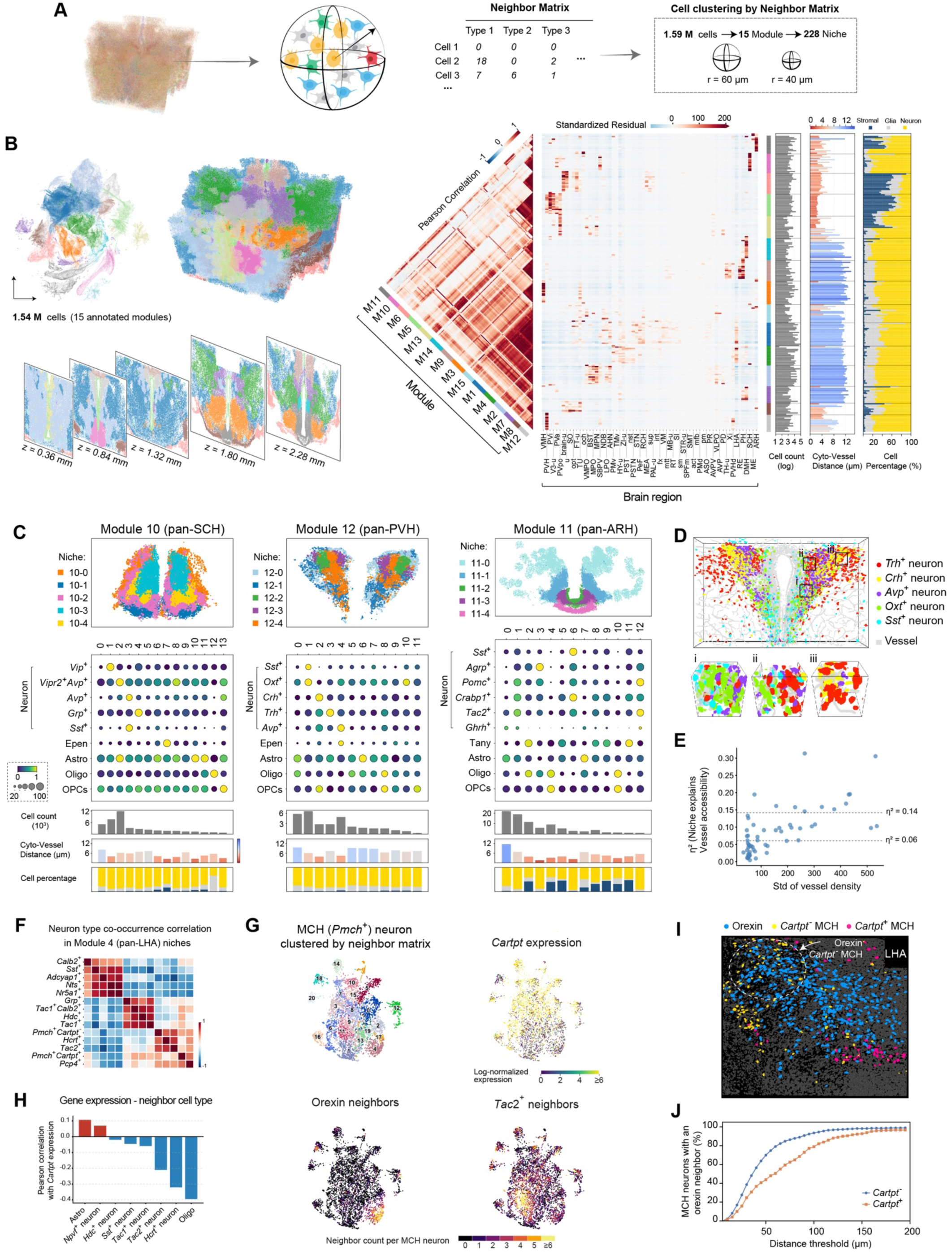
3D niche analysis of the whole-mount hypothalamus. **(A)** Workflow of neighbor-based niche clustering. For each annotated cell, the number of cells of each type within a given radius is counted to build a neighbor matrix. Cells were clustered in two tiers: a 60-μm radius yielded 15 modules, and re-clustering within each module with a 40-μm radius yielded 228 niches. **(B)** Overview of modules and niches. Left, UMAP, 3D projection and coronal sections (z positions indicated) of the 1.54 million cells, colored by module. Right, from left to right: Pearson correlation between niches (grouped by module), enrichment of each niche in each subregion (standardized residual), and, for each niche, the cell count (log), the median soma–vessel distance (bar length and color) and the proportions of stromal cells, glial cells and neurons. **(C)** Niches within representative modules: Module 10 (pan-SCH), Module 12 (pan-PVH) and Module 11 (pan-ARH). Top, spatial distribution of the five largest niches of each module. Middle, dot plots of the main neighbor cell types in each niche; dot size indicates the fraction of cells with at least one such neighbor, and color indicates the median number of such neighbors. Bottom, cell count, median soma–vessel distance and cell-type proportions of each niche. **(D)** Cellular microenvironments of niches within a module. A section of the PVH is shown, with neurons colored by type and vessels in gray; insets (i–iii) show three regions with distinct local environments. **(E)** Variance in soma–vessel distance explained by niche identity (η²) against the standard deviation of vessel density in each subregion. Vessel features were not used to define niches. Dashed lines indicate η² = 0.06 (medium effect) and 0.14 (large effect). **(F)** Co-occurrence correlation of neuron types across niches of Module 4 (pan-LHA). **(G)** UMAP of MCH neurons clustered by their neighbor matrices, colored by niche (top left) and by *Cartpt* expression (top right). Bottom, UMAPs colored by the abundance of orexin (*Hcrt*) neurons (left) and *Tac2^+^* neurons (right) among the neighbors of each MCH neuron. **(H)** Pearson correlations between Cartpt expression in MCH neurons and the abundance of each indicated neighboring cell type. **(I)** Regional distribution of orexin neurons (blue), *Cartpt*⁻ MCH neurons (yellow) and *Cartpt*⁺ MCH neurons (magenta) in the LHA. The two MCH populations are largely intermingled at the regional scale. The dashed circle highlights a local region containing orexin and *Cartpt*⁻ MCH neurons. **(J)** Percentage of *Cartpt*⁻ (blue) and *Cartpt*⁺ (orange) MCH neurons in the LHA with at least one orexin neuron within the indicated distance. A larger fraction of *Cartpt*⁻ MCH neurons had an orexin neighbor at short distances, with the greatest difference below 100 μm. Together, (I) and (J) show local differences in orexin neighborhood composition within the overlapping regional distributions of the two MCH populations.

When mapped back into the reconstructed volume, the 15 modules formed spatially coherent and largely bilaterally symmetric territories (Fig. 7B). Several modules corresponded closely to subregions defined in the Allen Mouse Brain CCFv3. For example, 84.3% of the cells assigned to Module 10 were located in the suprachiasmatic nucleus (SCH). Module 12 was concentrated in the paraventricular hypothalamic nucleus (PVH) and the adjacent PVa and PVHd, indicating that these nuclei have cellular compositions distinct from their surroundings. Other modules extended across conventional anatomical boundaries. Module 2, for instance, spanned several preoptic and anterior hypothalamic areas (AHN, MPO, MPN, and LPO), indicating that these areas contained neighborhoods with similar cell-type compositions at the resolution of our panel.

Clustering at the smaller radius revealed finer spatial organization within individual modules. Niches contained distinct combinations of cell types, often dominated by one or a few populations, and formed laminar or mosaic arrangements within anatomical subregions (Fig. 7C). In Module 12, for example, niches 12-0 and 12-2 occupied adjacent zones within the PVH and were characterized by different dominant neuronal populations, marked by TRH and CRH neurons, respectively (Fig. 7D). Because niche assignments were based on local cell-type composition alone, we then asked whether cells in different niches also differed in their proximity to microvessels. Within individual subregions, niche membership was associated with variation in soma-to-microvessel distance. Among the 65 subregions included in this analysis, 11 had η² values above 0.14 and the maximum η² was 0.31 (Fig. 7E). Effect sizes tended to be larger in subregions with more spatially variable microvascular density.

We examined local cellular neighborhoods in greater detail in the lateral hypothalamic area (LHA) within Module 4. Orexin, *Tac2*^+^, and *Cartpt*⁻ MCH neurons were prominent in niche 4-0 (Fig. 7F, Fig. S30). Given previously reported differences in excitability among MCH populations defined by *Cartpt* expression^54^, we asked whether these populations also differed in their local cellular microenvironments. We therefore reclustered MCH neurons based on the cell-type composition of their neighborhoods and overlaid *Cartpt* detection on the resulting UMAP (Fig. 7G). *Cartpt*⁻ MCH neurons were associated with neighborhoods with greater representation of orexin neurons, *Tac2*^+^ neurons, and oligodendrocytes. *Cartpt*⁺ MCH neurons were associated with neighborhoods with greater representation of *Npvf^+^* neurons and astrocytes (Fig. 7G–H).

Across the LHA, the two MCH populations were largely intermingled, with a slight lateral bias of *Cartpt*⁻ neurons (Fig. 7I). Within this overlapping regional distribution, *Cartpt*⁻ MCH neurons were located closer to orexin neurons, with the difference most apparent at distances below 100 μm (Fig. 7J). Thus, the two populations occupied distinct local cellular microenvironments despite their broadly overlapping anatomical distributions. Three-dimensional profiling accurately captured these local microenvironments, avoiding the false absence of orexin neighbors and niche distortion seen in simulated 2D sections (Fig. S31). Together, these findings illustrate a link between neuronal molecular states and local microenvironmental organization, and show that 3D niche analysis resolves heterogeneity not captured by conventional anatomical subregion annotations.

## Discussion

We developed VISMORE, a strategy that decouples exponentially scalable molecular encoding from cyclic reagent exchange. VISMORE uses light-triggered fluorescence switching to encode four states per channel across two imaging acquisitions separated by a single photocleavage step. This expansion of the encoding alphabet provides a theoretical capacity of 255 barcodes with four fluorescence channels, without fluidics during readout. VISMORE thus overcomes a key bottleneck in cyclic spatial imaging, enabling highly multiplexed RNA mapping across large three-dimensional tissue volumes. VISMORE’s fluidics-free encoding enabled us to adopt CUBIC-based, hydrogel-free clearing that preserved tissue morphology and vascular lumens. This allowed microvascular reconstruction alongside RNA mapping without additional vessel-specific labeling.

We applied VISMORE to construct the first 3D cell–vasculature atlas spanning the entire mouse hypothalamus. Reconstructed from 20 consecutive 120-µm coronal slices, the atlas covers approximately 3.5 × 2.3 × 2.4 mm and integrates spatial expression profiles for 110 genes with three-dimensional soma morphology and microvascular architecture. The resulting gene and cell-type profiles showed high concordance with the Allen Brain Atlas and HypoMap, confirming that our approach faithfully captures bona fide spatial and molecular organization. This 3D whole-mount data preserves tissue intactness at a scale where classical nuclei remain spatially continuous. Soma-size distributions varied across anatomical regions within molecularly defined neuronal populations. We discovered orexin neurons exhibited a bimodal soma-size distribution, with a greater proportion of neurons with smaller somata in the tuberal nucleus than in the lateral hypothalamic area (Fig. 6). Neuronal populations also differed in their proximity to microvessels, both across and within hypothalamic nuclei. This information uncovers a layer of spatial organization inherently difficult to resolve in 2D profiling.

These observations motivated a niche-based view that characterizes each cell by its local neighborhood. This approach resolves compositional substructures within classical nuclei and distinguishes the environments occupied by cells of a shared molecular type. In the LHA, for example, *Cartpt*-defined molecular states of MCH neurons were associated with distinct neuronal and glial neighborhoods. The association of the more excitable *Cartpt*⁻ population with orexin/*Tac2*^+^-rich neighborhoods suggests a possible correspondence between intrinsic neuronal properties and local contexts relevant to arousal^55–57^ and stress responses^58^, whereas *Cartpt*⁺ associations with *Npvf*^+^ neurons may reflect neuroendocrine modulation and sustained regulation of vigilance. The accompanying oligodendrocyte–astrocyte differences may reflect distinct requirements for axonal metabolic support and local homeostasis, suggesting the testable hypothesis that the two MCH populations differ in their response dynamics and dependence on local cellular support. Together, these findings position 3D niche analysis as a framework for relating neuronal molecular identity to local cellular context, revealing heterogeneity within conventional anatomical boundaries and generating testable hypotheses about its functional significance.

Whole-mount profiling is paramount not merely because it resolves three-dimensional architecture, but because it preserves complete tissue coverage and integrity. This capability immediately unlocks biological questions that disrupted specimens or 2D sections cannot address. Brain mapping places a high demand on tissue intactness. Aligning dynamic activity, connectomic wiring, and molecular cell identity within one specimen is among the most exciting directions in the field, yet progress has been throttled by the difficulty of reading out cell types and molecules in intact tissue. A complete molecular map of the same tissue provides the common frame in which functional recordings and wiring diagrams can be aligned. VISMORE provides a methodological foundation to meet these demands, and also opens a new venue to investigate long-standing questions in developmental biology and tumor immune microenvironments. Nevertheless, VISMORE is also suited for 2D high-plex RNA profiling. Its coding scheme elevates multiplexity by orders of magnitude beyond published non-fluidics imaging schemes^16,19,21^. In addition, because the workflow is fluidics-free, the turnaround time is significantly shorter than conventional in situ sequencing approaches. It operates on standard fluorescence microscopes, offering an accessible route for any laboratory.

Despite these capabilities, current limitations in VISMORE present opportunities for further refinement. Although the hydrogel-free, structure-preserving optical clearing strategy offers many advantages we have elaborated above, this approach may impose restrictions on reagent penetration thickness compared with hydrogel embedding. The current slice thickness of 120 µm is primarily constrained by the penetration depth of reagents and the working distance of microscope objectives. Further optimization of tissue-clearing and penetration chemistry holds promise for analyzing thicker specimens in a single run, thereby further mitigating stitching errors in large-scale intact tissues. Although sample preparation is now highly parallelized, throughput is primarily bottlenecked by the speed of imaging since it is still a process in serial. Integrating high-speed lightsheet microscopy could enable the comprehensive mapping of entire mouse brains or even larger tissues within exceptionally short timeframes.

## Acknowledgments

This work was supported by grants from the National Natural Science Foundation of China (T2225014 and 22534002 to P.F., T2188102 to Y.H.), National Key Research and Development Program of China (2025YFF1500200 to P.F. and C.Z.), the Beijing National Laboratory for Molecular Sciences (BNLMS-CXTD-202401 to Y.H.) and the New Cornerstone Science Foundation.

## Author contributions

T.C., P.F., C.Z. and Y.H. conceived the project. T.C. performed the experiments, Y.Z. and Y.G. provided technical support. T.C. and M.S. developed the alignment algorithm. T.C. performed the image processing and data analysis. T.C., Y.H., P.F. and C.Z. wrote the manuscript. Y.H., P.F., and

C.Z. supervised the project.

## Data and code availability

The VISMORE datasets generated in this study for 2D mouse brain sections and the 3D mouse hypothalamus have been deposited in Zenodo (doi:10.5281/zenodo.24976947). The single-cell RNA-seq reference datasets used for comparison were obtained from the <u>Allen Brain Cell Atlas</u> and <u>HypoMap</u>. Source code for VISMORE image processing, gene calling, and downstream analyses is available in the <u>VISMORE-Code GitHub repository</u>.

