## Supplementary material for "Virtual in-situ sequencing for 3D whole-tissue RNA mapping": Methods and Supplementary figures


Tianyi Chang *et al*.

Corresponding authors: Peng Fei, feipeng@hust.edu.cn, Chunhong Zheng, chunhong_zheng@bjmu.edu.cn, and Yanyi Huang, yanyi@pku.edu.cn.


**The PDF file includes:**

Materials and Methods
Figs. S1 to S31

**Other Supplementary Material for this manuscript includes the following:**

Table S1 to S2
Movie S1

### Materials and Methods:

#### Mice and tissue sections

Animals were housed at 22-24 °C in 40%-60% relative humidity under a 12-h light/12-h dark cycle. Animal handling and tissue harvesting methods were conducted in strict adherence to local animal welfare laws and approved by the Laboratory Animal Care and Use Committee at Peking University, ensuring alignment with recognized ethical standards for laboratory research.

For thin tissue collection, brains were collected from C57BL/6J mice older than 8 weeks (sex information was not related to our study) after euthanasia. Brains were embedded in Tissue-Tek O.C.T. Compound (Sakura), snap frozen, and stored at -80 °C. The frozen tissues were sectioned into 10-μm-thick sections using a CM1950 Cryostat (Leica) and affixed to a Superfrost Plus glass slide (Epredia). The mounted sections can be stored for one year at -80 °C.

For thick tissue collection, C57BL/6J mice (24 weeks, Male) were anesthetized and perfused with 15 mL RNase-free PBS followed by 40 mL pre-chilled 4% (w/v) RNase-free paraformaldehyde (PFA, Shanghai Yuanye). Brains were collected, fixed overnight in 4% PFA at 4 °C, and sectioned using a VT1200 Vibratome (Leica). The hypothalamic reconstruction used 20 consecutive coronal slices, each 120 μm thick. Slices were stored in 70% ethanol at 4 °C until use. This can be stored for more than 3 months.

#### VISMORE probe and barcode design

For each gene of interest, one to three 40-nucleotide (nt) target sequences were selected depending on detection sensitivity. Selection criteria were: a predicted melting temperature (Tm) in the range of 65-75 °C, no runs of 5 consecutive guanine (G) bases, coverage of all transcript variants where possible, no significant BLAST matched to other genes in the NCBI database, and no substantial predicted secondary structure. Each target sequence was divided into two 20-nt regions to define the target-binding arms of a padlock probe.

Each gene was assigned a specific four-segment barcode, with one 20-nt segment corresponding to a fluorescence channel (Fig. 1A, D). The segment/channel order was Cy3 (Ch1), ATTO647N (Ch2), Alexa Fluor 488 (AF488; Ch3), and Texas Red (TxRed; Ch4). Each segment had four sequence variants, corresponding to the states **α** (11), **χ** (01), **γ** (00), and **τ** (10), where the first and second digits indicate fluorescence before and after photocleavage, respectively. This scheme provides $4^4 - 1 = 255$ detectable barcodes after exclusion of the all-off barcode **γγγγ**. The thin-brain-section (Fig. 2) and 3D hypothalamus experiments (Fig. 3–7) used 119 and 110 barcodes from the total panel to encode genes, respectively.

Sixteen decoding probes covered the four states in each of the four channels. The **α** probe carried a directly attached fluorophore; the **τ** probe carried a fluorophore attached through a photocleavable linker; the **χ** probe carried a fluorophore and a photocleavable quencher; and the **γ** probe was unlabeled. The fluorophore–quencher pairs were Cy3–BHQ2, ATTO647N–BHQ3, AF488–BHQ1, and TxRed–BHQ2 (Fig. 1F). All probes were ordered from Sangon Biotech (Shanghai); sequences are listed in Table S1.

#### Sample treatment for thin section

For a 10-μm-thick frozen tissue sections, they were fixed in 4% PFA at room temperature for 30 min after taking out from -80 °C refrigerator, and then rinsed with PBST (0.05% Tween in 1X PBS). The sample was then permeabilized with 0.01% pepsin in 0.1M HCl at 37 °C for 2 min, followed by PBST washing. After that, the samples were dehydrated in a series of ethanol washes (2 min in 50% ethanol, 2 min in 70% ethanol and 2 min in 100% ethanol) and rehydrated with three-time PBST washes. The samples were then blocked with oligo-dT (100 nM oligo-dT [Sequence: AAGCAGTGGTATCAACGCAGAGTACT30VN], 50 mM KCl, 20% formamide, 200 μg/mL BSA, 200 μg/mL Yeast tRNA (AM7119, Invitrogen), and 1U/μL Ribolock RNase inhibitor (Thermo Scientific) in Ampligase buffer (Lucigen)) for 30 min at room temperature. The probes were then hybridized to sample by incubating them in a hybridization mix (50 nM padlock probe for each, 50 mM KCl, 20% formamide, 200 μg/mL BSA, 200 μg/mL Yeast tRNA, and 1U/μL Ribolock RNase inhibitor in Ampligase buffer) at 55 °C for 15 min and then 45 °C for 2 h. The samples were placed in a humidified chamber during incubation. After hybridization, the samples underwent three 10-min washes with washing buffer (10% formamide, 2X SSC buffer) to remove non-specifically bound probes, then rinsed three-time with PBST. The samples were then incubated in a ligation mix (2.5 U/μL SplintR ligase (NEB), 200 μg/mL BSA, and 1U/μL Ribolock RNase inhibitor in SplintR buffer) at 30 °C for 2 h in the humidified chamber to ligate the nick on the padlock probe, and then the samples were rinsed twice with PBST. Then rolling circle amplification (RCA) was performed using 0.25 U/μl Phi29 polymerase in Phi29 polymerase buffer (Thermo Scientific) with 250 μM dNTP (Thermo Scientific), 50 μM aminoallyl-dUTP (Thermo Scientific), 10% glycerol, 200 μg/mL BSA, and 60 nM RCA primer at 30 °C overnight. Following RCA, the samples were rinsed twice with PBST, then fixed with 10 μg/μL BS(PEG)9 (Thermo Scientific) in PBST at room temperature for 30 min, and subsequently rinsed three times with PBST. Finally, the samples were washed three times (5 min per wash) with 65% formamide at room temperature, followed by two PBST rinses.

The samples were then incubated with a mixture of 16 imaging probes (each corresponding to a ‘base’ state under specific channel, with a final concentration of 120 nM per probe, 20% formamide, 2X SSC buffer) at 50 °C for 6 min, then 37 °C for 14 min. Following incubation, the samples were washed three times with washing buffer, stained with DAPI (5 μg/mL, Beyotime) solution at room temperature for 10 min, and washed twice with PBST. Finally, the samples were mounted for imaging with a cover slip.

The reaction was carried out on a glass slide to which the tissue adheres, using either a PDMS chamber or an immunohistochemical pen to encircle the liquid.

#### Sample treatment for thick tissue slice

For thick tissue treatment, the reaction was carried out in a 2-ml Eppendorf tube. After taking out from 70% ethanol, tissue slices were rehydrated in a series of ethanol washes (60-min 50% ethanol, 30-min 30% ethanol and 15-min 15% ethanol) and three 20-min incubations in PBSTR (0.1% Triton and 8 U/ml Ribolock RNase inhibitor in 1X PBS). The samples were then blocked with oligo-dT (the reagent was the same as mentioned above) for 2 h at room temperature with gentle shaking. After that, the probes were hybridized to samples as mentioned above at 42 °C for 24 h with gentle shaking, followed by washing three times for 20 min each in washing buffer, then three times in PBSTR, then 20 h incubation at room temperature in ligation mix as mentioned above with gentle shaking. After two PBSTR washes, RCA was performed at 30 °C for 24 h, followed by two gentle PBST washes and a 1-h fixation in $BS(PEG)_9$ as mentioned above. After being washed three times with PBSTR and 65% formamide at room temperature, the samples were treated with Cubic L (TCI, T3740) for lipid removal at room temperature for 2 h, followed by three-time washes with PBSTR.

For staining 120-μm-thick (100~150) samples, the imaging probe incubation was performed at 37 °C for 2 h with gentle shaking, followed by three washes with washing buffer, a DAPI staining at room temperature for 1 h, and two PBSTR washes. The samples were then immersed in 0.9 M Iohexol (2X SSC buffer) to adjust the refractive index (RI). Finally, the sample was mounted for imaging with a cover slip and sealed with varnish to avoid evaporation. The mounted samples were better kept at 4 °C for more than 48 h to ensure a thorough RI adjustment.

#### Imaging

Thin sections (10 μm) were imaged on a home-built widefield fluorescence microscope, and thick slices were imaged on a Stellaris 8 confocal microscope (Leica). No reagent exchange was performed between the two imaging acquisitions.

Four signal channels (Ch1-Ch4) were acquired before photocleavage (Image 1). The tissue was then illuminated for approximately 20 s with a 365-nm UV flashlight (nominal power, 10 W) positioned approximately 2 cm above the sample, with the light spot covering the entire tissue area. The sample remained on the microscope stage during illumination. The same four signal channels were then acquired with unchanged imaging settings (Image 2). DAPI was acquired only with Image 2.

##### *Photocleavage measurements*

Photocleavage was assessed from fluorescence ratios: Image 2/Image 1 for switch-off probes ($\boldsymbol{\tau}$) and Image 1/Image 2 for switch-on probes ($\boldsymbol{\chi}$), with stable probes ($\alpha$) as controls (Fig. 1G, H; Figs. S2 and S3). Spatial uniformity of photocleavage was examined across the tissue section (Fig. S4).

##### *Microscope acquisition settings*

For widefield imaging, each tile comprised a z-stack of nine z-planes acquired at approximately 1-μm intervals, with 4% overlap between adjacent tiles. Images were acquired sequentially in the Cy3/ATTO647N group (532/647 nm) and the AF488/TxRed/DAPI group (488/594/405 nm). A CFI S Plan Fluor ELWD 40×/0.60 NA objective (Nikon) was used, with a pixel size of 0.1625 × 0.1625 μm.

For confocal imaging, an initial fast Cy3 scan of the coronal slice was used to select the region of interest. Images were acquired using 647-, 594-, 543-, 488-, and 405-nm lasers and an HC PL APO 40×/1.30 Oil CS2 objective (Leica). For 120-μm-thick slices, the voxel size was 0.177 × 0.177 × 0.700 μm, with 4% overlap between adjacent tiles. Image acquisition was controlled with LAS X software.

#### **2D Image processing**

For each tile, the z-stack was combined into an all-in-focus image[59]. Illumination variation was corrected with CIDRE[60]. Channel-specific resampling was used to correct lateral chromatic aberration, and images were registered by maximizing cross-correlation through fast Fourier transform. Tiles were stitched using the Microscopy Image Stitching Tool (MIST)[61].

#### **3D Image processing**

Confocal images were saved in .lif format and converted to TIFF using Imaris File Converter and Python. Each slice comprised 24–50 tiles, with nine image stacks per tile: four signal channels (Ch1-Ch4) from each acquisition and the DAPI channel from Image 2 (Fig. S19). Files were named Stage_1.tif through Stage_X.tif. Processing comprised flat-field correction, axial and chromatic corrections, registration, and stitching.

##### *Step 1: Flat-field correction*

To correct reduced illumination at tile corners, a uniform flat-field model was generated using the DAPI channel. Specifically, we collected 200 planes sampled from the DAPI image stacks at five z-planes (z = 15, 40, 65, 90, and 115, with approximately 17.5 μm intervals). The median projection of these sections was computed and smoothed with a Gaussian filter (251 × 251-pixel kernel, $\sigma = 150$ pixels) to produce the flat-field model. The model was then normalized to a mean value of 1. Each plane in all nine image stacks was divided by this model, clipped to the 16-bit intensity range, and converted to 16-bit format.

##### *Step 2: Axial deformation and chromatic aberration correction*

A confocal acquisition took approximately 12–30 h. During this period, axial tissue shrinkage was estimated at approximately 0.06 μm/h, or 1.4 μm over 24 h, equivalent to approximately two z-planes at a 0.700-μm step. To compensate, Image 2 stacks were resampled along z with two additional planes (for example, from 170 to 172 planes), then cropped by removing the final two planes. Alignment was inspected manually after resampling.

Lateral chromatic aberration was corrected by resampling each optical plane. For 2048 × 2048-pixel input images, the resampled dimensions were 2048 × 2048 for ATTO647N (unchanged), 2047 × 2047 for TxRed, 2045 × 2045 for Cy3, 2044 × 2044 for AF488, and 2043 × 2043 for DAPI.

##### *Step 3: Inter-channel registration and stitching*

Pixel-level registration between all nine image stacks was required for gene calling and following analysis. The Image 2 ATTO647N stack served as the reference for signal-channel registration. Image 2 ATTO647N and DAPI were acquired simultaneously and were treated as aligned after chromatic correction; no additional relative translation was applied between them.

1) Rigid inter-channel registration. The other seven signal stacks were registered to the Image 2 ATTO647N stack tile by tile. Coarse 3D global registration was followed by fine 2D plane-by-plane registration. Both steps maximizing cross-correlation computed through fast Fourier transforms.

2) Stitching. Tiles were stitched using the ImageJ Grid/Collection Stitching plugin, with the Image 2 DAPI stack as the template. The resulting ‘Tileconfiguration.txt’ was applied to the eight registered signal stacks.

3) Non-rigid registration. During the two imaging acquisitions, minor non-rigid deformations may occur near large intra-tissue voids (e.g., brain ventricles) and at tissue edges, particularly in the mid-z planes. To correct these deformations, we performed B-spline-based non-rigid registration using the Image 2 ATTO647N as the fixed image and Image 1 ATTO647N as the moving image. Stitched images were re-divided into 1050 ×

1050-pixel tiles with 50-pixel overlap in x and y. Each corresponding tile pair was registered plane by plane using a $6 \times 6$ control-point grid, a multiresolution pyramid with shrink factors of 4, 2, and 1, and Mattes mutual information as the similarity metric. The first and last 10 z-planes were left untransformed because they contained little or no tissue signal. The resulting transformation parameters were applied to all four Image 1 signal channels.

Upon completion of these steps, image processing was finalized, yielding a fully registered and corrected output. This output comprised eight signal-channel stacks and one DAPI stack of a thick brain slice.

#### **Spot detection and gene calling**

##### *2D signal spot detection*

After image processing, images of thin tissue sections acquired by widefield microscopy were generated as eight large stitched images. For each image, a morphological top-hat filter ($r = 3$ pixel) was applied for image enhancement, followed by local maxima spot detection. A KD-tree algorithm was then used to perform deduplication. Signal intensities across channels and acquisitions were matched by position to construct an eight-dimensional intensity vector for each candidate spot.

##### *3D signal spot detection*

Thick tissue images acquired by confocal microscopy were generated as stitched z-stacks. The eight stitched signal stacks from each thick section were smoothed with a Gaussian filter ($\sigma = 1$) and corrected for depth-dependent attenuation. Each plane was enhanced with a Laplacian-of-Gaussian filter, followed by local-maximum detection. A KD-tree spatial search was used to merge connected detections in 3D. Signal intensities across channels and acquisitions were matched to construct an eight-dimensional intensity vector for each candidate spot.

##### *Gene calling*

Barcodes were decoded from the four signal channels in Image 1 and Image 2 by combining state thresholding with vector projection (Fig. S6). After intensity scaling, a provisional state was assigned to each channel using the maximum intensity across the two acquisitions and $\log_{10}[(I_2 + 0.01)/(I_1 + 0.01)]$, where $I_1$ and $I_2$ denote the scaled intensities before and after photocleavage. High ratios indicated $\chi$, low ratios indicated $\tau$, and intermediate ratios were assigned to $\alpha$ or $\gamma$ according to signal intensity. Ambiguous states were labeled N. The resulting four-state string was the threshold-based preliminary barcode. In the analysis code, A, C, G, and T denote $\alpha$, $\chi$, $\gamma$, and $\tau$, respectively.

Vector projection was then performed. Median intensities for each provisionally assigned state, channel, and acquisition were used to construct an eight-dimensional reference vector for each candidate barcode. Reference vectors were normalized to unit length, and each spot intensity vector was projected onto them. The barcode with the largest projection was selected. The confidence score was defined as $Q = p_1/p_2$, where $p_1$ and $p_2$ are the largest and second-largest projection scores, respectively.

Two filtering modes are available. The stringent decoding mode retained spots only when the threshold-based and vector-projection barcodes matched exactly and $Q > 1.02$. Retained barcodes were mapped to gene identities using the codebook for the relevant panel.

An alternative filtering mode allowed a total weighted Hamming distance of 1 between the two barcode assignments, provided that Q exceeded both 1.02 and a barcode-specific threshold. For resolved states, the distance counted differences between their two-bit representations; a mismatch involving N had a cost of 1. This criterion therefore allowed either one unresolved state or one single-bit discrepancy between resolved states. Barcode-specific thresholds were selected from the corresponding confidence-score distributions, manually set near the peak of each barcode’s distribution.

Barcode-identified spots are mapped to their corresponding gene identities using the barcode-to-gene lookup table.

To reduce decoding errors arising from densely packed in situ RCA amplicons, we applied DBSCAN clustering to the decoded spots as a post-decoding filter (physical coordinates, $\varepsilon = 5$ μm, minimum samples = 150). Selected abundant or broadly expressed genes, such as Snap25 and Slc17a7 in the 2D brain section, were excluded from this filtering step to prevent their legitimate signals from being erroneously removed. Within each cluster, the dominant gene was identified. Any spot within a cluster that expressed a non-dominant gene was flagged as a likely decoding error and removed, while spots from the excluded high-expression genes were retained. This filter removed approximately 1.0% of reads, mainly in extremely dense clusters such as those containing *Hcrt* and *Avp* signals.

To avoid over-counting, duplicate reads of the same gene at the same spatial coordinate were subsequently collapsed into a single count. For all padlock-based experiments, we recommend assessing the Gini coefficient of each gene’s per-cell signal counts; genes with coefficients substantially below an empirical threshold of 0.6 and little discernible spatial pattern may indicate that they were affected by nonspecific adsorption and should be considered for exclusion and redesign of their padlock probe-binding sequences.

##### *Barcode controls and comparisons with other methods*

To quantify false-detection levels, barcodes targeting three regionally restricted hypothalamic genes (*Avp*, *Hcrt*, and *Pmch*) were evaluated in posterior coronal section lacking their expected expression (internal negative controls) and compared against target-containing coronal sections (positive controls) from the same animal processed with the identical 119-gene panel. Decoded transcripts were aggregated into spatial bins of 16.25 µm × 16.25 µm (approximating single-cell size) to calculate the mean false-detection frequency per spatial bin. Target-level false-detection proportions were computed by dividing the total counts of each blank-target barcode by either the summed counts of all other 118 barcodes or the summed counts of barcodes within a Hamming distance of $\leq 2$ . These measurements describe the background calls under the tested conditions. (Fig. S8).

To assess barcode separation at the minimum Hamming distance, *Snap25* was compared with *Apod* and *Plp1*, the two genes closest to *Snap25* in the 119-gene codebook (Hamming distance = 2). Because *Snap25* is expressed in neurons whereas *Apod* and *Plp1* are expressed in non-neuronal cells, whole-section spatial gene expression patterns were compared alongside single-cell mutual exclusivity (Fig. S9).

Barcode reassignment was tested on adjacent coronal brain sections using 30-gene and 119-gene panels with 18 shared genes. For these shared genes, the RNA-binding sites were kept unchanged, whereas their assigned barcodes were shuffled between the two codebooks. Whole-section decoded counts for the 18 shared genes were compared by two-sided Pearson correlation, alongside side-by-side comparison of their spatial gene expression patterns across the adjacent sections (Fig. S10).

Spatial gene expression patterns were compared with Allen Brain Atlas in situ hybridization images (Figs. S12). Relative detection sensitivity against RNAscope was calculated separately for *Apod*, *Slc17a7*, *Snap25*, and *Ctgf* as the VISMORE spot count divided by the RNAscope spot count, multiplied by 100% (Fig. S11). The four gene-specific percentages were averaged to obtain the reported mean relative sensitivity.

#### **Cell segmentation**

Cell bodies were segmented with the Cellpose cyto3 model in 2D or 3D (Figs. S13 and S24) [62]. The eight signal images were merged and Gaussian-smoothed to form an RNA-based soma reference image, which was combined with the DAPI image as the two-channel model input. For the 2D workflow, DAPI nuclei were also segmented by watershed and combined with the soma masks to define cells (Fig. S13A).

Large images were divided into 800 × 800-pixel tiles with 200-pixel overlap in x and y, with padding applied as needed. Segmentation was performed on each tile. Masks were assembled into a whole-section image or volume by identifying reciprocal best-matching overlaps and merging the corresponding cell labels across tile boundaries.

After segmentation, decoded RNA spots were assigned to cells by matching their coordinates to the cell masks. Spots outside all masks were excluded. This assignment yielded a cell-by-gene matrix used for downstream analysis.

#### Cell classification

Cells in 10-μm sections were annotated by a single round of clustering, and cells in the 3D hypothalamus dataset were annotated hierarchically.

For the 2D dataset (Fig. 2), after excluding objects containing two nuclei and filtering cells based on assigned RNA counts (>= 10), a total of 94,381 cells were retained. The cell-by-gene matrix was analyzed with a single round of Leiden clustering, and clusters were annotated from their marker-gene expression profiles. This yielded 36 cell types, grouped into glutamatergic neurons, GABAergic neurons, high-neuropeptide neurons, glial cells, and stromal cells (Fig. 2C–F; Figs. S14 and S15).

For the 3D hypothalamus dataset, 3D Cellpose produced 2,205,528 initial soma candidates. Morphological and RNA-count filtering retained 1,776,043 cells.

Cell annotation was performed using a multistep clustering workflow. First, uniform manifold approximation and projection (UMAP) followed by hierarchical density-based spatial clustering of applications with noise (HDBSCAN) was used to separate cells into three broad groups: glial cells, which were annotated directly; a general neuronal population; and a remaining group containing dispersed neuropeptidergic neurons, stromal cells, and other cell populations. The general neuronal population and the remaining group were then reclustered separately, and the resulting clusters were annotated based on their gene expression profiles. For cell types with a single, definitive marker gene, automated thresholding of marker-gene expression was additionally applied to improve annotation specificity. For extremely sparse cells that were not classified by clustering, we selected all “unspecified neurons” and applied thresholding based on marker genes. These included $Gnrh1^{+}$ (n = 202), $Kiss1^{+}$ (n = 255), and $Ghrh^{+}$ neurons (n = 357). (Fig. S27 and S28)

The final annotation comprised 1,595,361 cells assigned to 41 types: 414,244 glial cells, 148,904 stromal cells, and 1,032,213 neurons. Of the neurons, 448,020 were assigned to 28 molecularly defined types and 584,193 to broad glutamatergic, GABAergic, or mixed/unspecified classes (Fig. 5A).

##### *Comparison with single-cell references*

For the 2D dataset, VISMORE cell-type expression profiles were compared with Allen whole-mouse-brain 10x single-cell clusters using Pearson correlations of gene-wise standardized profiles (Fig. S16)[45,63]. For the hypothalamus dataset, expression profiles were compared with HypoMap clusters by Pearson correlation across the 104 genes shared between the datasets (Fig. 5C).

#### **Brain-region annotation using CCFv3**

Brain regions were annotated using the Allen Mouse Brain Common Coordinate Framework version 3 (CCFv3) at 10-μm isotropic resolution. The 20 consecutive thick slices were registered individually (Fig. S25).

The CCFv3 atlas was reoriented along the anterior–posterior axis to match the sectioning angle. Each VISMORE stack was downsampled to 10-μm isotropic voxels. RNA and soma morphology provided anatomical landmarks for alignment, with the VISMORE image as the fixed image and the CCFv3 annotation volume as the moving image. After selection of the approximate atlas position, alignment was adjusted manually in napari by translation, rotation, and scaling. The resulting transformations transferred atlas region labels to each slice.

#### **Regional cell counts and enrichment**

Cells were counted by annotated type and brain region. Cell-type enrichment was summarized as the observed-to-expected ratio, $R_o/_e = O_{tr}/E_{tr}$, where $O_{tr}$ is the number of cells of type t in region r and $E_{tr} = N_tN_r/N$ is the expected count under independence of cell type and region. Here, $N_t$ and $N_r$ are the corresponding marginal cell counts and N is the total number of cells in the analysis (Fig. 5D,E).

For the hemispheric comparison, cells were assigned to the left or right side of the section midline. Counts of each annotated type were summed by hemisphere and compared on a $\log_{10}$ scale (Fig. 5A).

#### Whole-mount hypothalamus reconstruction from serial thick slices

Each individual slice was first corrected along the z-axis. Briefly, linear scaling was used to flatten the tissue planes and compensate for minor compression-induced deformation during mounting. The tissue-containing z-range was then extracted and linearly rescaled to a sectioning thickness of 120 μm to compensate for mounting-induced axial shrinkage.

For each slice, image projections were generated from approximately 10-μm-thick slabs at the upper and lower surfaces. These projections were thresholded to generate tissue masks delineating the tissue boundaries and internal cavities, predominantly the third ventricle. The masks were convolved with a Gaussian kernel to generate surface feature maps for registration. Corresponding feature maps from the lower surface of each slice and the upper surface of the next slice were registered across all 19 interfaces between adjacent slices. Initial alignment was performed manually using translation and rotation, guided by annotated brain-region maps and the surface features, followed by non-linear B-spline registration.

The resulting 19 displacement fields were used to assemble the 20 slices into an entire hypothalamic volume. To limit excessive deformation, the B-spline displacement components were multiplied by 0.7, and the deformation fields were Gaussian-smoothed before application. This procedure improved inter-slice continuity while minimizing distortion of anatomical structures within individual slices.

Inter-slice alignment was assessed using optical-flow-based feature displacement analysis, yielding an estimated median reconstruction-associated displacement of approximately 19.2 μm after subtracting the within-tissue baseline (21.40 − 2.23 μm), corresponding to less than two cell-body diameters (Fig. S21). The reconstructed volume spanned approximately 3.5 × 2.3 × 2.4 mm.

#### Vessel extraction

Vessels were extracted from negative contrast in the DAPI channel (Fig. 3A; Fig. S17). In our tissue clearing protocol (lipid-removal & RI match), the tissue was preserved instead of replacing by hydrogel. As a result, the tissue exhibited a diffuse fluorescent background in the DAPI channel, whereas blood vessels and cavities—having been thoroughly perfused—produced virtually no signal. This contrast was exploited to segment vessel structures. The extraction pipeline consisted of three main steps.

##### *Step 1: Preprocessing*

For each tile, DAPI intensity was summed over each xy plane to obtain an axial intensity profile. The longest contiguous z interval over which the absolute gradient remained below threshold was retained, and intensities within this interval were scaled linearly with depth. Non-tissue regions in each plane (background areas with low DAPI signal) was masked by intensity thresholding and connected-component filtering. Images were inverted and downsampled fourfold in x and y, giving approximately isotropic voxels (0.708 × 0.708 × 0.700 μm). Within tissue regions, local intensity normalization was performed to produce a standardized image for subsequent vessel extraction.

##### *Step 2: Parallel detection of fine vessels and large cavities*

Fine vessels (Microvessels) were detected using a small-kernel 2D morphological top-hat transform, followed by Gaussian smoothing and 3D Frangi vesselness filtering. The enhanced image was binarized to yield a fine vessel mask. In parallel, large vessels and cavities were detected by applying a large-kernel top-hat transform, followed by direct binarization, connected-component volume filtering, and morphological closing to fill small gaps.

##### *Step 3: Skeletonization and graph construction*

The fine vessel binary mask was skeletonized, and a graph representation was constructed from the skeleton. Node radii were estimated from the Euclidean distance transform of the vessel mask. Broken endpoints were connected according to proximity, branch length, and directional alignment. Nodes within large vessel or cavity masks were removed from the graph, yielding the final fine vessel network. Large vessels and cavities were retained separately as binary masks.

All steps were performed on individual tiles and subsequently stitched into a whole-slice volume. During stitching, fine vessel graphs from adjacent tiles were merged by reciprocal best-match endpoint connection across tile boundaries, and large vessel masks were combined by maximum-intensity projection in overlapping regions. Straight chains of degree-2 nodes along tile boundaries were removed as edge artifacts. For visualization, the fine vessel radius plot and the large vessel/cavity masks were merged into a single volume. Only the fine vessel graph was used for soma–vessel distance analysis.

#### **Soma morphometry and distance to microvessels**

Soma volume was calculated from the number of voxels in each cell mask. The volume $V_i$ and equivalent spherical diameter $ESD_i$ were defined as

$$V_i = N_i \, \Delta x \, \Delta y \, \Delta z$$

$$ESD_i = \left(\frac{6V_i}{\pi}\right)^{\frac{1}{3}}$$

where $N_i$ is the number of voxels assigned to cell i, and $\Delta x$, $\Delta y$, and $\Delta z$ are the voxel dimensions. Soma–vessel distance was estimated as the minimum Euclidean distance from the soma centroid to a fine vessel skeleton node, minus the equivalent spherical radius of the soma:

$$d_i^{Soma-Vessel} = \min_j \| c_i - v_j \|_2 - \frac{ESD_i}{2}$$

where $c_i$ is the centroid of cell i and $v_j$ is the position of fine vessel skeleton node j. This size-adjusted distance is a measure of proximity to the vessel centerline. Negative values obtained after subtracting the equivalent soma radius were set to zero. Cells with a resulting distance of zero were excluded from the regional comparisons in Fig. 6G. Distances were summarized by cell type and brain region (Fig. 6E–I).

#### Global niche clustering

Spatial niches were identified from 3D cellular neighborhoods using two levels of clustering (Fig. 7A). For each annotated cell, neighboring cells within 60 μm were counted by cell type to form a neighborhood composition matrix. Cells with insufficient neighbors were excluded, reducing the dataset from approximately 1.59 million to 1.55 million cells. First-level clustering of this matrix identified 15 broad neighborhood groups, termed modules. Unassigned cells were excluded, leaving 1.54 million cells into subsequent analysis.

Neighborhood composition was then recalculated using a 40-μm radius, and cells within each module were clustered separately to identify finer groups, termed niches. This procedure yielded 228 niches. Niches were characterized by their neighborhood cell-type profiles, spatial distributions, and constituent cell types. Vessel features were not used to define modules or niches.

For each niche, cell count, cell-type proportions, median soma–vessel distance, and association with anatomical regions were summarized (Fig. 7B,C; Fig. S30). Neighborhood profiles were compared between niches by Pearson correlation. Regional enrichment was displayed as standardized residuals from the niche-by-region contingency table. Neuronal co-occurrence within Module 4 was assessed by correlations of neuronal-type representation across its niches (Fig. 7F).

Within each brain region, the fraction of variance in soma–vessel distance associated with niche identity was summarized by $\eta^2$, the between-niche sum of squares divided by the total sum of squares. This effect size was compared with the standard deviation of local vessel density in the same region (Fig. 7E).

$$\eta^2 = \frac{SS_{between}}{SS_{total}} = \frac{\sum_{k=1}^{K} n_k \left(\overline{d}_k - \overline{d}\right)^2}{\sum_{k=1}^{K} \sum_{i=1}^{n_k} \left(d_{k,i} - \overline{d}\right)^2}$$

#### Targeted niche clustering of MCH neurons

To characterize microenvironmental heterogeneity within a specific cell type, targeted niche clustering was performed using neighborhood composition profiles. For each melanin-concentrating hormone (MCH) neuron, neighboring cells within 40 μm were counted by cell type. MCH neurons were clustered using these neighborhood composition profiles. The resulting UMAP was colored by niche assignment, Cartpt expression, and the numbers of neighboring orexin and Tac2 neurons (Fig. 7G). Pearson correlations were calculated between *Cartpt* expression and the abundance of individual neighboring cell types (Fig. 7H).

For *Cartpt*-negative and *Cartpt*-positive MCH neurons in the LHA, the distance to the nearest orexin neuron was calculated in 3D. At each distance threshold, the percentage of MCH neurons with at least one orexin neuron within that distance was calculated separately for the two groups (Fig. 7J).

### Supplementary Figures

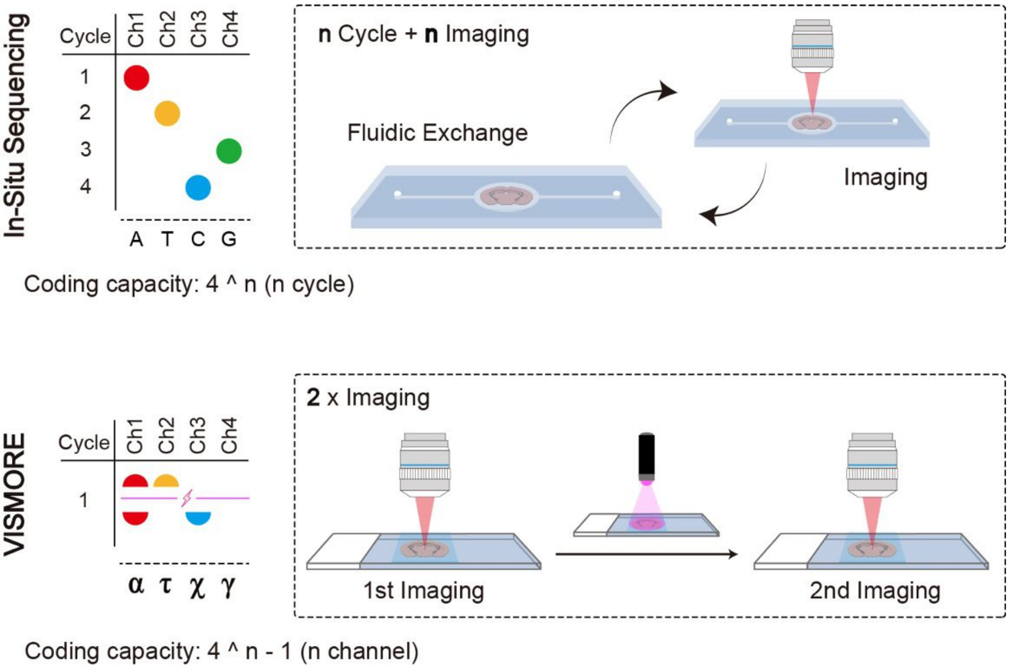


**Figure S1. Optically-triggered recoding for virtual in situ sequencing.** Comparison of conventional in situ sequencing and VISMORE. VISMORE reads four states per fluorescence channel from two images separated by photocleavage, without reagent exchange during readout. Four channels provide 255 possible barcodes after excluding the all-off state.

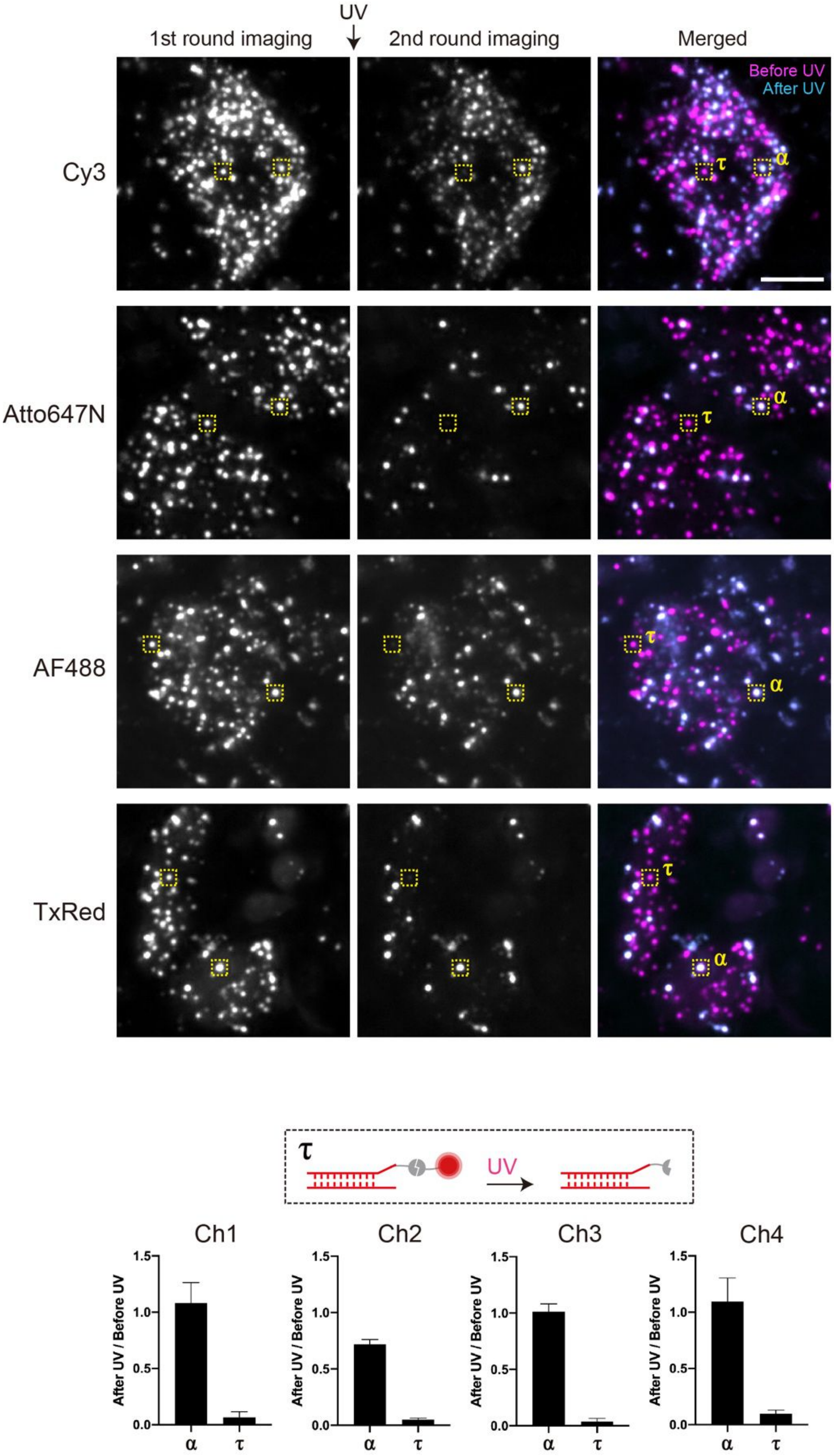


**Figure S2. Photocleavage of switch-off probes (state ‘τ’).** Fluorescence images before and after UV illumination show signal loss from switch-off probes (τ, 10) in four channels, with stable probes (α, 11) as controls. Merged images overlay the two acquisitions. Plots show the fluorescence intensity ratio after versus before illumination. Scale bar: 10 μm.

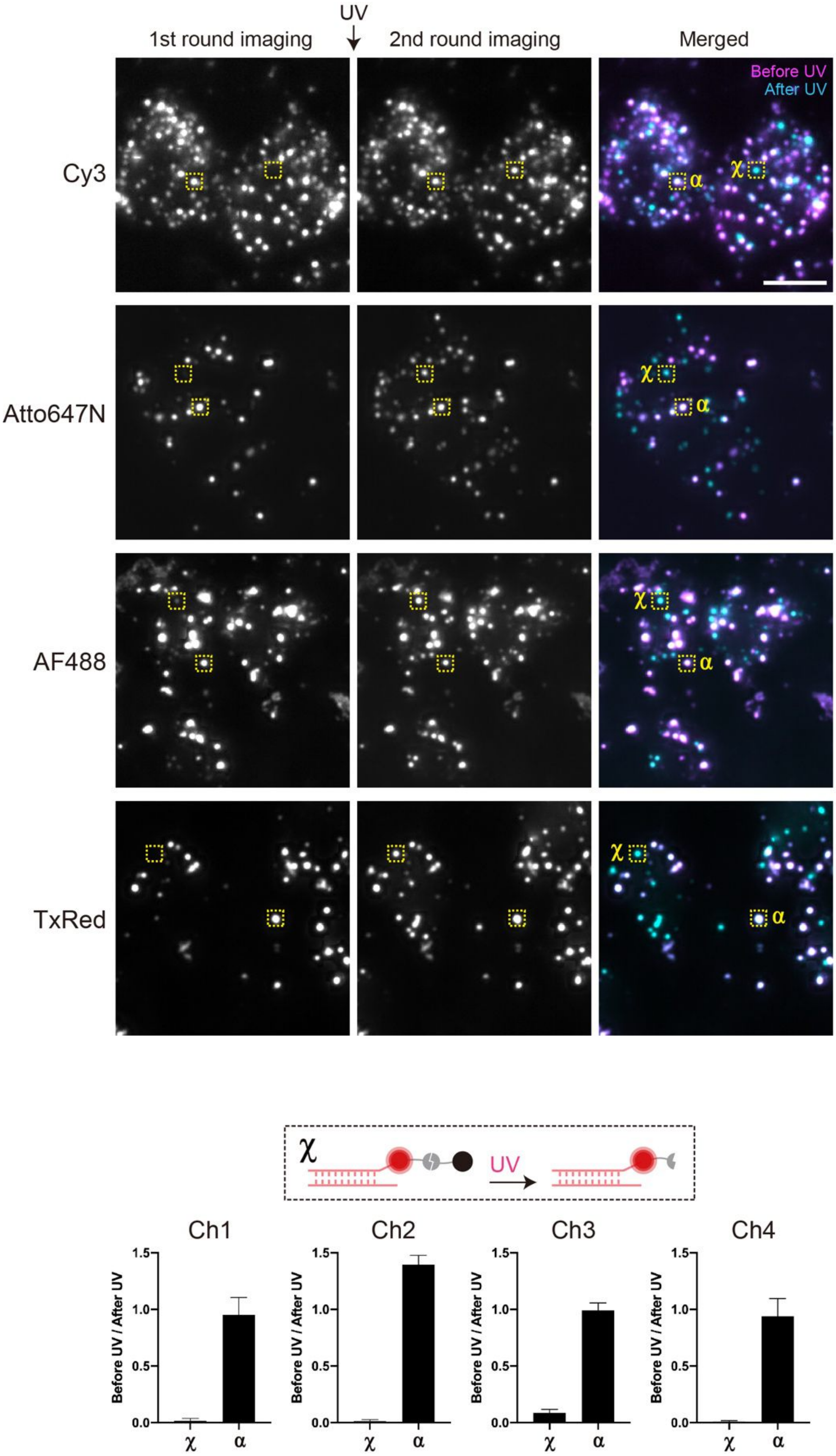


**Figure S3. Fluorescence recovery of switch-on probes (state ‘χ’).** Fluorescence images before and after UV illumination show signal recovery after removal of the photocleavable quencher from switch-on probes (χ, 01). Stable probes (α, 11) serve as controls in each channel. Plots show the fluorescence intensity ratio before versus after illumination. Scale bar: 10 μm.

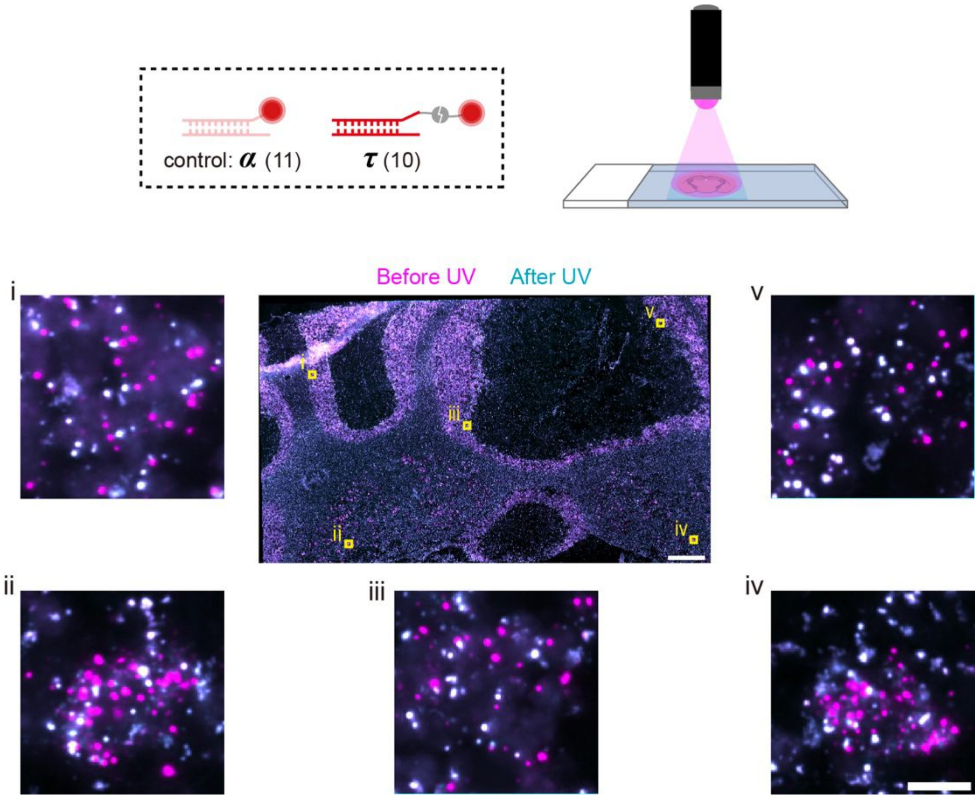


**Figure S4. Uniform photocleavage across a brain section.** Whole-section images and enlarged views of five regions (i–v) compare stable probes (α, 11) and turn-off probes (τ, 10) before and after UV illumination. Signal retention and loss are shown at different positions across the section. Scale bar: 300 μm (overview image); 10 μm (insets i-v).

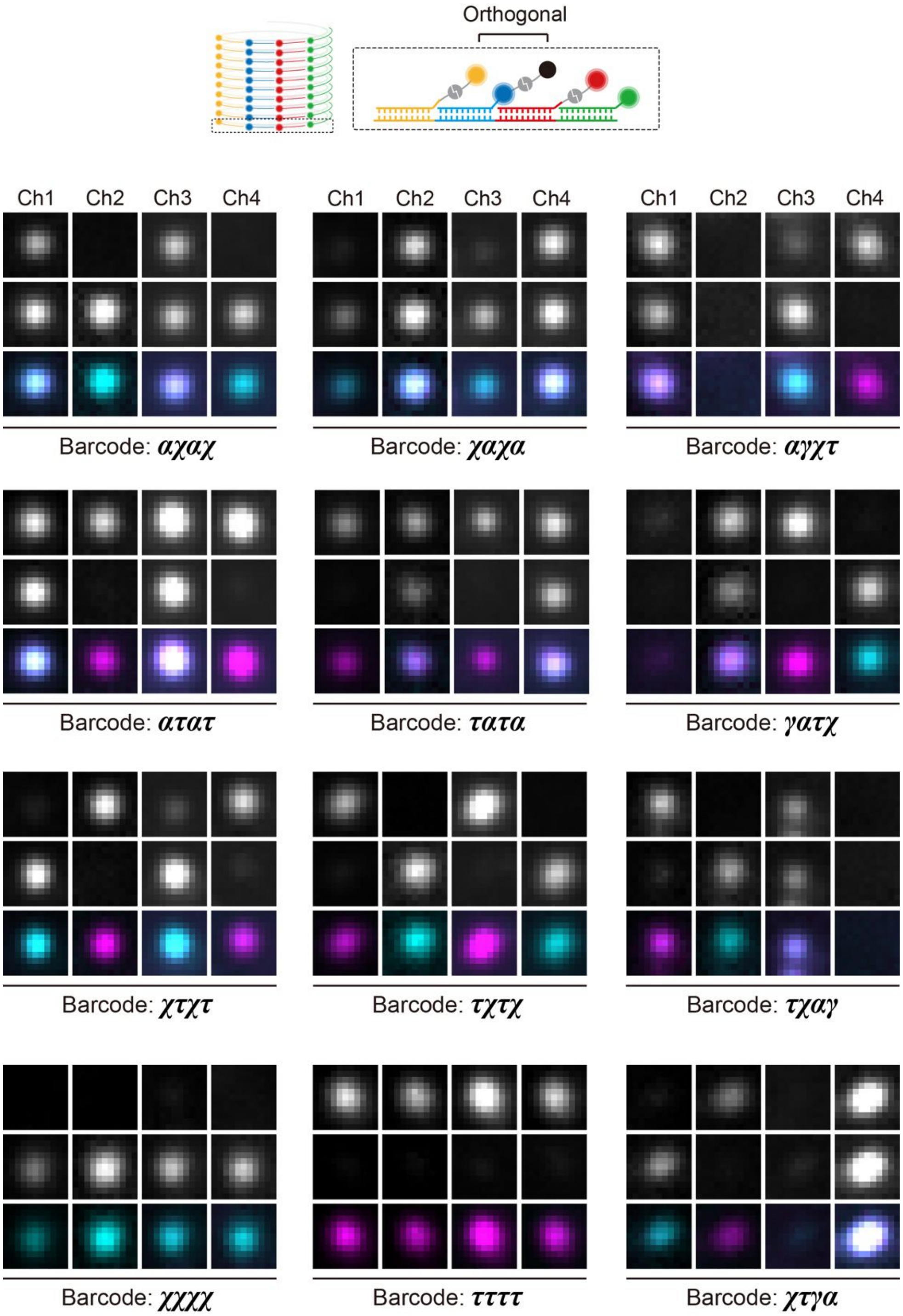


**Figure S5. Optical states across barcode segments.** Representative amplicons carrying different combinations of the four optical states are shown before and after photocleavage. Separate channels and merged images show the state transitions of individual barcode segments.

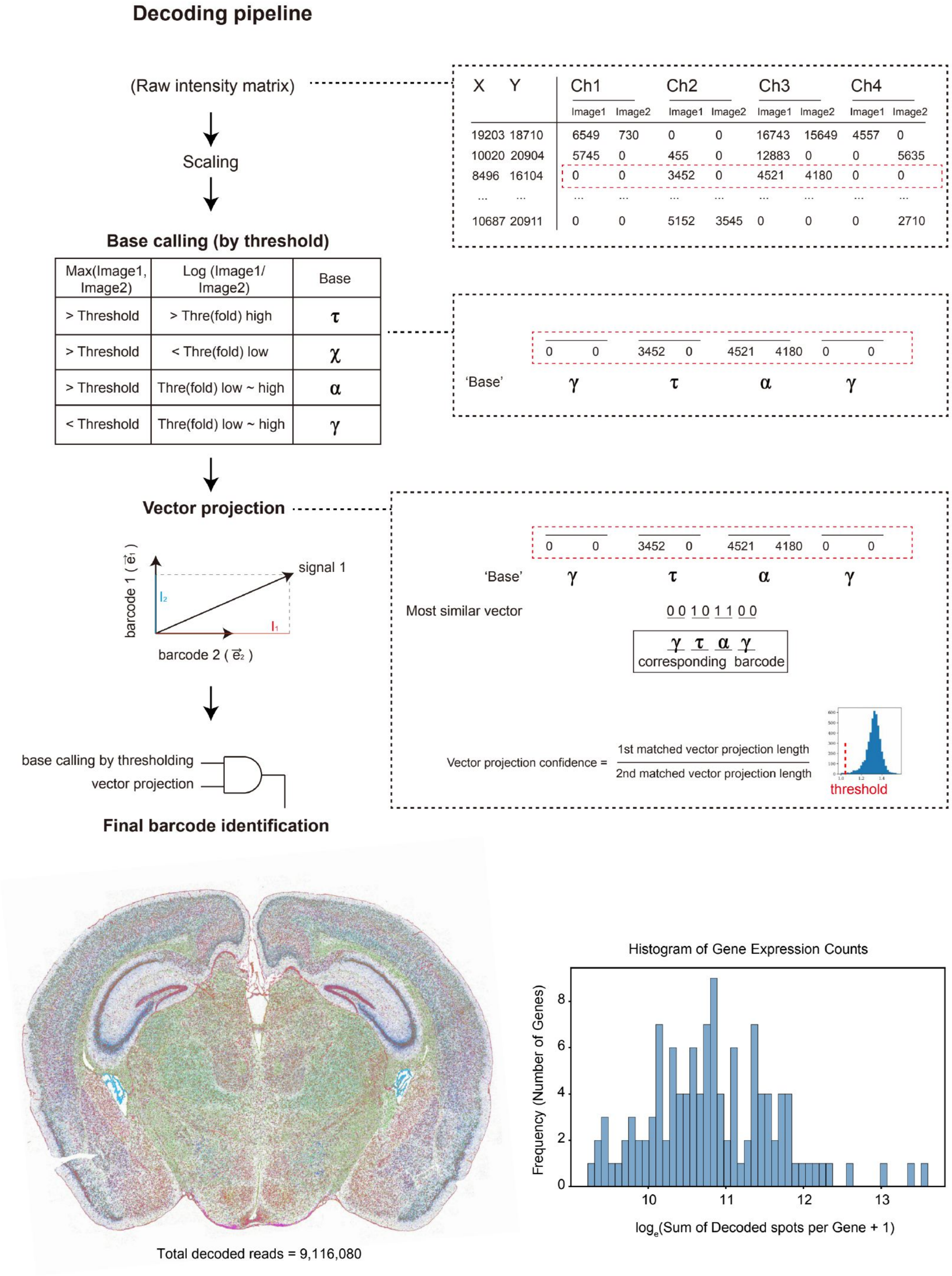



| X | Y | Ch1 | | Ch2 | | Ch3 | | Ch4 | |
|---|---|---|---|---|---|---|---|---|---|
| | | Image1 | Image2 | Image1 | Image2 | Image1 | Image2 | Image1 | Image2 |
| 19203 | 18710 | 6549 | 730 | 0 | 0 | 16743 | 15649 | 4557 | 0 |
| 10020 | 20904 | 5745 | 0 | 455 | 0 | 12883 | 0 | 0 | 5635 |
| 8496 | 16104 | 0 | 0 | 3452 | 0 | 4521 | 4180 | 0 | 0 |
| ... | ... | ... | ... | ... | ... | ... | ... | ... | ... |
| 10687 | 20911 | 0 | 0 | 5152 | 3545 | 0 | 0 | 0 | 2710 |

**Base calling (by threshold)**

| Max(Image1, Image2) | Log (Image1/Image2) | Base |
|---|---|---|
| > Threshold | > Thre(fold) high | τ |
| > Threshold | < Thre(fold) low | χ |
| > Threshold | Thre(fold) low ~ high | α |
| < Threshold | Thre(fold) low ~ high | γ |



**Figure S6. VISMORE gene-calling workflow.** Spot intensities from four channels and two imaging acquisitions are scaled and decoded by threshold-based state calling and vector projection. The combined assignments identify each spot against the codebook. The resulting spatial map and per-gene count distribution summarize 9,116,080 decoded transcripts.

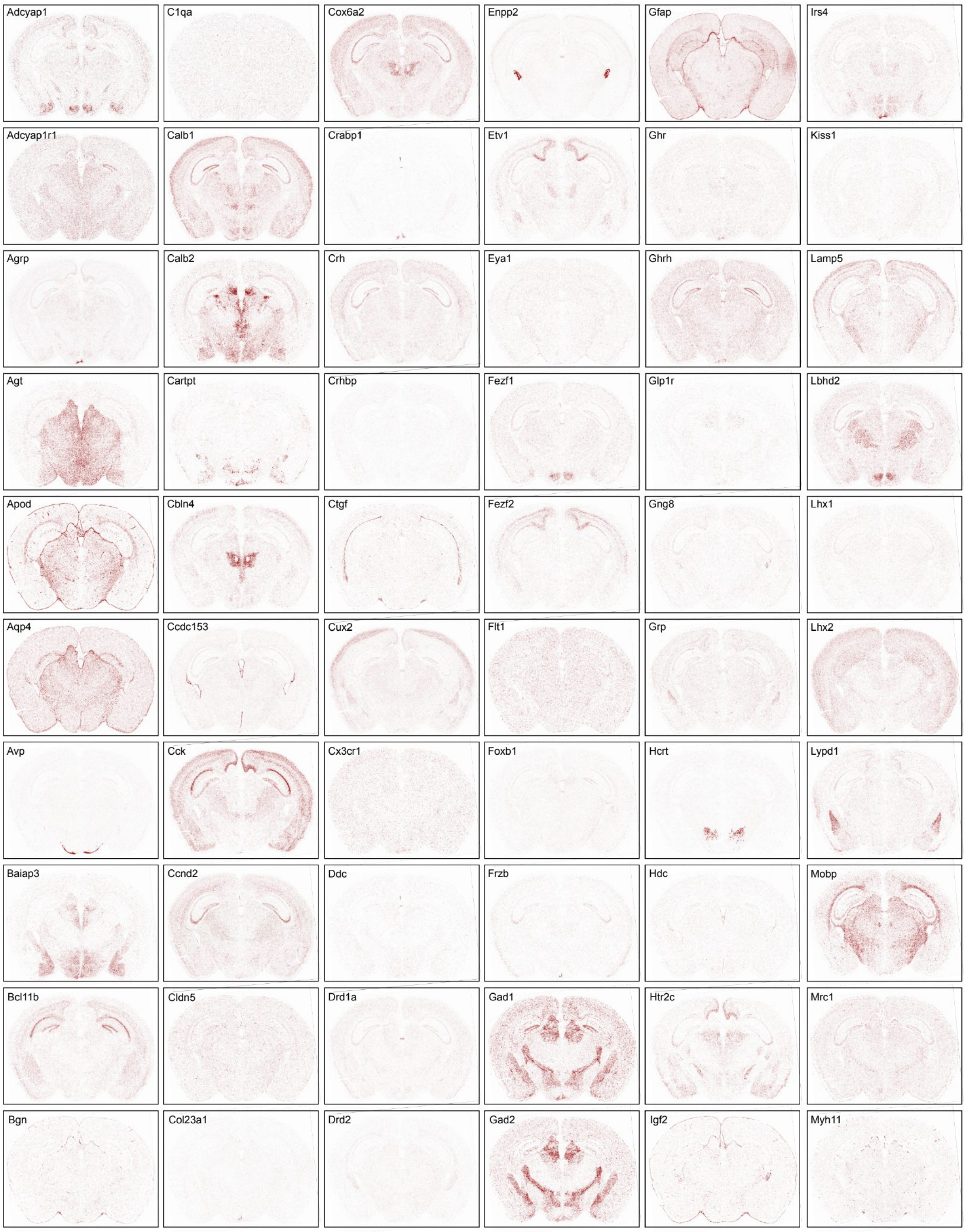

Adcyap1
C1qa
Cox6a2
Enpp2
Gfap
Irs4
Adcyap1r1
Calb1
Crabp1
Etv1
Ghr
Kiss1
Agrp
Calb2
Crh
Eya1
Ghrh
Lamp5
Agt
Cartpt
Crhbp
Fezf1
Glp1r
Lbhd2
Apod
Cbln4
Ctgf
Fezf2
Gng8
Lhx1
Aqp4
Ccdc153
Cux2
Flt1
Grp
Lhx2
Avp
Cck
Cx3cr1
Foxb1
Hcrt
Lypd1
Baiap3
Ccnd2
Ddc
Frzb
Hdc
Mobp
Bcl11b
Cldn5
Drd1a
Gad1
Htr2c
Mrc1
Bgn
Col23a1
Drd2
Gad2
Igf2
Myh11

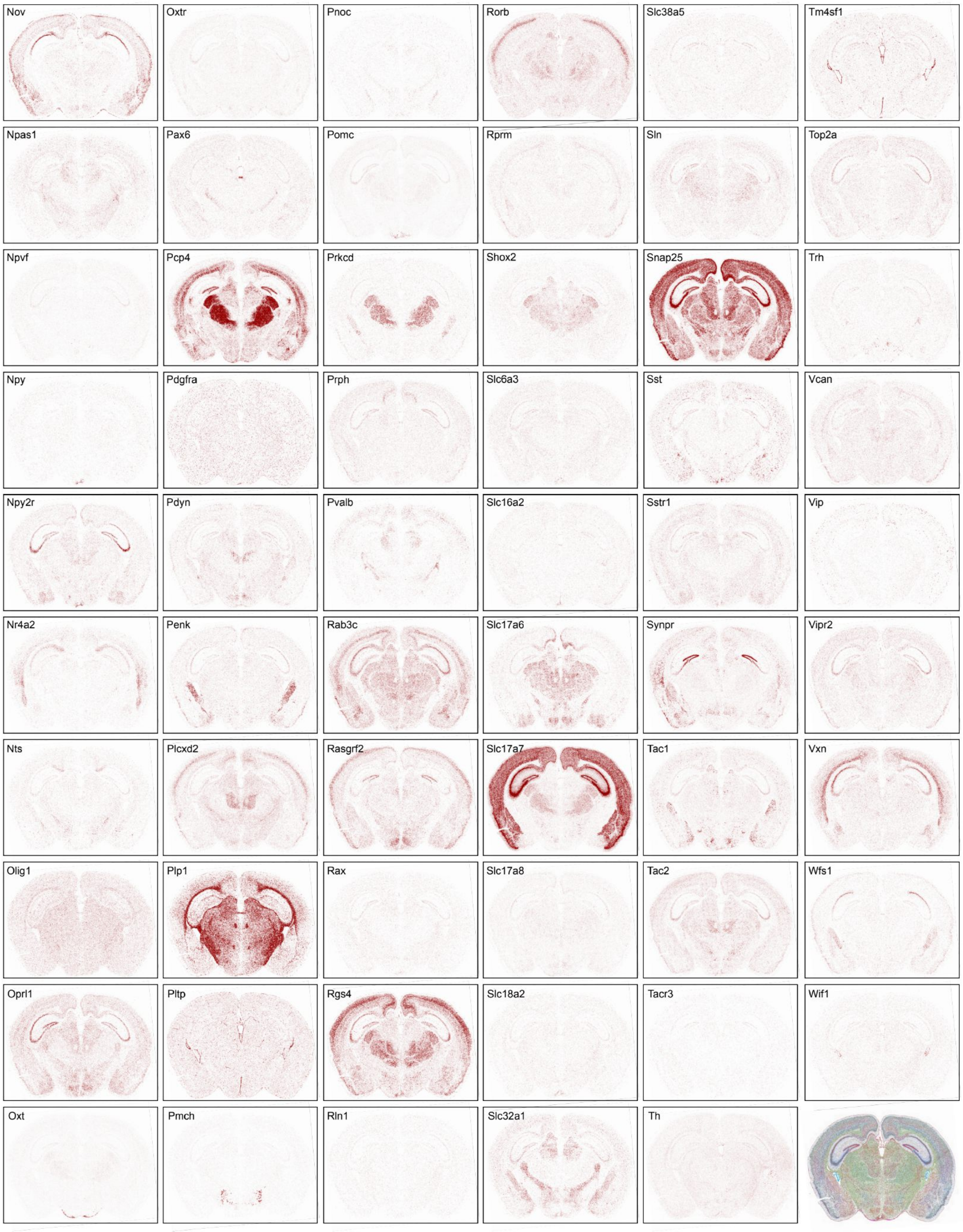


**Figure S7. Spatial expression map in a mouse brain section with a 119-gene panel.** Each panel shows decoded transcript positions for the indicated gene in the same coronal mouse brain section.

Same animal, Same 119-gene panel, different bregman position

Sample with blank target | Positive control

Blank barcode 1

**τχτγ** ---------- 10-01-10-00 ----- *Avp*

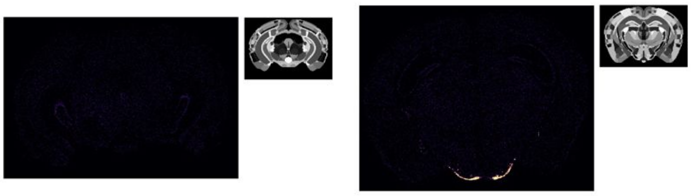

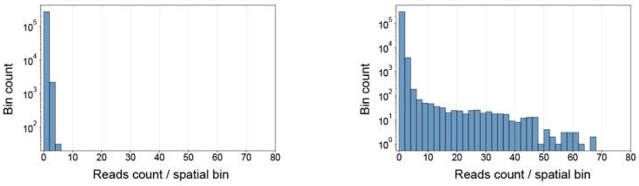


False detection frequency (**τχτγ**) = **0.084 count / spatial bin**
Sum (**τχτγ**) / Sum (All other 118 barcode) = **0.373%**
Sum (**τχτγ**) / Sum (Hamming<=2 barcode) = **1.360%**

Blank barcode 2

**ταττ** ---------- 10-11-10-10 ----- *Hcrt*

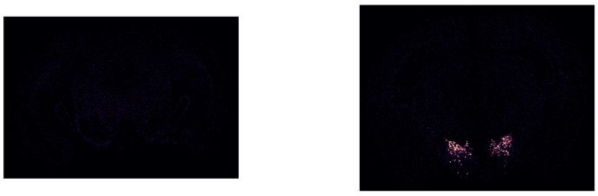

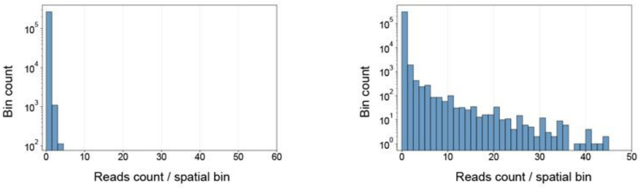


False detection frequency (**ταττ**) = **0.059 count / spatial bin**
Sum (**ταττ**) / Sum (All other 118 barcode) = **0.262%**
Sum (**ταττ**) / Sum (Hamming<=2 barcode) = **1.140%**

Blank barcode 3

**τταχ** ---------- 10-10-11-01 ----- *Pmch*

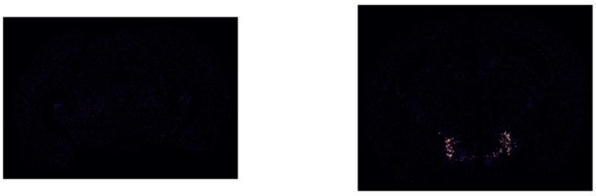

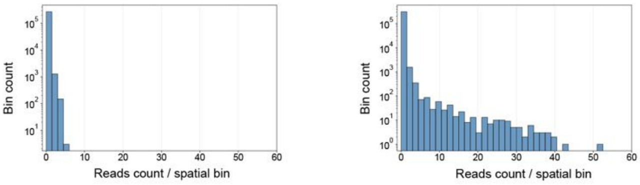


False detection frequency (**τταχ**) = **0.058 count / spatial bin**
Sum (**τταχ**) / Sum (All other 118 barcode) = **0.259%**
Sum (**τταχ**) / Sum (Hamming<=2 barcode) = **0.972%**

**Figure S8. Quantification of false-detection levels.** This measurement used regionally absent hypothalamic genes as internal negative controls. Spatial transcript maps (top) and read-count histograms across spatial bins (bottom; 16.25 µm × 16.25 µm, approximating single-cell size) for *Avp* (τχτγ), *Hcrt* (ταττ), and *Pmch* (τταχ) in a posterior coronal section lacking the hypothalamus (left, sample with blank target) and a hypothalamus-containing section (right, positive control) from the same mouse processed with the identical 119-gene panel. Summary metrics below each pair indicate the mean false-detection frequency per spatial bin and false-detection proportions relative to all other 118 barcodes or barcodes within Hamming distance $\leq 2$.

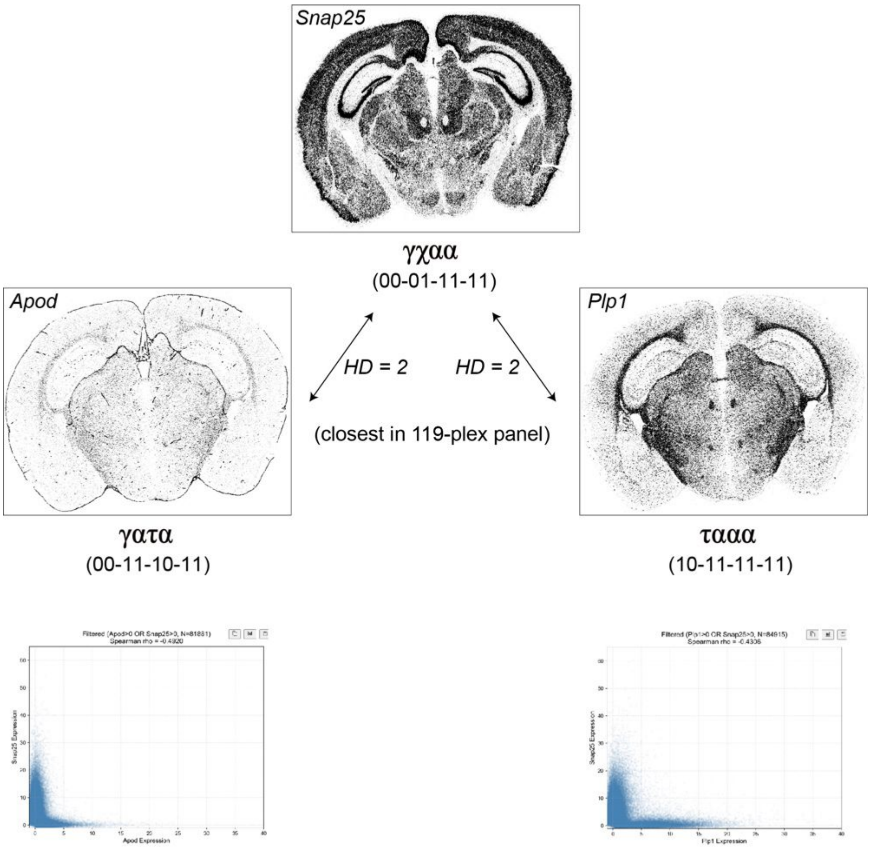


**Figure S9. Barcode separation and single-cell mutual exclusivity at the minimum Hamming distance.** Whole-section spatial transcript maps (top and middle) of the neuronal marker *Snap25* (γχαα, 00-01-11-11) and its two closest barcodes in the 119-gene codebook at Hamming distance (HD) = 2, targeting the non-neuronal markers *Apod* (γατα, 00-11-10-11) and *Plp1* (τααα, 10-11-11-11). Single-cell expression scatter plots (bottom) compare transcript counts across segmented cells expressing at least one transcript of either gene for *Snap25* versus *Apod* (left; N = 81,881 cells, Spearman's $\rho$ = -0.4920) and *Snap25* versus *Plp1* (right; N = 84,915 cells, Spearman's $\rho$ = -0.4306).

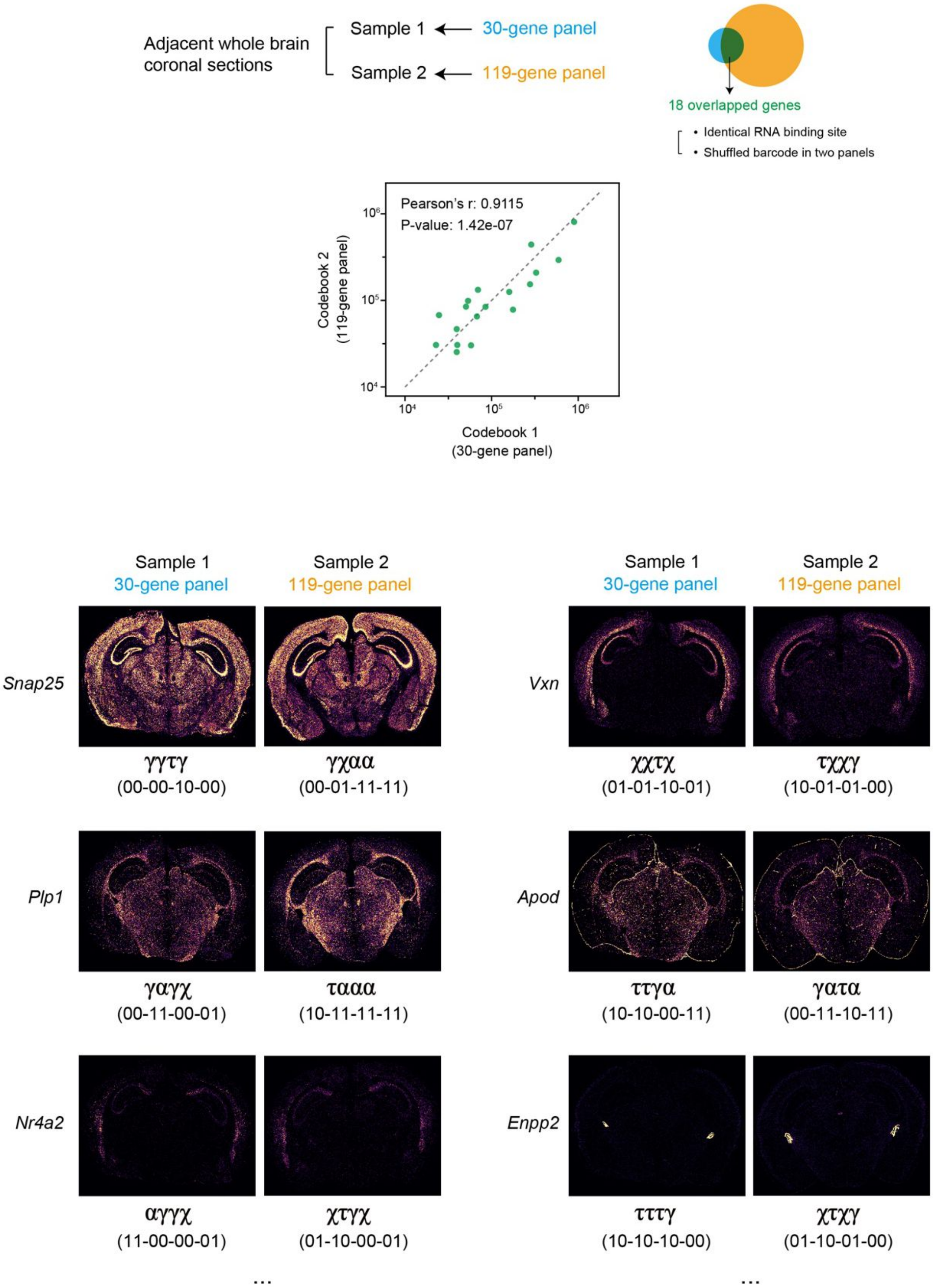


**Figure S10. Barcode reassignment and cross-panel concordance using shuffled barcodes.** Experimental design (top) comparing adjacent coronal mouse brain sections profiled with 30-gene (Sample 1) and 119-gene (Sample 2) panels sharing 18 overlapping genes with identical RNA-binding sites and shuffled barcodes. Scatter plot (middle) compares whole-section decoded transcript counts for the 18 shared genes between Codebook 1 and Codebook 2 (two-sided Pearson's $r = 0.9115$, $P = 1.42 \times 10^{-7}$). Representative spatial transcript maps (bottom)

show side-by-side distributions and assigned barcodes for six shared genes (*Snap25*, *Vxn*, *Plp1*, *Apod*, *Nr4a2*, and *Enpp2*) across the adjacent sections.

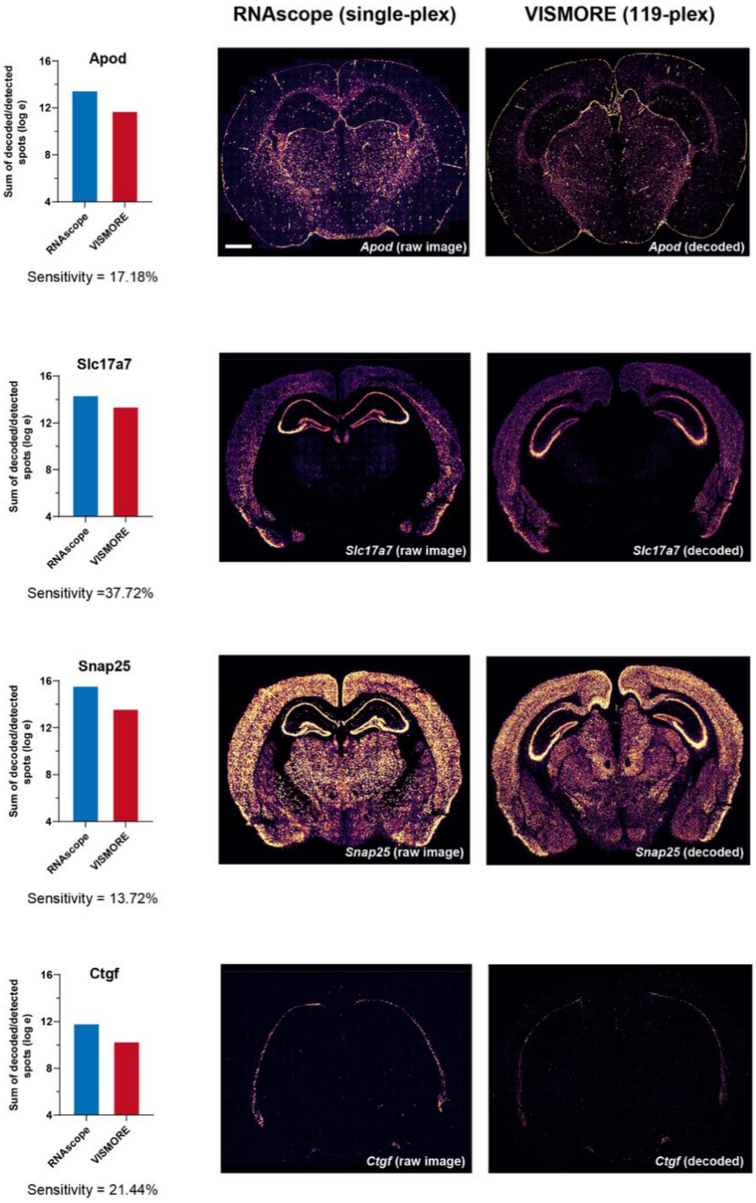


**Figure S11. Comparison of VISMORE and RNAscope.** Images and transcript maps compare single-plex RNAscope with multiplexed VISMORE for *Apod*, *Slc17a7*, *Snap25* and *Ctgf*. Bar plots show total detected spot counts on a natural-log scale. The percentages indicate VISMORE counts relative to RNAscope for each gene. Scale bar: 1 mm.

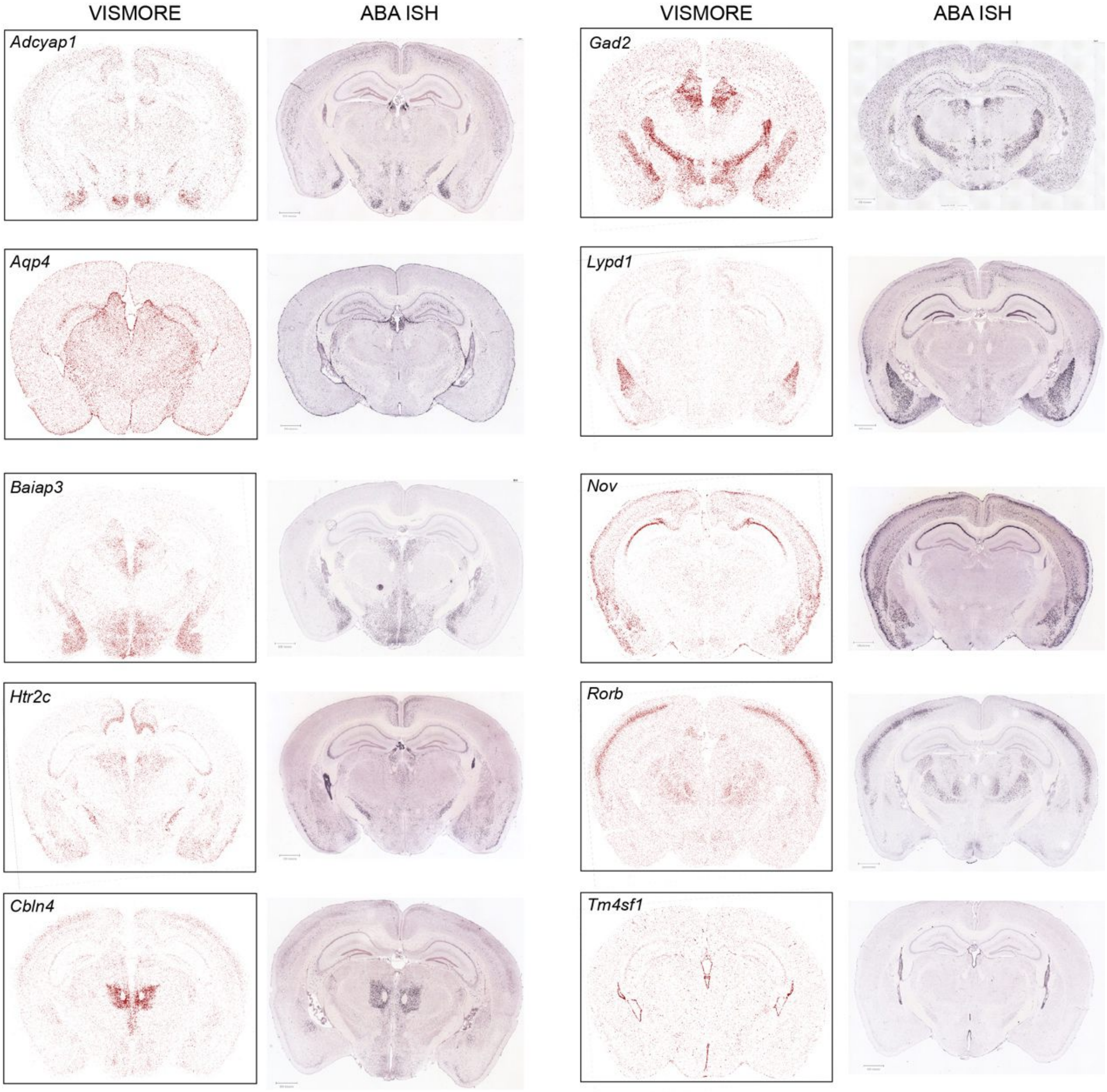


**Figure S12. Comparison with Allen Brain Atlas in situ hybridization.** VISMORE spatial transcript maps are shown alongside Allen Brain Atlas in situ hybridization images for ten representative genes. Paired coronal views compare their spatial expression patterns.

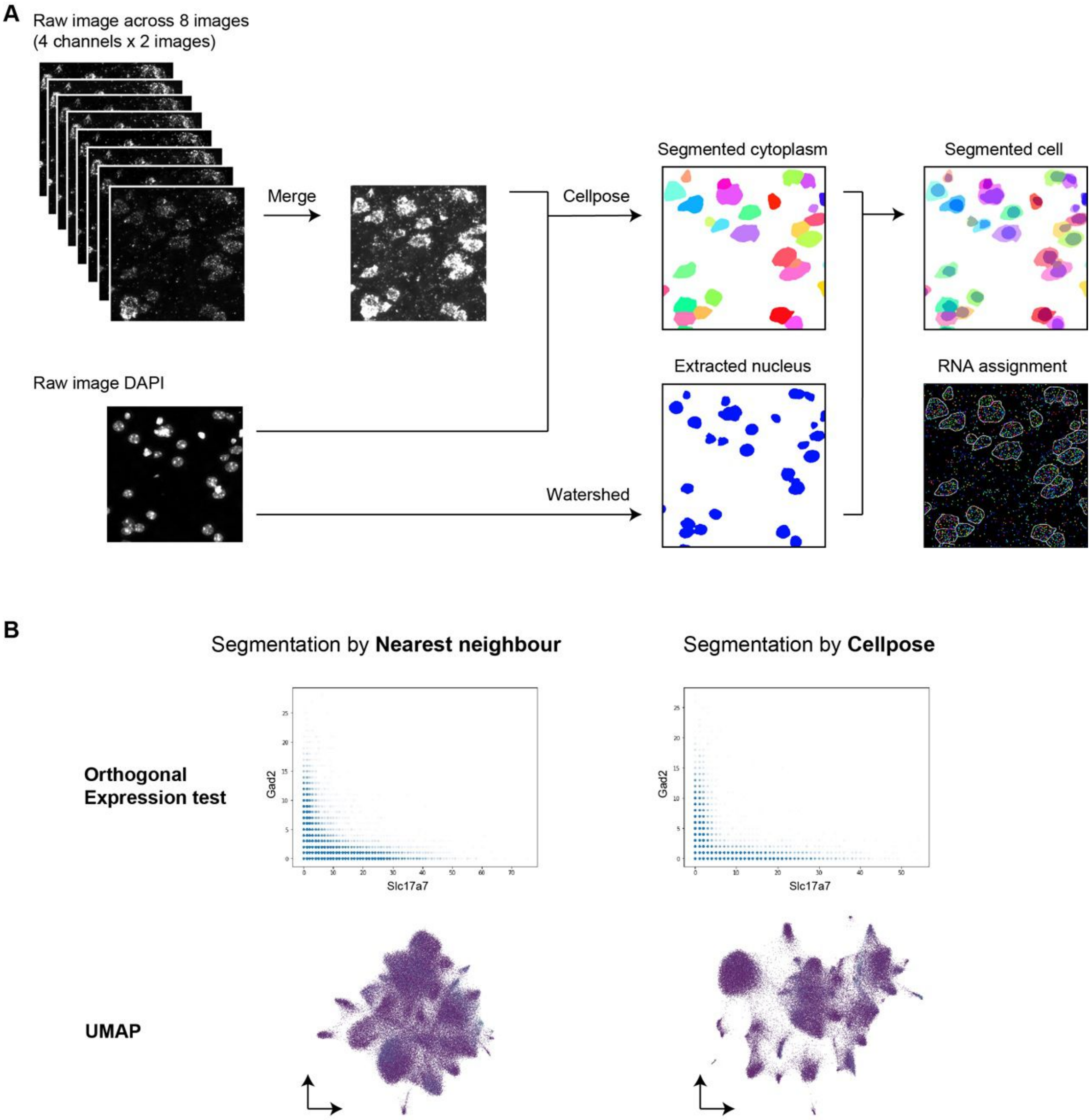


**Figure S13. Cell segmentation and transcript assignment.** (A) Combined RNA images are used for Cellpose segmentation, and DAPI images provide watershed-based nuclear masks for assigning transcripts to cells. (B) *Gad2* and *Slc17a7* expression and UMAP embeddings compare nearest-neighbor transcript assignment with assignment based on Cellpose masks.

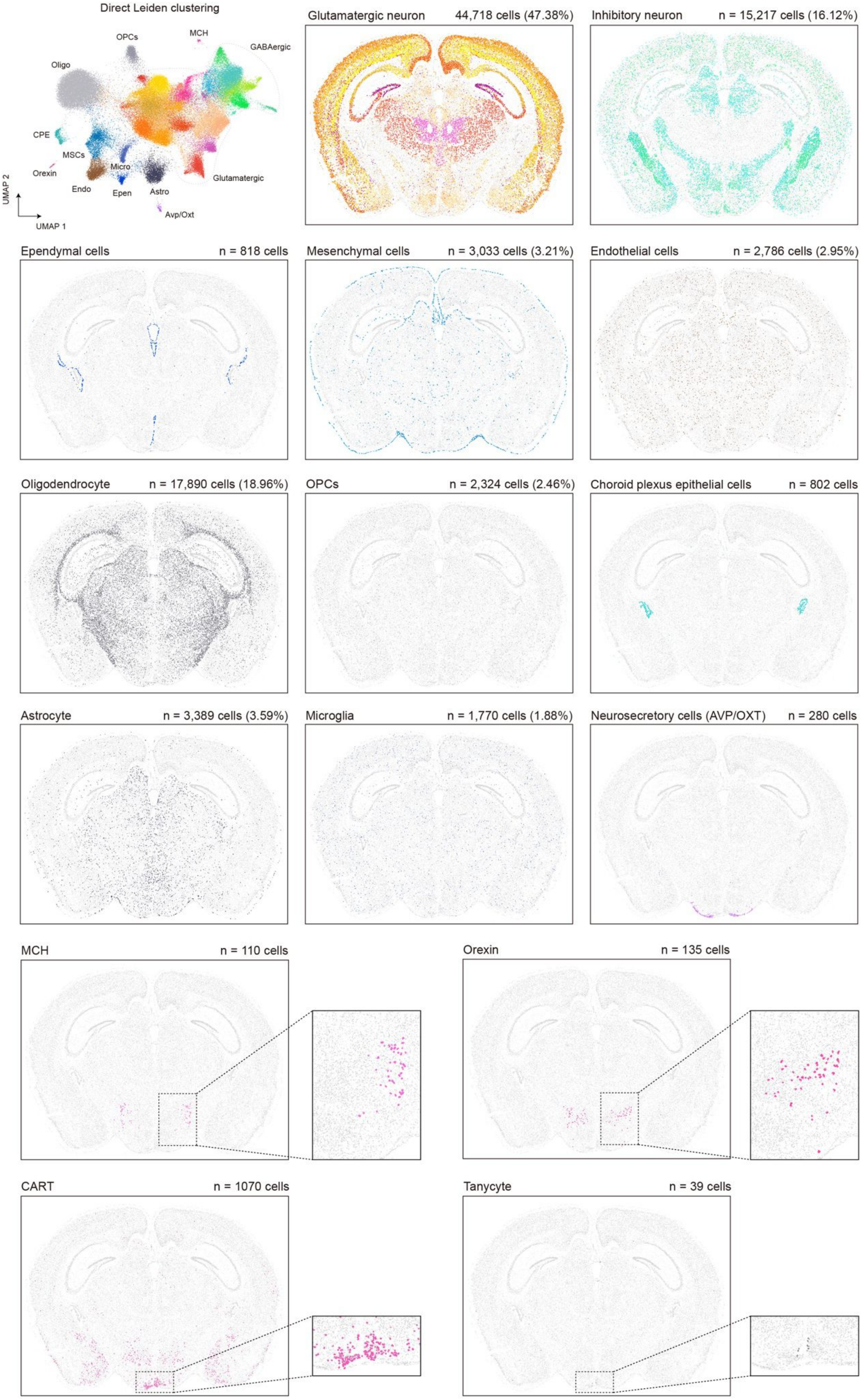

Direct Leiden clustering
OPCs
MCH
GABAergic
Oligo
CPE
MSCs
Micro
Orexin
Endo
Epen
Astro
Glutamatergic
Avp/Oxt
UMAP 2
UMAP 1
Glutamatergic neuron 44,718 cells (47.38%)
Inhibitory neuron n = 15,217 cells (16.12%)
Ependymal cells n = 818 cells
Mesenchymal cells n = 3,033 cells (3.21%)
Endothelial cells n = 2,786 cells (2.95%)
Oligodendrocyte n = 17,890 cells (18.96%)
OPCs n = 2,324 cells (2.46%)
Choroid plexus epithelial cells n = 802 cells
Astrocyte n = 3,389 cells (3.59%)
Microglia n = 1,770 cells (1.88%)
Neurosecretory cells (AVP/OXT) n = 280 cells
MCH n = 110 cells
Orexin n = 135 cells
CART n = 1070 cells
Tanycyte n = 39 cells

**Figure S14. Major cell populations in a brain section.** UMAP and spatial maps show neuronal, glial and stromal populations annotated using a single round of Leiden clustering. Cell counts and proportions are indicated for each population.

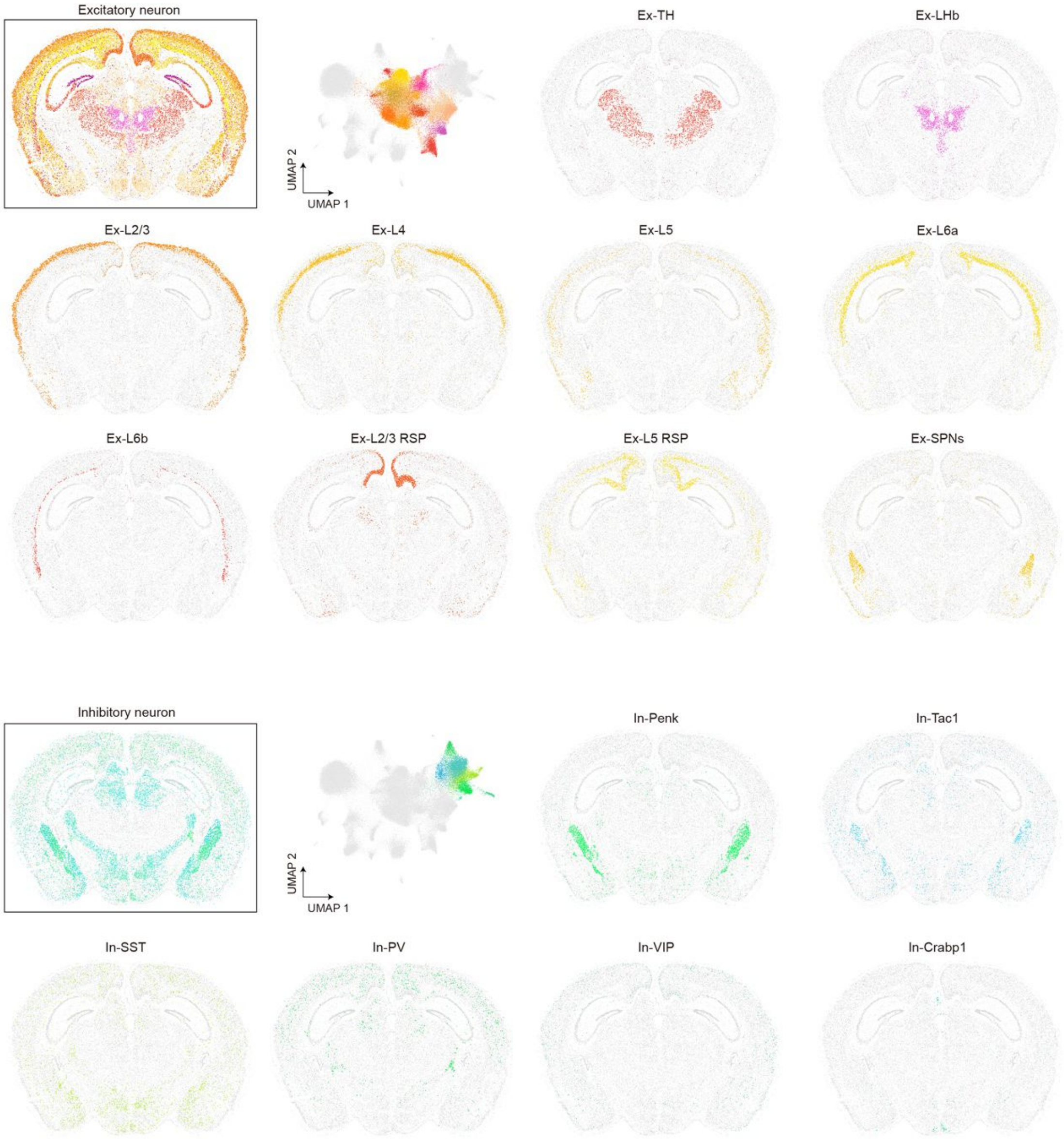


**Figure S15. Neuronal subtypes in a brain section.** UMAP embeddings and spatial maps show excitatory and inhibitory neuronal subtypes identified by direct Leiden clustering. The maps resolve cortical layers, retrosplenial populations and other anatomically localized neuronal groups.

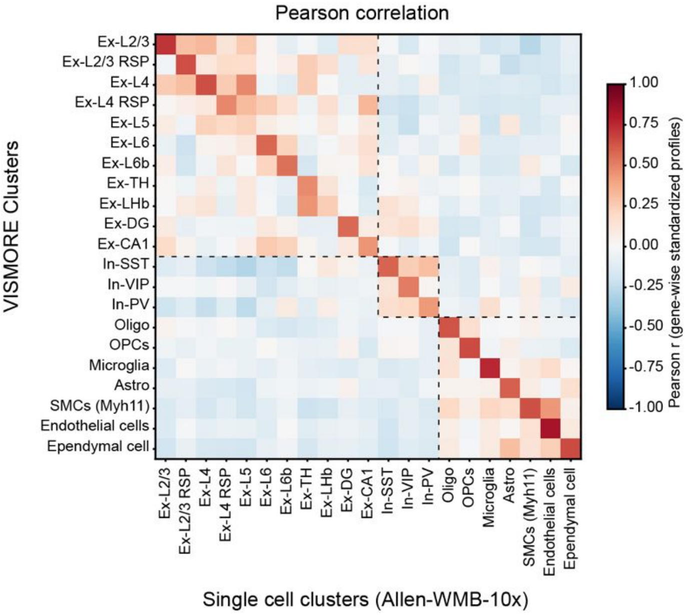


**Figure S16. Correlation of expression profiles between annotated VISMORE clusters and reference single-cell clusters.** Heatmap showing pairwise Pearson correlation coefficients (r) between annotated VISMORE clusters and corresponding Allen whole-mouse-brain 10x single-cell clusters (Allen-WMB-10x), computed from gene-wise standardized expression profiles across shared genes. Dashed boxes along the diagonal group major cell classes (excitatory neurons, inhibitory neurons, and non-neuronal cells).

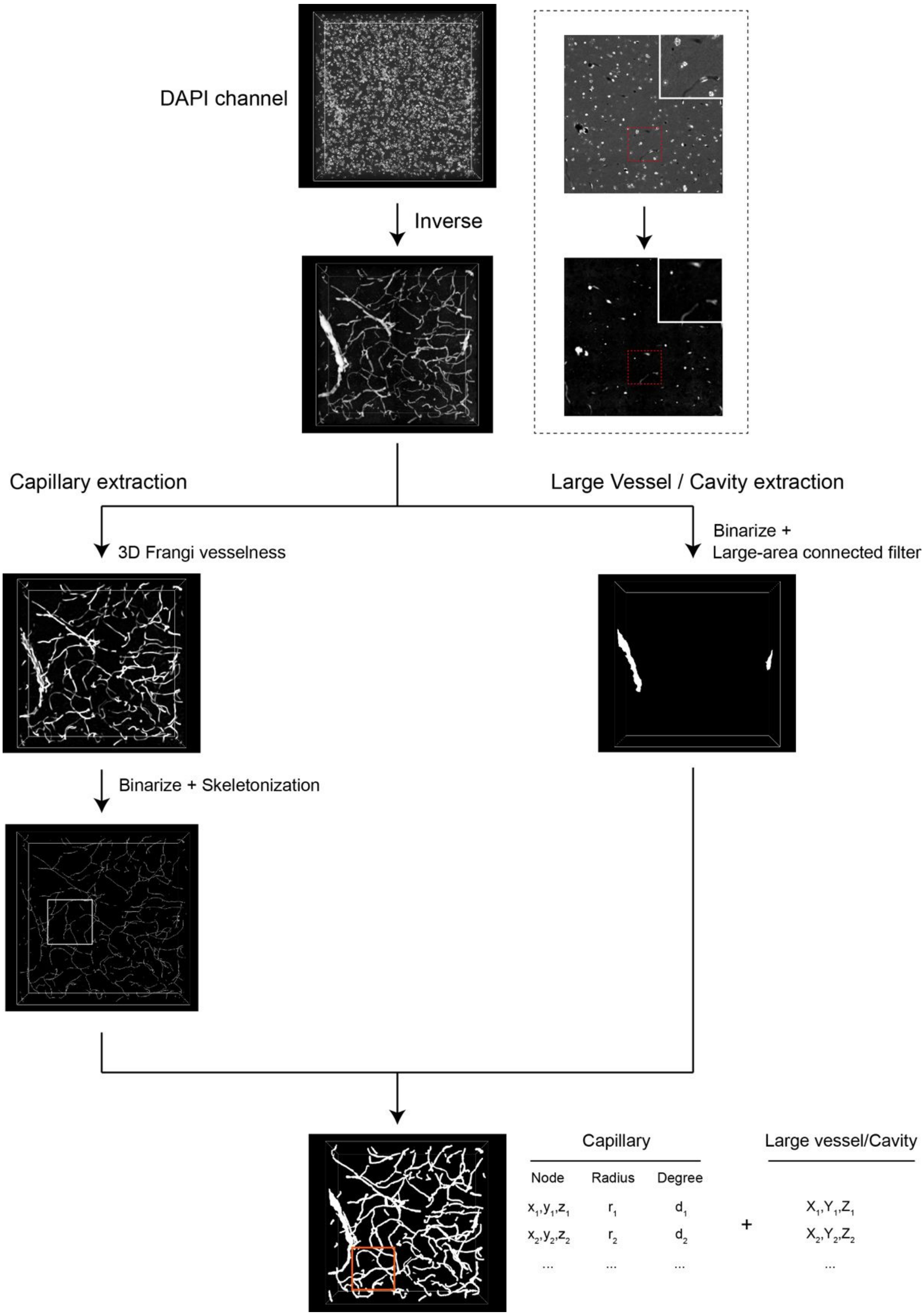


| Capillary | | | | Large vessel/Cavity |
|---|---|---|---|---|
| Node | Radius | Degree | | |
| $x_1,y_1,z_1$ | $r_1$ | $d_1$ | + | $X_1,Y_1,Z_1$ |
| $x_2,y_2,z_2$ | $r_2$ | $d_2$ | | $X_2,Y_2,Z_2$ |
| ... | ... | ... | | ... |

**Figure S17. Vascular extraction from the DAPI channel.** Inverted DAPI images are processed with a 3D Frangi filter, binarization and skeletonization to extract microvessel networks. Large vessels and cavities are identified separately by connected-component filtering. The microvessel output records node coordinates, radii and connectivity; large cavities are excluded from the microvessel analysis.

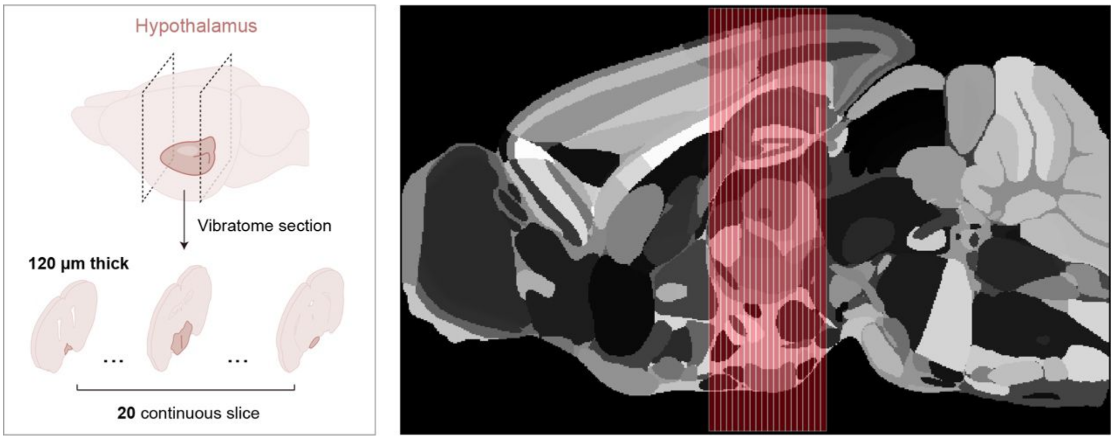


**Figure S18. Serial sectioning of the mouse brain covering hypothalamus region.** Schematic of serial coronal sectioning at 120 µm thickness. The sagittal atlas view marks the hypothalamic region sampled for volumetric reconstruction.

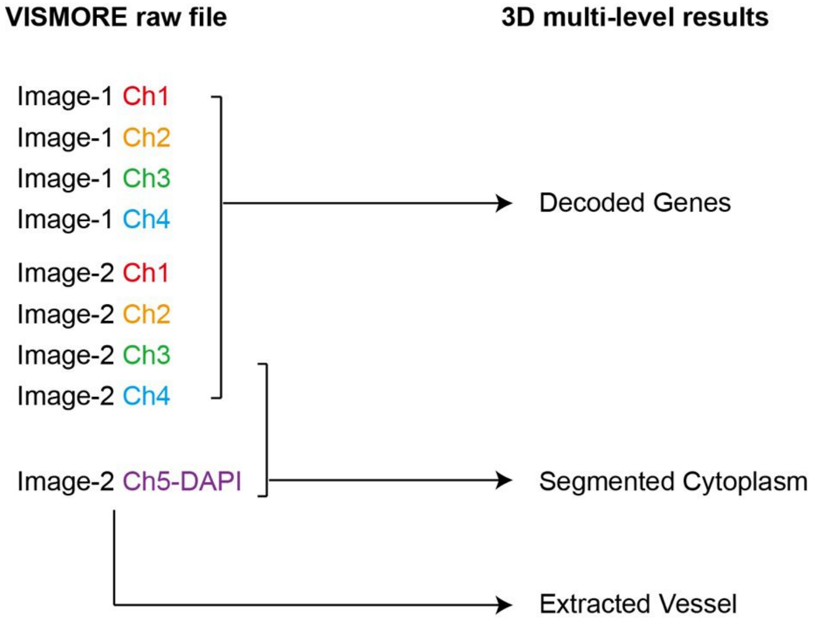


**Figure S19. Image inputs for multimodal reconstruction.** Four fluorescence channels acquired before and after photocleavage are used for gene decoding. The DAPI channel acquired with the second image set supplies nuclear and tissue morphology for cell segmentation and vascular extraction.

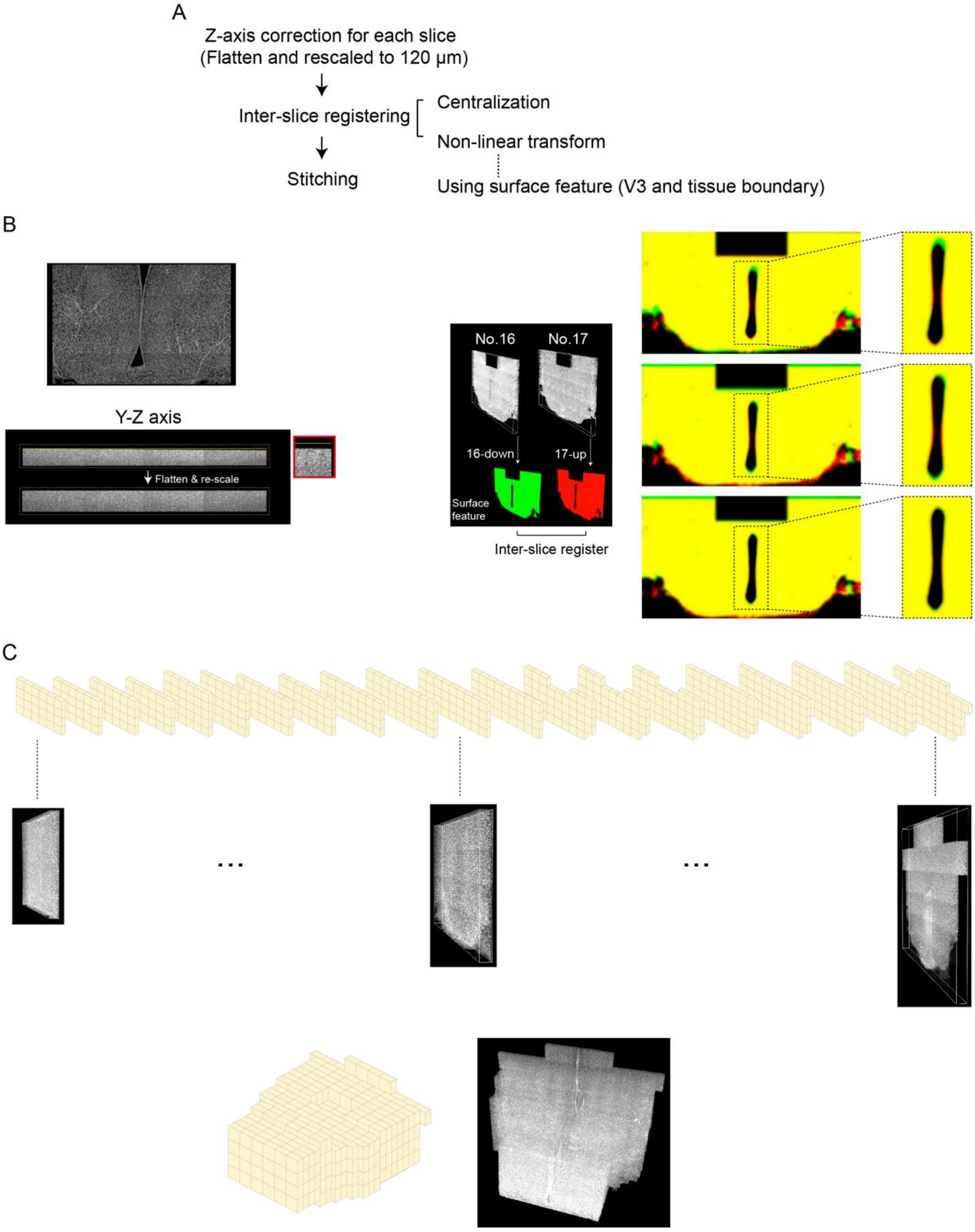


**Figure S20. Reconstruction from consecutive thick slices.** (A) Workflow for correcting slice geometry, registering adjacent slices and stitching the volume. (B) Slices are flattened and rescaled to 120 µm along the z-axis. Tissue boundaries and the third ventricle (V3) guide B-spline registration of adjacent surfaces. (C) Assembly of the registered slices into a continuous volume.

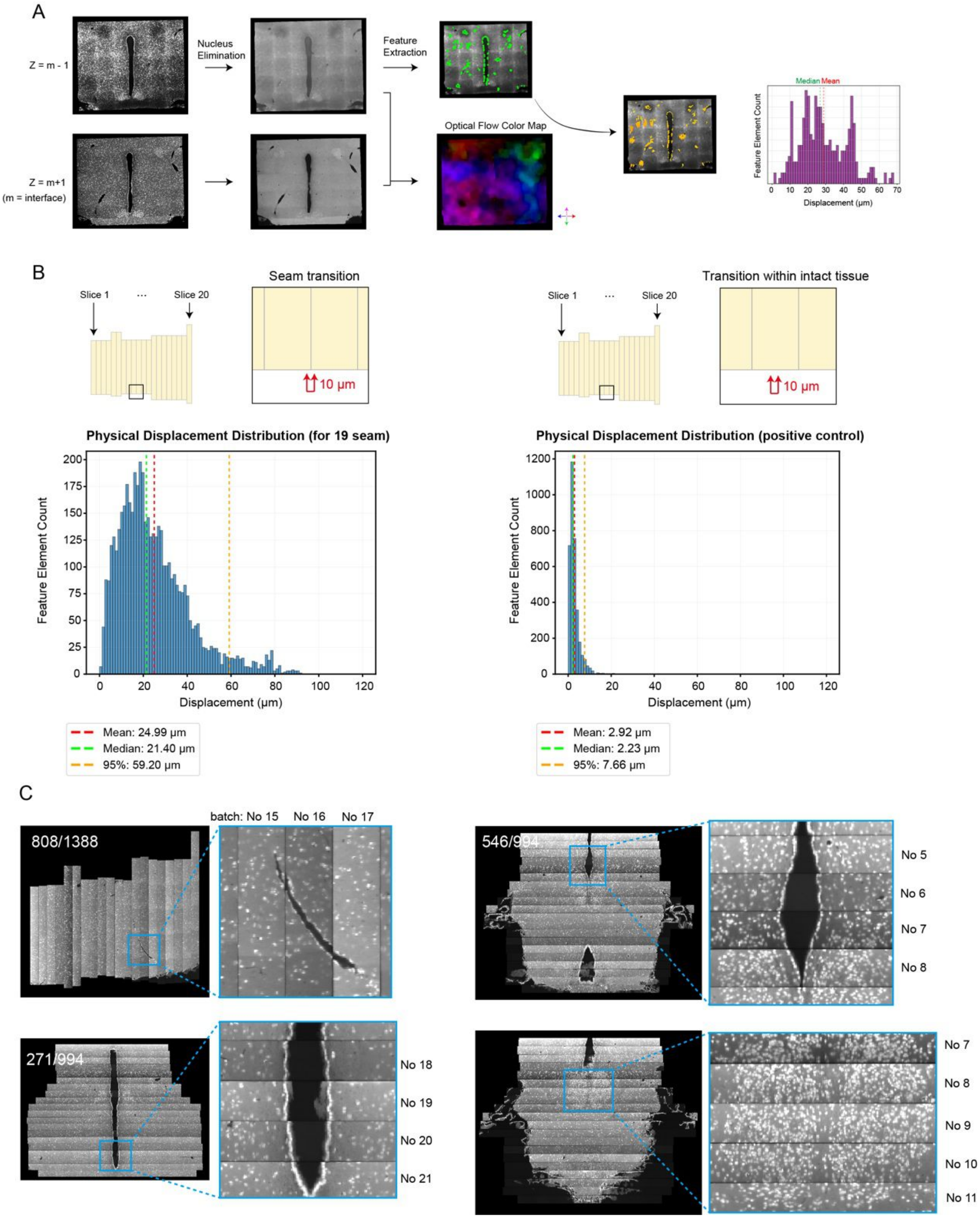


**Figure S21. Quantitative evaluation and visual inspection of inter-slice alignment across reconstructed slice boundaries.** (A) Workflow of optical-flow-based feature displacement analysis across an adjacent slice interface ($Z = m - 1$ and $Z = m + 1$). Punctate nuclear signals in the DAPI channel are suppressed to extract structural tissue features and compute dense optical-flow vectors, yielding an interface displacement distribution. (B) Schematics (top) and pooled physical displacement distributions (bottom) across a 10-μm axial transition spanning all 19 inter-slice seams (left; mean = 24.99 μm, median = 21.40 μm, 95th percentile = 59.20 μm) compared with a 10-μm axial step within intact slices as an internal baseline control (right;

mean = 2.92 μm, median = 2.23 μm, 95th percentile = 7.66 μm). Vertical dashed lines indicate the mean (red), median (green), and 95th percentile (orange). (C) Orthogonal views of the reconstructed DAPI volume showing structural continuity across consecutive slices. Enlarged boxed regions highlight continuous vascular lumens, the third ventricle, and tissue architecture at section boundaries; slice identifiers (No.) mark the contributing image stacks.

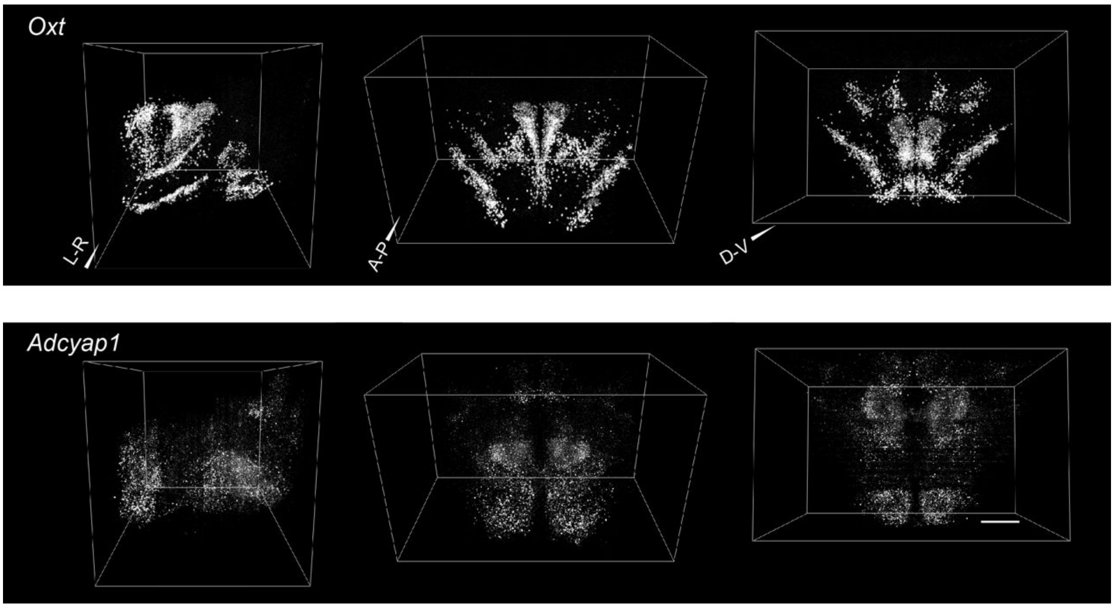


**Figure S22. Three views of reconstructed gene distributions.** Three views show the distributions of *Oxt* and *Adcyap1* transcripts in the reconstructed hypothalamus. Axes indicate the left–right, anterior–posterior and dorsal–ventral directions. Scale bars: 1 mm.

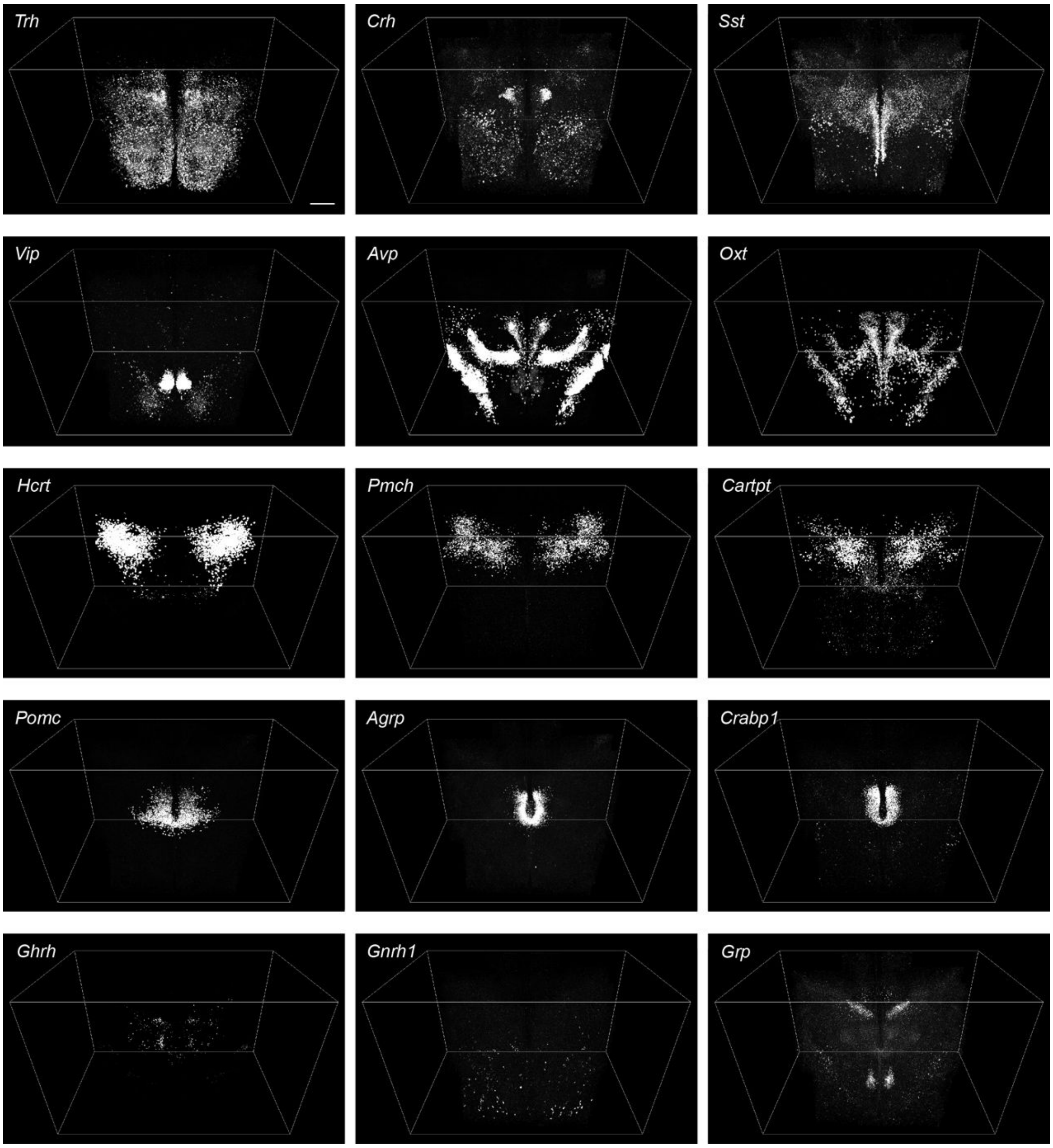

Trh
Crh
Sst
Vip
Avp
Oxt
Hcrt
Pmch
Cartpt
Pomc
Agrp
Crabp1
Ghrh
Gnrh1
Grp

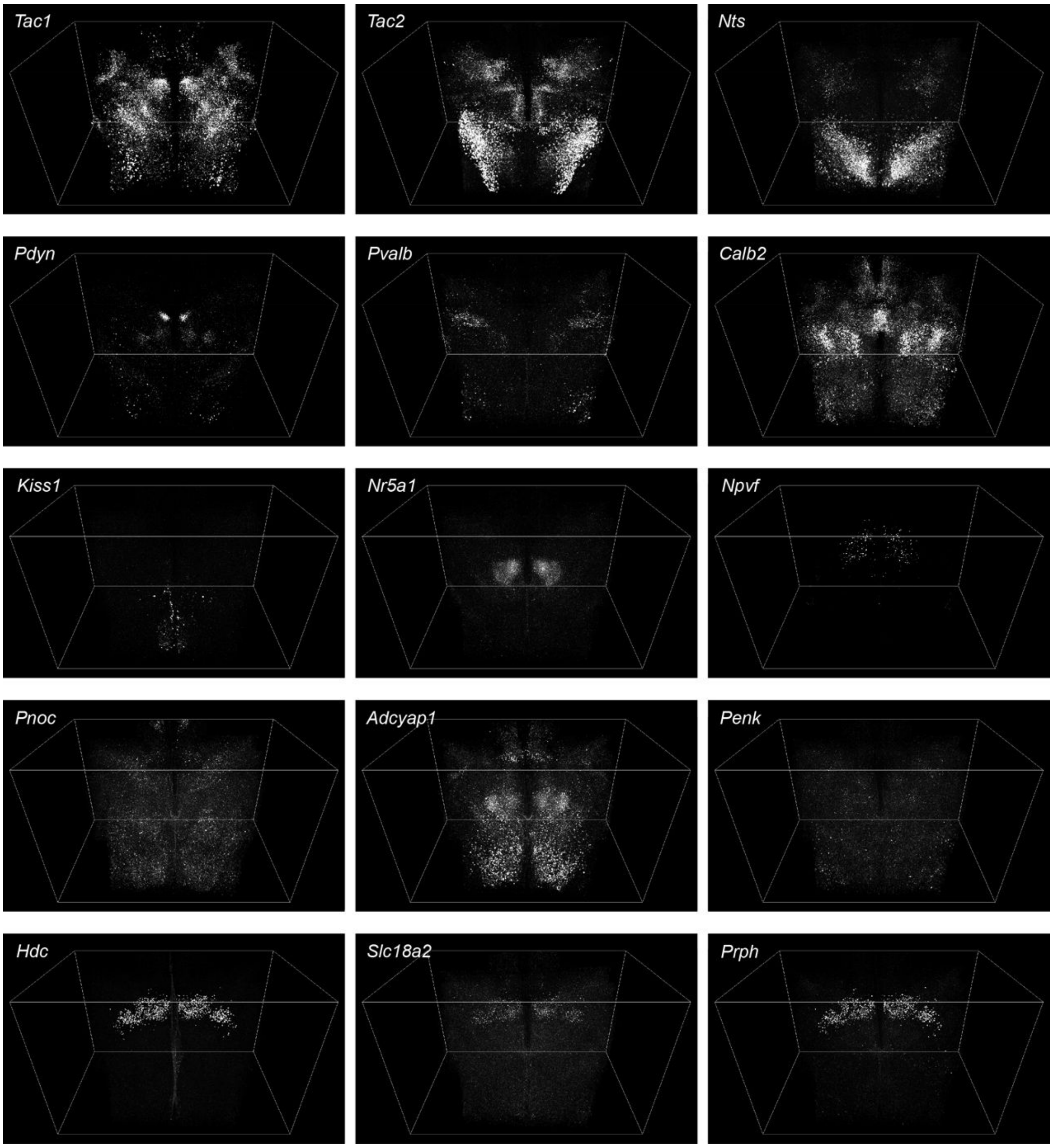


Tac1
Tac2
Nts
Pdyn
Pvalb
Calb2
Kiss1
Nr5a1
Npvf
Pnoc
Adcyap1
Penk
Hdc
Slc18a2
Prph

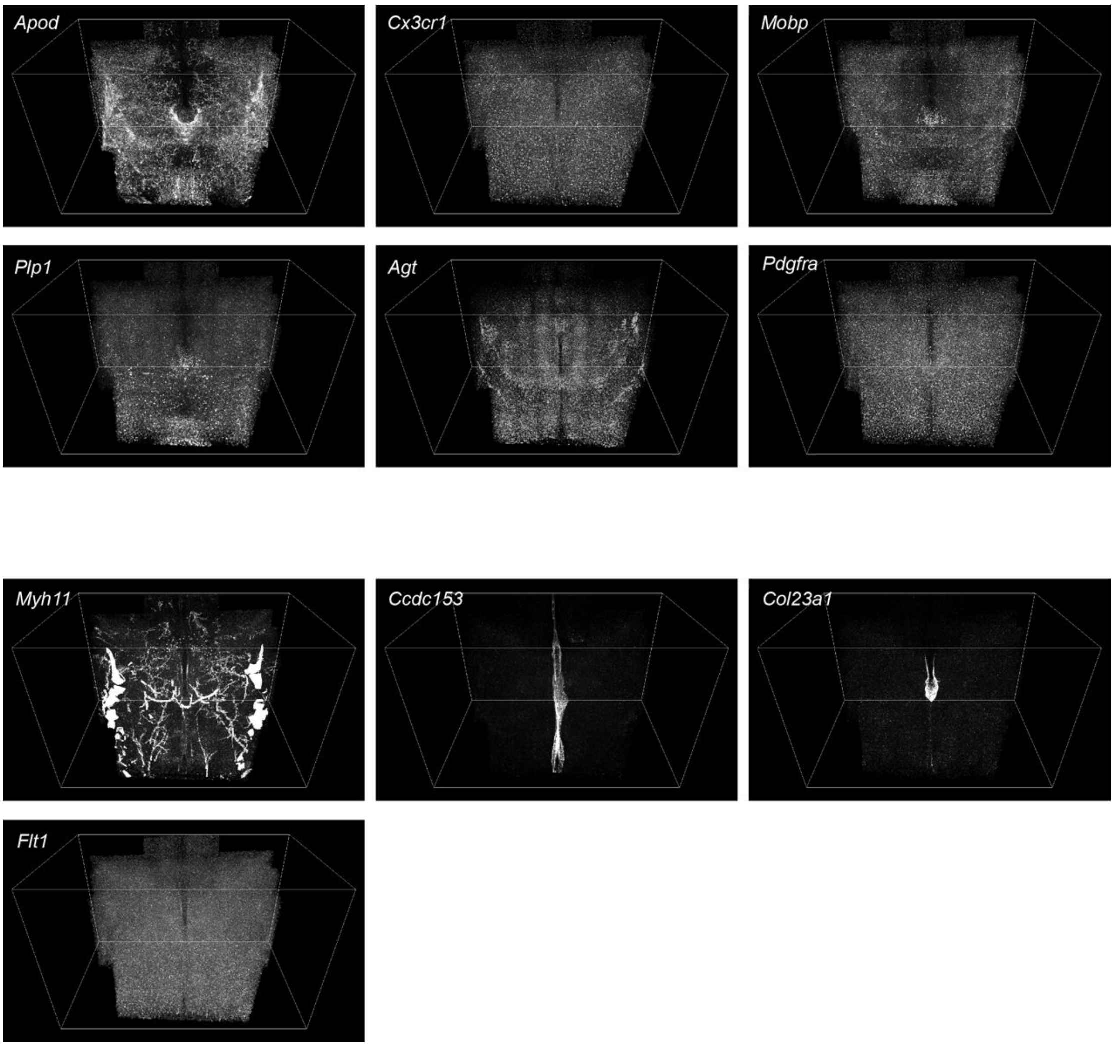


**Figure S23. Spatial transcript distributions of representative marker genes in the reconstructed hypothalamus.** Three-dimensional maps show the spatial transcript distributions of representative neuropeptide, neuronal, glial, and stromal marker genes across the reconstructed hypothalamus. Display dynamic ranges were adjusted for each gene to visualize its spatial expression pattern across varying abundance levels. Scale bar, 1 mm.

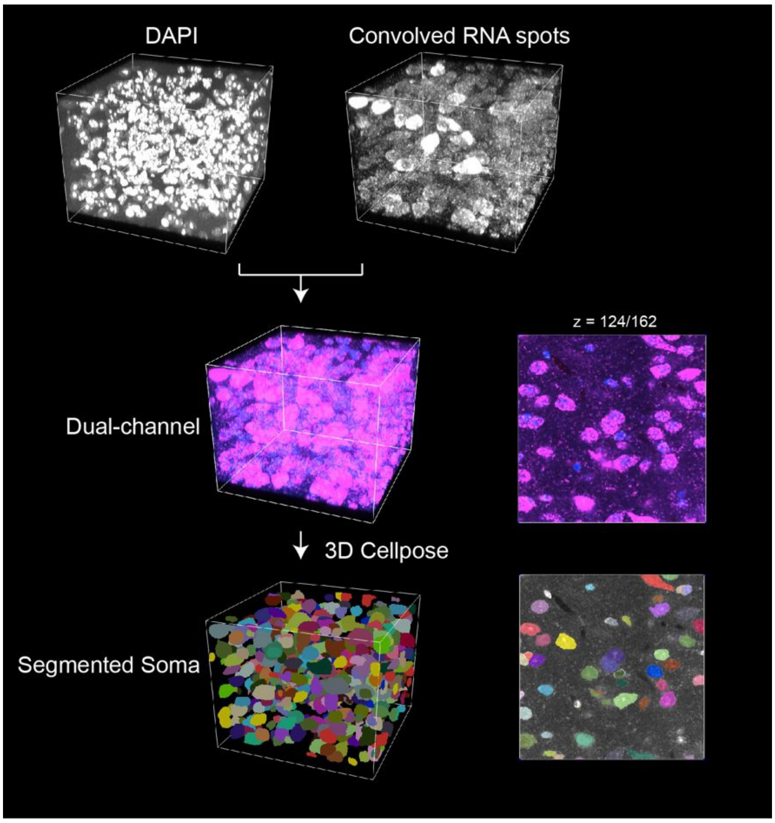


**Figure S24. Three-dimensional soma segmentation.** DAPI images and convolved RNA spot images provide the two input channels for 3D Cellpose. Volume renderings and a representative optical plane show the combined signals and the resulting soma masks, with individual somata distinguished by color.

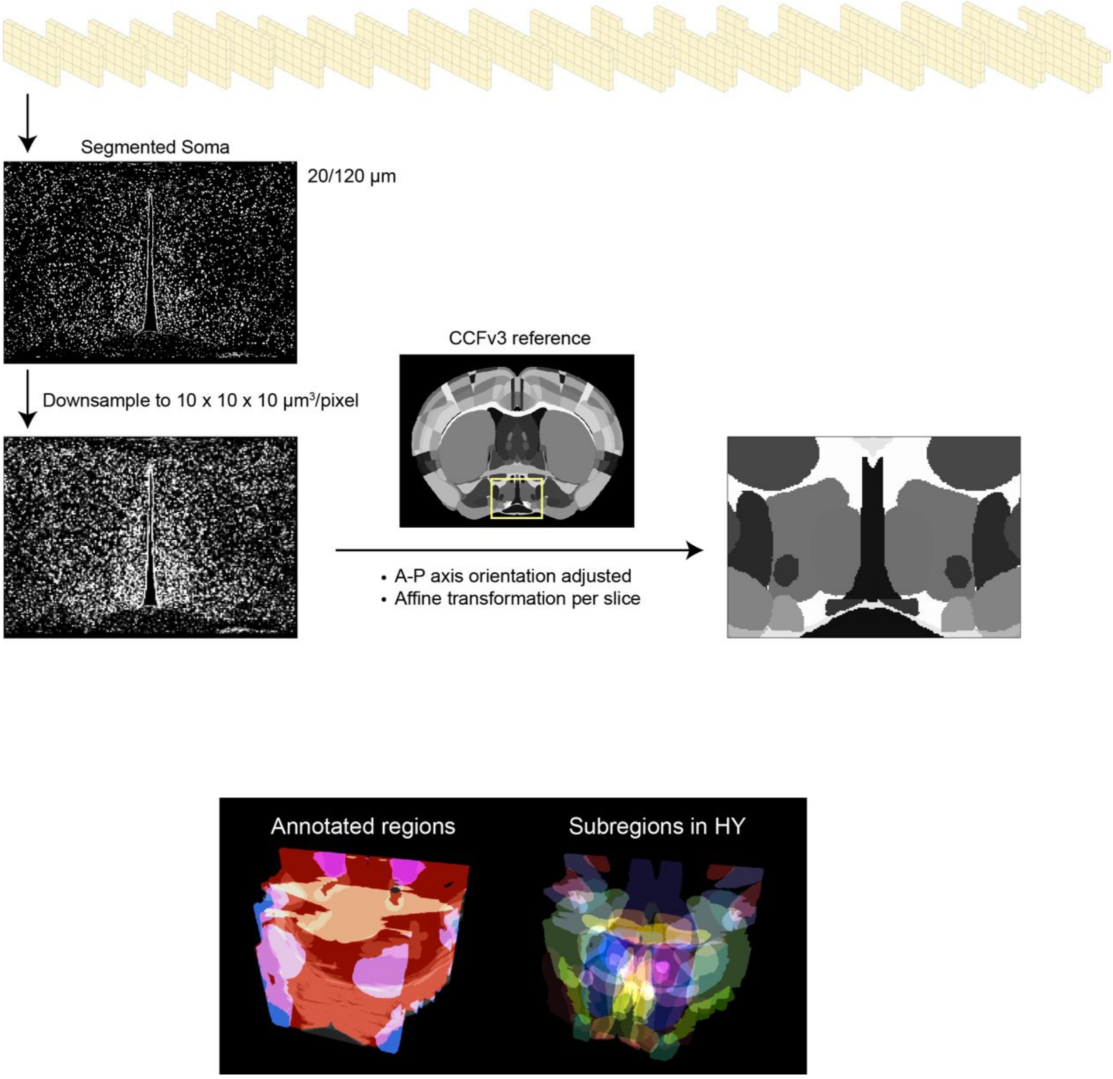



**Figure S25. Anatomical annotation of the reconstructed hypothalamus.** The segmented soma volume is downsampled to 10-µm isotropic voxels and aligned with the Allen Mouse Brain CCFv3 reference by adjusting the anterior–posterior orientation and applying an affine transformation to each slice. Volume renderings show the annotated regions and hypothalamic subregions.

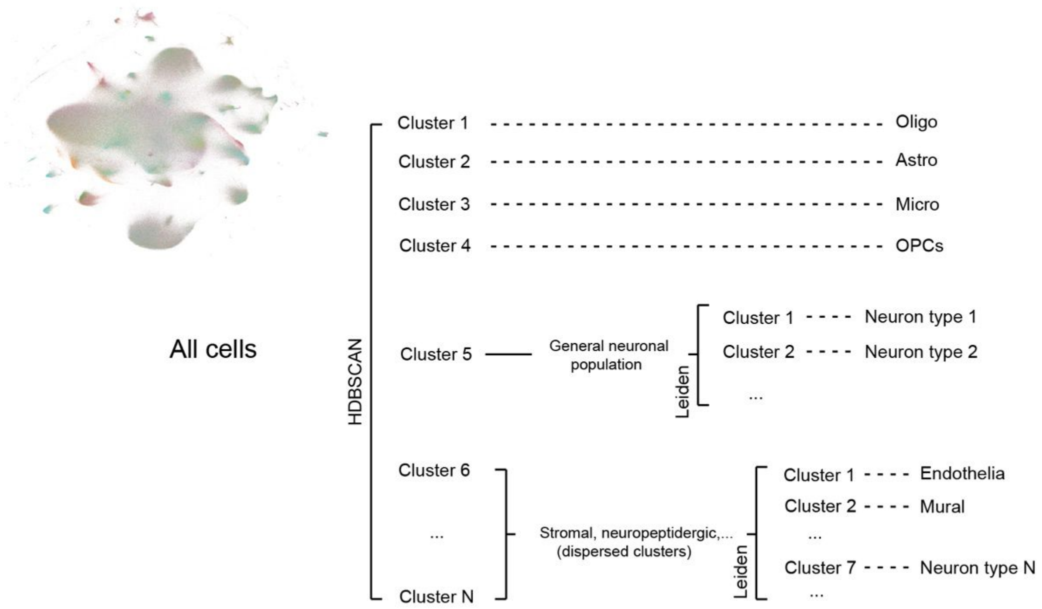


**Figure S26. Cell clustering and annotation in the 3D hypothalamus.** HDBSCAN separates major glial populations and broad neuronal and dispersed cell groups. Subsequent Leiden clustering resolves neuronal types and the remaining stromal and neuropeptidergic populations. Clusters are annotated by marker expression.

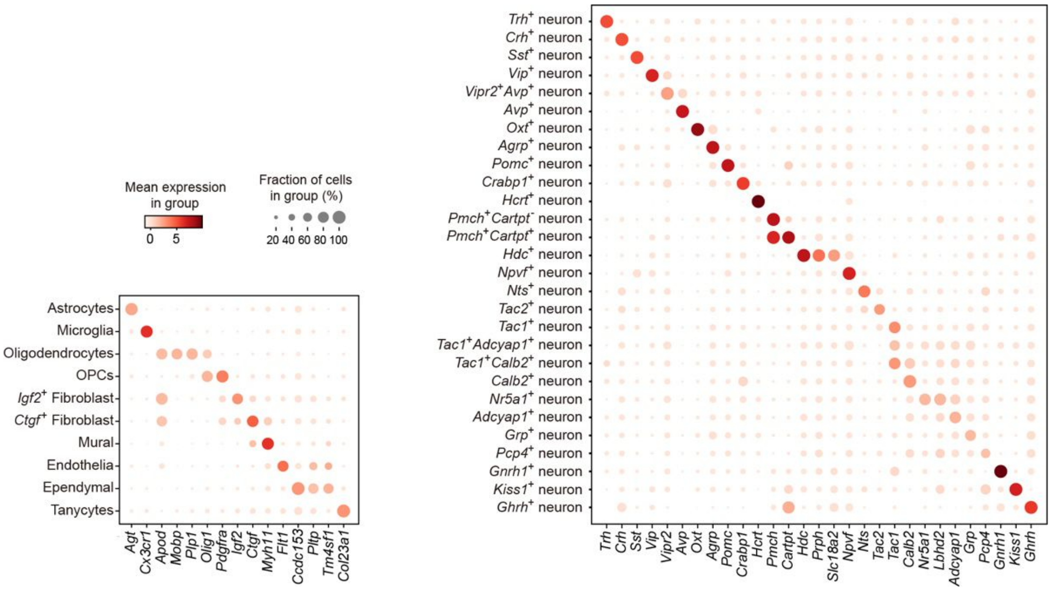


**Figure S27. Marker gene expression in annotated hypothalamic cell types.** Dot plots show marker expression across glial, stromal and neuronal types. Dot size indicates the percentage of cells expressing each gene, and color indicates mean expression within the cell type.

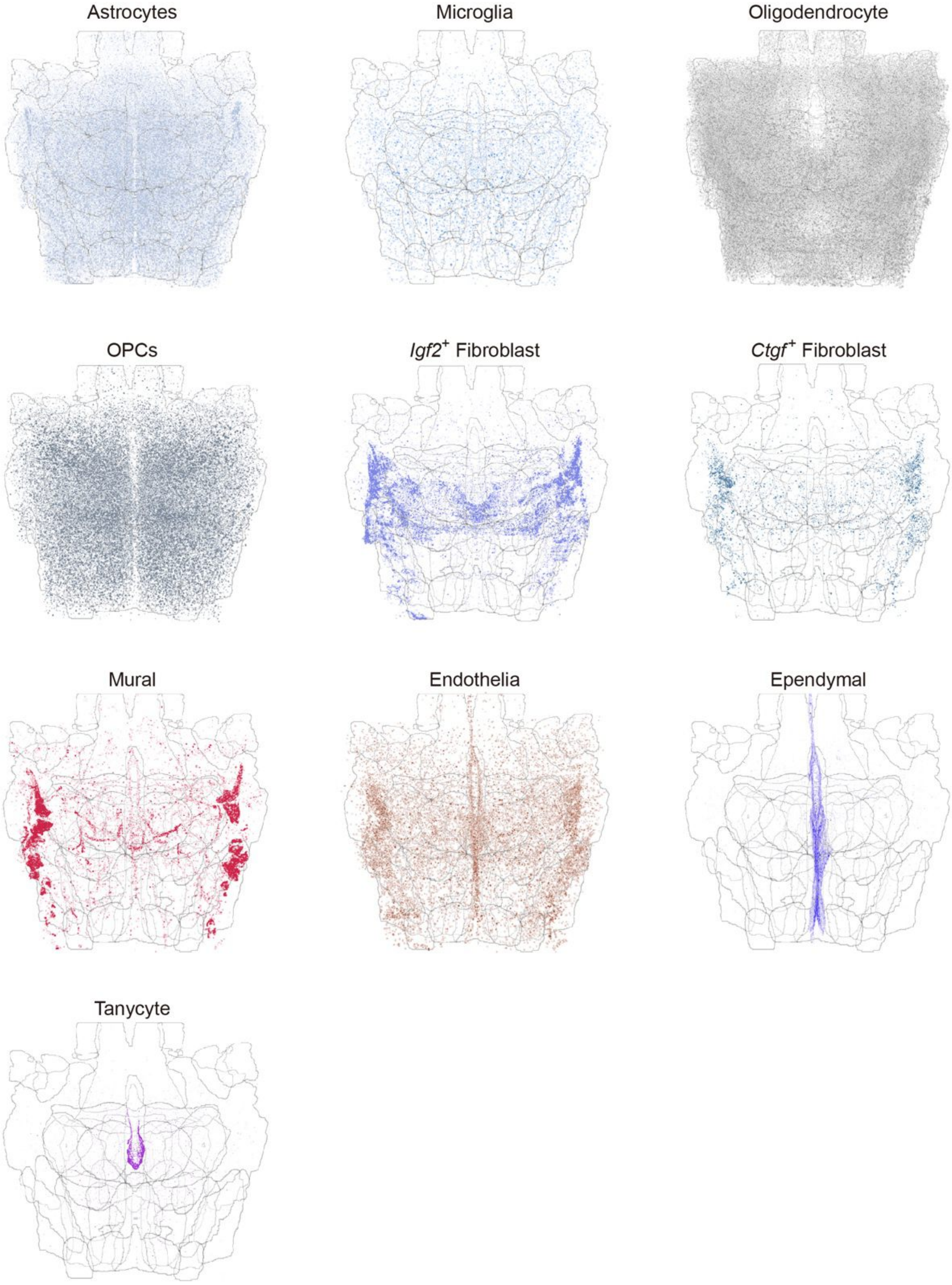

Astrocytes
Microglia
Oligodendrocyte
OPCs
*Igf2*$^+$ Fibroblast
*Ctgf*$^+$ Fibroblast
Mural
Endothelia
Ependymal
Tanycyte

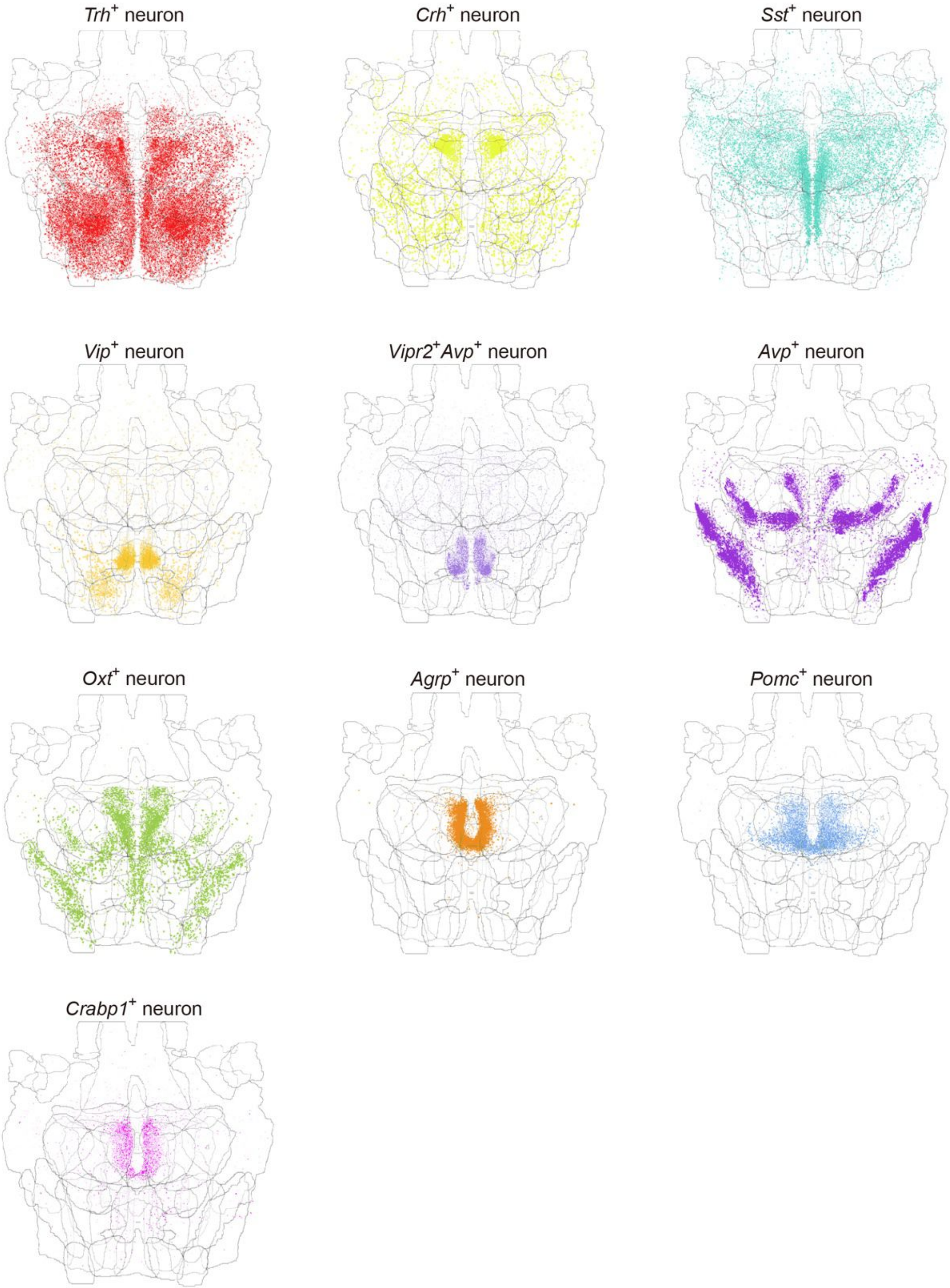

$Trh^+$ neuron
$Crh^+$ neuron
$Sst^+$ neuron
$Vip^+$ neuron
$Vipr2^+Avp^+$ neuron
$Avp^+$ neuron
$Oxt^+$ neuron
$Agrp^+$ neuron
$Pomc^+$ neuron
$Crabp1^+$ neuron

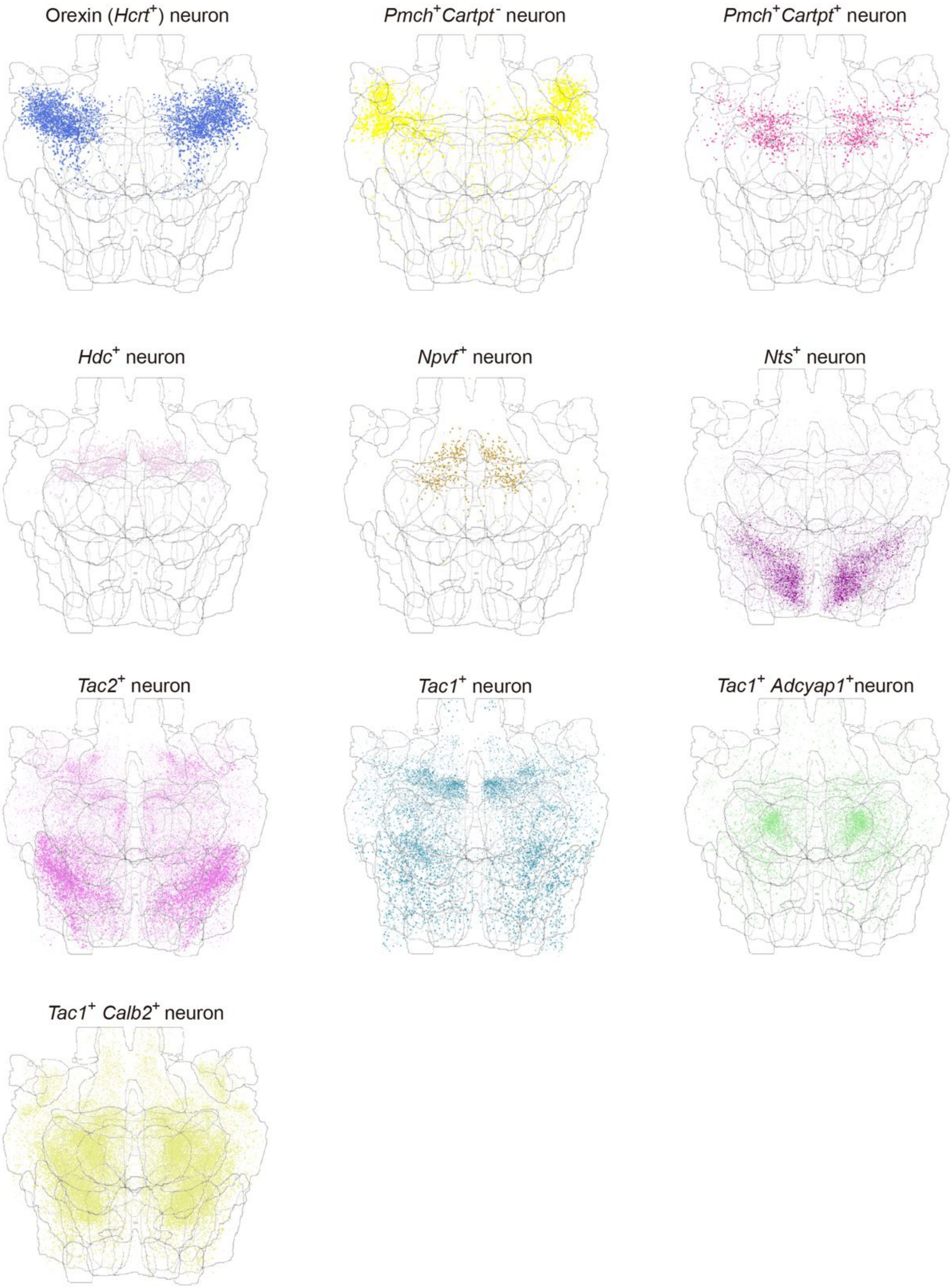

Orexin (*Hcrt*$^+$) neuron
*Pmch*$^+$*Cartpt*$^-$ neuron
*Pmch*$^+$*Cartpt*$^+$ neuron
*Hdc*$^+$ neuron
*Npvf*$^+$ neuron
*Nts*$^+$ neuron
*Tac2*$^+$ neuron
*Tac1*$^+$ neuron
*Tac1*$^+$ *Adcyap1*$^+$neuron
*Tac1*$^+$ *Calb2*$^+$ neuron

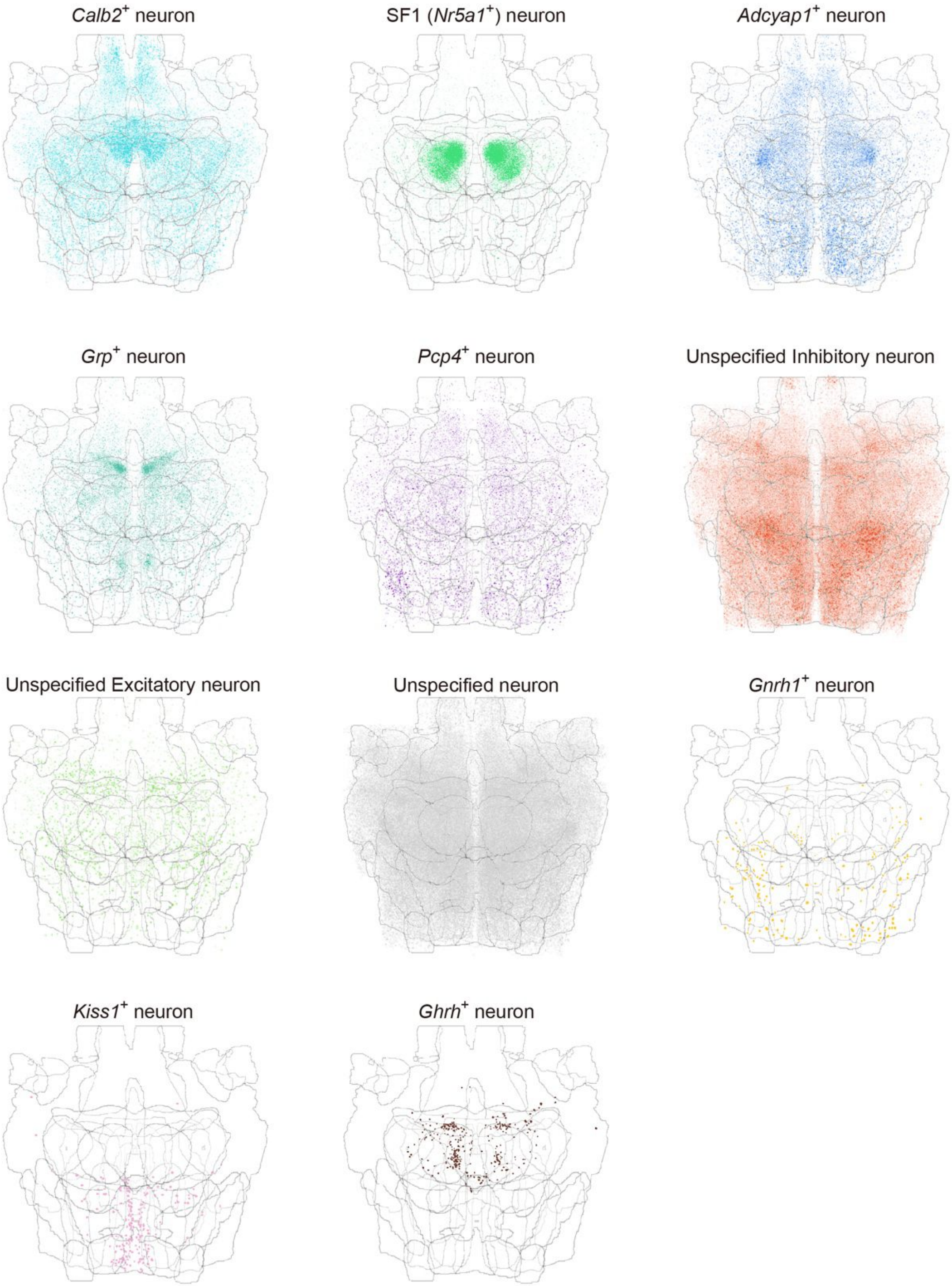


**Figure S28. Annotated cell distributions in the hypothalamus.** Three-dimensional maps show annotated glial cells, stromal cells and neurons. Gray anatomical outlines mark the hypothalamic subregions.

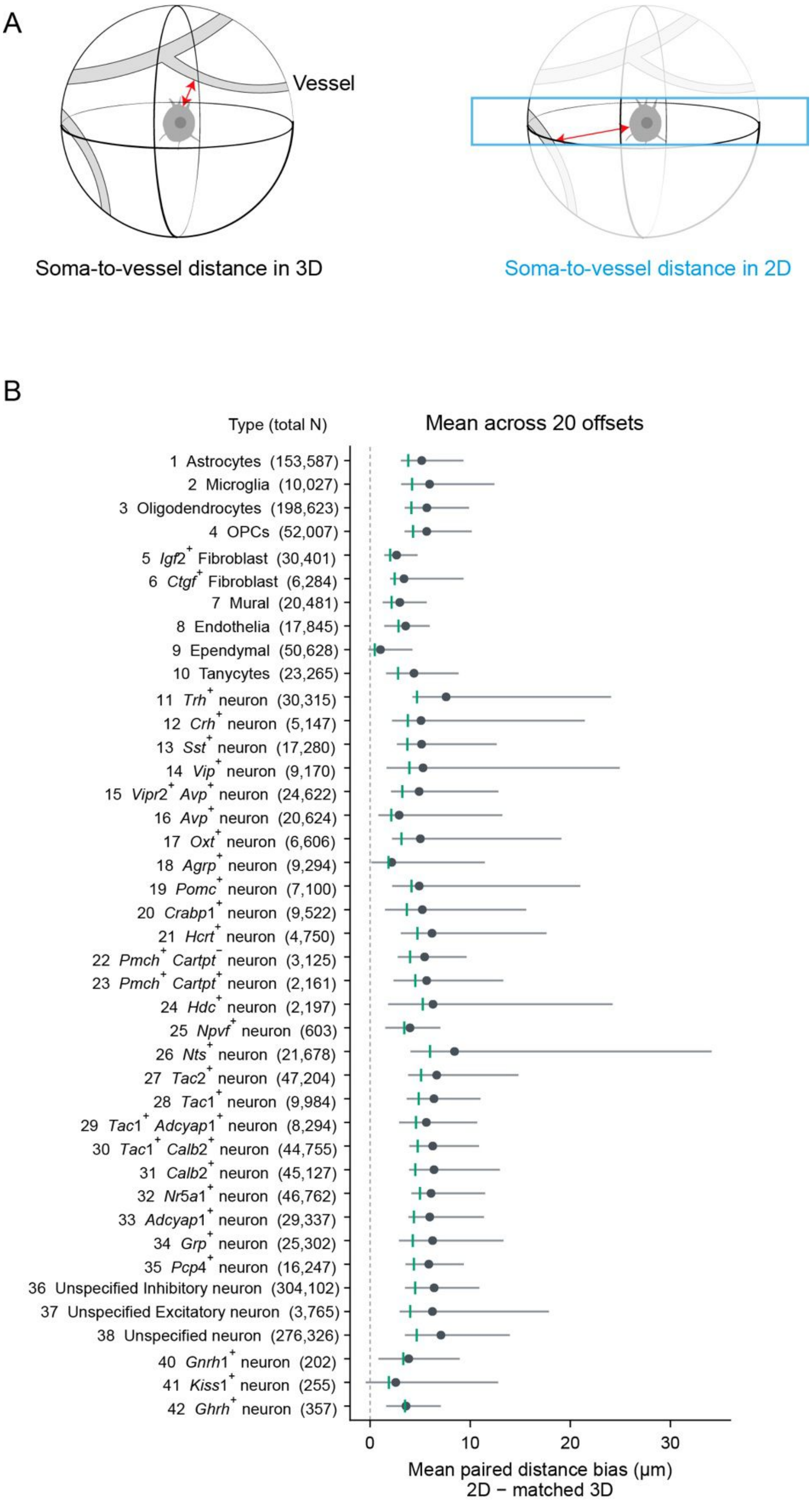


**Figure S29. Systematic bias in soma-to-vessel distance measurements in simulated 2D sections. (A)** Schematic showing how a nearby vessel visible in 3D (left) can fall outside the sampled 2D section (right), leading to overestimation of soma-to-vessel distance. **(B)** Paired distance bias across all 41 annotated cell types. Virtual 10-µm sections were sampled every 100 µm at 20 starting offsets spaced 5 µm apart. At each offset, the difference between the 2D and 3D distances was calculated for each sampled cell (projected section minus matched 3D slab) and averaged within each cell type. Dots show the arithmetic mean of these 20 offset-specific means, and horizontal bars span their minimum and maximum. Green ticks show the corresponding means after restricting the analysis to cells whose distance from the soma centroid to the nearest 3D vessel skeleton node did not exceed its distance to the nearest axial face of the slab. The dashed vertical line marks zero bias. Numbers in parentheses give the total number of cells of each type in the atlas.

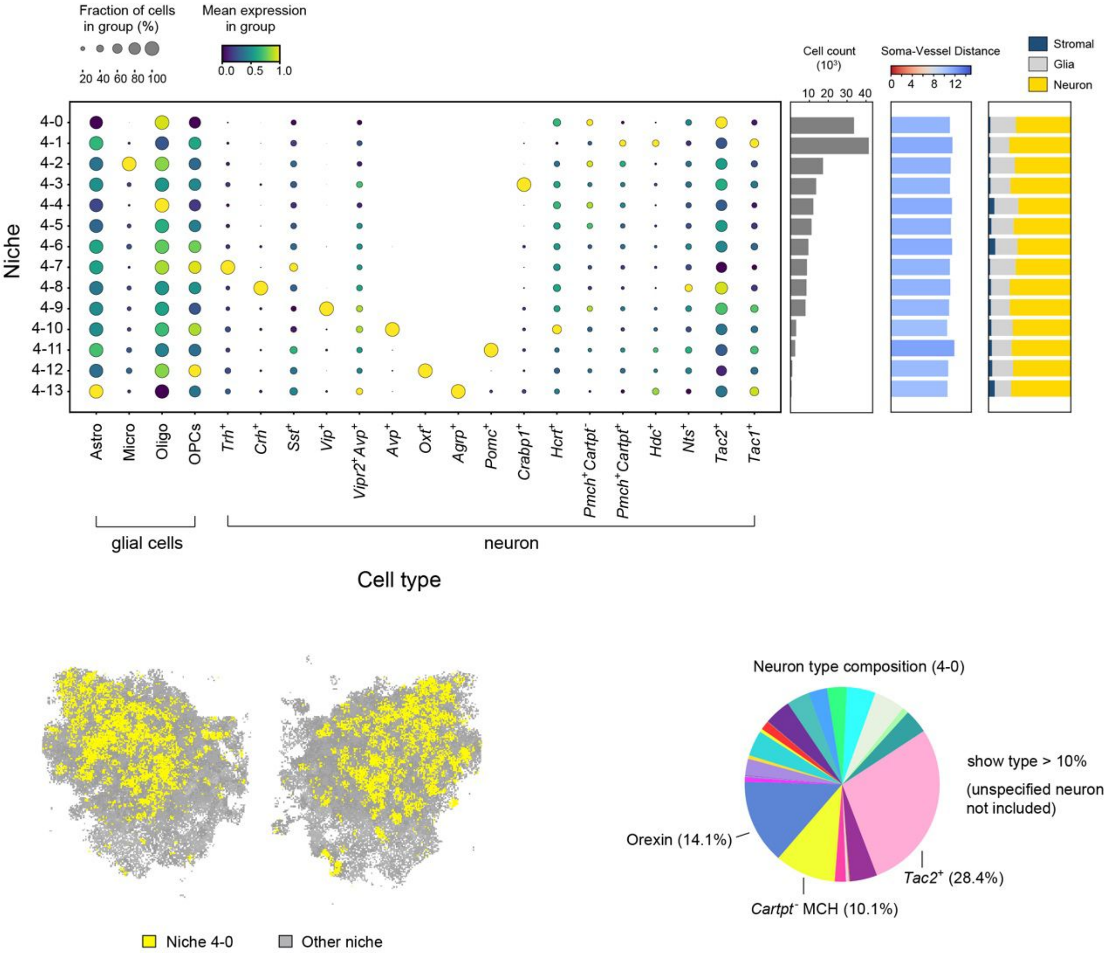



**Figure S30. Cellular niches in the pan-LHA module.** The dot plot compares neighbor-cell composition across niches 4-0 to 4-13 in Module 4. Side bars show cell counts, median soma–vessel distances and the proportions of stromal cells, glia and neurons. The spatial map locates niche 4-0, and the pie chart shows its neuronal composition after excluding unspecified neurons.

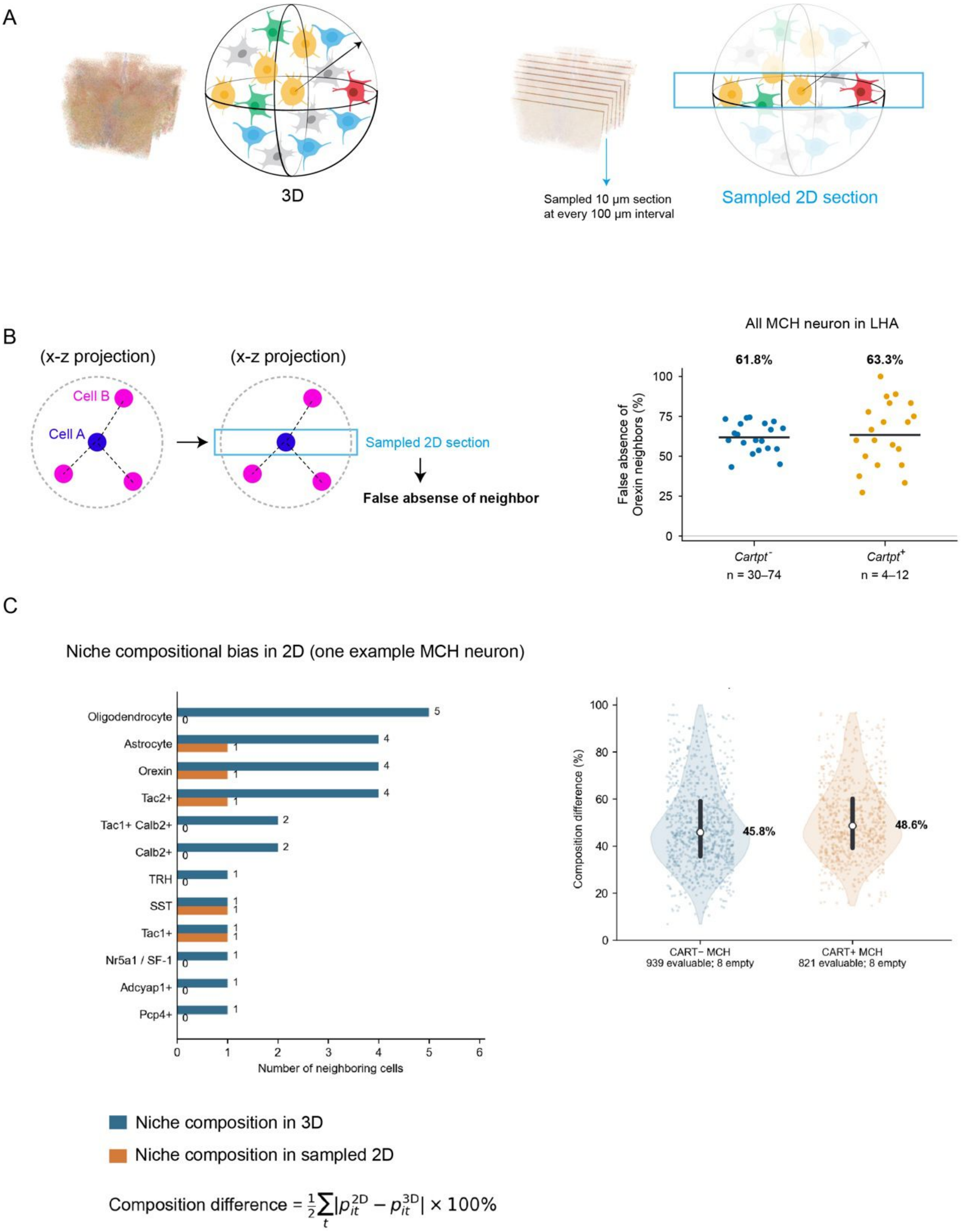



**Figure S31. False absence of neighbors and distortion of cellular niche composition in simulated 2D sections.** (A) Schematic comparing a 3D spherical cellular niche in the 3D volume (left) with simulated 2D sampling (10-μm sections sampled at 100-μm intervals; right), which misses out-of-plane neighbors. (B) Schematic (x–z projection) illustrating false absence of neighbors in a sampled 2D section (left), and proportions of $Cartpt^{-}$ and $Cartpt^{+}$ MCH neurons in the lateral hypothalamic area (LHA) showing false absence of Orexin neighbors across 20 simulated 2D sampling series shifted in 5-μm steps (right; each dot represents one sampling series; horizontal lines, 61.8% and 63.3%; n denotes evaluable cells per series). (C)

Neighboring cell-type counts in 3D versus sampled 2D for an example MCH neuron (left), and distributions of niche composition difference ($½\sum_t |p_{it}^{2D} - p_{it}^{3D}| \times 100\%$) across $Cartpt^{-}$ and $Cartpt^{+}$ MCH neurons. White dots mark the medians (45.8% and 48.6%, respectively), and black bars span the interquartile ranges.
